# Quantitative systems pharmacology modeling of stromal–immune interactions and immunotherapy response in pancreatic cancer

**DOI:** 10.64898/2026.12.28.777185

**Authors:** Joel Eliason, Chase Christenson, Samantha Downing, Eric S. Christenson, Elizabeth M. Jaffee, Atul Deshpande, Aleksander S. Popel

**Affiliations:** Department of Biomedical Engineering, Johns Hopkins University, Baltimore, Maryland, USA; Department of Oncology, Sidney Kimmel Comprehensive Cancer Center, The Johns Hopkins University School of Medicine, Baltimore, Maryland, USA; Convergence Institute, Johns Hopkins University, Baltimore, Maryland, USA; Bloomberg-Kimmel Institute for Cancer Immunotherapy, Johns Hopkins University School of Medicine, Baltimore, Maryland, USA; Department of Electrical and Computer Engineering, Johns Hopkins University, Baltimore, Maryland, USA; Data Science and AI Institute, Johns Hopkins University, Baltimore, Maryland, USA

## Abstract

Pancreatic ductal adenocarcinoma (PDAC) exhibits marked immune and stromal heterogeneity and limited immunotherapy response. We developed a quantitative systems pharmacology model and calibrated a virtual population using 93 clinical statistics. Mechanistic evidence informed parameter priors, while Bayesian population calibration retained uncertainty in patient variability and predictions. Following calibration, 90% posterior predictive intervals contained 84 of the 93 statistics used for fitting. Paired simulations compared early immune changes with later cancer control and tested whether stromal and myeloid interventions changed the benefit of adding GVAX to cyclophosphamide. Reducing collagen production increased the predicted vaccine benefit. An M1-directed macrophage shift reduced cancer burden while leaving the typical benefit of GVAX nearly unchanged. Independent assessment reproduced mean CD8 density but underestimated central CD8 and macrophage densities and missed their positive association. The model connects PDAC heterogeneity to predicted treatment interactions and identifies macrophage abundance, cross-cell relationships and measurement definitions as priorities for refinement.

## 1. Introduction

Pancreatic ductal adenocarcinoma (PDAC) is unusually resistant to immune intervention. Its tumor microenvironment combines a dense, mechanically active stroma with limited productive T-cell immunity, suppressive myeloid populations, and multiple local cytokine and checkpoint programs (Pan et al., 2025; Feig et al., 2013; Gu et al., 2021; Sharma et al., 2021). Consequently, immune-checkpoint blockade has not produced the broad benefit in PDAC observed in several other solid tumors. This resistance is not adequately described by labeling PDAC as uniformly “cold.” Resected tumors differ in their immune-cell composition, antigen-presenting-cell abundance, stromal architecture, and degree of T-cell dysfunction, creating biologically distinct contexts in which the same intervention may act differently. The therapeutic challenge is to recruit and sustain antitumor T cells despite persistent local suppression.

The stromal and immune systems that shape this variation are themselves heterogeneous. Pancreatic tumors contain inflammatory, myofibroblastic, and antigen-presenting cancer-associated fibroblast (CAF) states whose phenotypes and functions depend on competing cytokine signals (Öhlund et al., 2017; Elyada et al., 2019; Biffi et al., 2019). Fibroblast-derived chemokine programs can restrict immune access (Feig et al., 2013), while fibroblast-derived collagen regulates immune-cell migration through its density and organization (Wolf et al., 2013) and can impair T-cell function (Kuczek et al., 2019). Conventional dendritic-cell abundance and state provide another potential bottleneck between tumor antigen release and effective T-cell priming (Wculek et al., 2020; Plesca et al., 2022). Within the CD8 compartment, functional, progenitor-exhausted, and terminally exhausted states have distinct capacities for tumor control and response to checkpoint blockade (Miller et al., 2019; Jansen et al., 2019; Siddiqui et al., 2019). Together, these interacting axes shape treatment response.

Neoadjuvant vaccination provides a clinically accessible perturbation of this system. GVAX, a granulocyte-macrophage colony-stimulating factor-secreting whole-cell vaccine, can induce tumor-antigen cross-priming and convert some PDAC tumors into immunogenic foci, while also exposing regulatory mechanisms that may constrain the resulting response (Thomas et al., 2004; Lutz et al., 2014). More recent studies have evaluated GVAX with low-dose cyclophosphamide (Cy) and the addition of PD-1 blockade in resectable PDAC. Multi-omic analysis and an associated platform trial showed measurable remodeling of the tumor immune microenvironment, but also substantial variation across patients and treatment arms (Li et al., 2022; Heumann et al., 2023). These data create an opportunity to study treatment-induced immune changes in paired mechanistic simulations, while their small cohorts and endpoint-specific assays make direct empirical stratification difficult.

Quantitative systems pharmacology (QSP) connects drug action to interacting biological mechanisms. A virtual patient is one model parameterization, and a virtual population represents variation across patients. Established approaches generate biologically plausible patients and select or weight them to reproduce clinical population measurements (Allen et al., 2016; Cheng et al., 2022). For PDAC, this representation can connect stromal, myeloid, dendritic-cell, and T-cell measurements that are rarely available together. Paired simulations can also test whether changing a stromal or immune mechanism changes the size of a treatment effect. For example, we can measure how much adding GVAX to Cy reduces cancer cells, then ask whether reducing collagen makes that reduction larger or smaller. This is a treatment interaction: the mechanism change modifies the effect of vaccination. An intervention could instead reduce cancer burden under both regimens while leaving the added effect of GVAX unchanged. Because stromal and immune processes can reinforce or offset treatment actions, tracking these interactions is a central use of mechanistic models.

QSP workflows distinguish data used to construct and calibrate a model from data used to test its predictions (Gadkar et al., 2016). We first asked whether the model reproduced immune-cell measurements from patients with PDAC. We checked fit to the data used for calibration and separately compared simulated measurements with an independent cohort that was not used for fitting. We then used paired simulations to investigate how stromal and immune mechanisms changed cancer control and the effect of vaccination.

The present model builds on a cumulative QSP lineage. The systemic model of Wang et al. (2022) linked tumor growth, antigen presentation, T-cell dynamics, macrophage polarization, checkpoint binding, and antibody pharmacokinetics in triple-negative breast cancer. The spatial hepatocellular carcinoma (HCC) model of Zhang et al. (2024) connected nivolumab/cabozantinib simulations with clinical spatial multi-omics measurements. The subsequent work of Zhang et al. (2026) added fibroblast and extracellular matrix mechanisms and spatial calibration to investigate stromal regulation of immunotherapy response. These studies provide the mechanistic foundation for integrating PDAC-specific stromal states, dendritic-cell specialization, local exhaustion niches, and the neoadjuvant GVAX protocol in a single framework.

Here, we use a fitted PDAC population model to investigate how stromal and immune mechanisms affect cancer control and treatment interactions. We extended the inherited framework to represent PDAC-specific stromal, immune, and vaccine mechanisms and assembled a source-backed dataset spanning untreated disease, progression, and neoadjuvant GVAX with low-dose cyclophosphamide, with or without nivolumab. Because sparse cohort summaries cannot identify all parameters or their relationships, mechanistic evidence must constrain plausible variation and predictions must retain population uncertainty. Targeted mechanistic experiments informed parameter distributions before the clinical data calibrated population characteristics. We calibrated the population using Bayes-VPop, described in the companion methods study (Eliason and Popel, 2026a). We evaluated fit to the retained measurements and parameter learning. We then used paired simulations to examine early immune remodeling, later cancer control, and how stromal and macrophage interventions changed the benefit of adding GVAX to cyclophosphamide. We also assessed transfer of predicted immune-cell distributions and associations to an independent cohort.

## 2. Results

### 2.1 A mechanistic PDAC model connects tumor, stroma, and immunity across treatment scenarios

The model represents untreated PDAC and the immune perturbations produced by neoadjuvant GVAX and nivolumab (Figure 1A). It contains 143 dynamic species and 267 reactions distributed across 11 physiological and mechanistic compartments. The inherited systemic framework links tumor growth and antigen release to lymph-node priming, immune-cell trafficking, tumor-cell killing, checkpoint binding, and antibody pharmacokinetics. The PDAC extension retains this whole-body structure while resolving processes that are especially prominent in the pancreatic tumor microenvironment.

**Figure 1.**
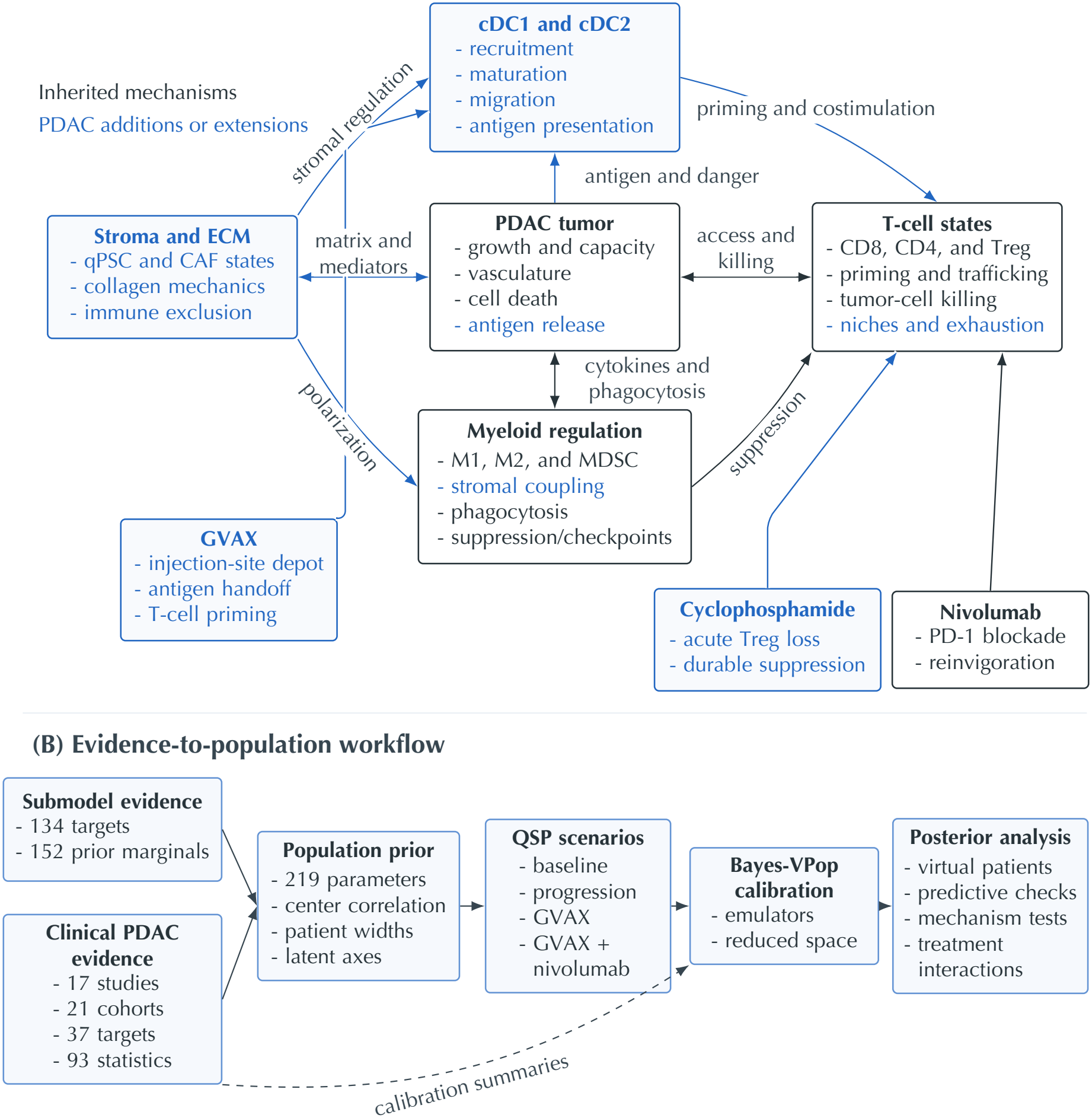
PDAC model and evidence-to-population workflow. (A) The cumulative QSP model couples PDAC tumor dynamics to stromal and ECM remodeling, subtype-resolved dendritic cells, adaptive immunity and exhaustion, and myeloid and soluble-mediator regulation. Treatment modules enter through the GVAX injection site, cyclophosphamide-dependent Treg perturbation, and nivolumab checkpoint blockade. Dark charcoal denotes inherited mechanisms. Blue highlights modules added or extended for this PDAC application. The complete interaction map is provided in Supplementary Figure S1. (B) Source-backed submodel evidence defines parameter priors, while clinical PDAC cohorts define whole-model observables. These inputs are combined in a correlated 219-parameter population prior, evaluated under 4 scenarios, and calibrated with Bayes-VPop. Posterior virtual patients are then used for predictive checks, mechanism tests, and paired comparisons of treatments and biological interventions.

The new stromal layer distinguishes quiescent pancreatic stellate cells from iCAF, myCAF, and apCAF states and links these phenotypes to soluble cytokine mediators (such as IL-6 and CXCL12), collagen accumulation, tissue mechanics, immune exclusion, and local tumor-carrying capacity. Collagen represents the extracellular matrix in the model. The previous aggregate antigen-presenting-cell module is expanded into conventional dendritic cell (cDC) lineages cDC1 and cDC2 with distinct recruitment, maturation, migration, and antigen-presentation routes. T-cell dynamics distinguish functional, progenitor-exhausted, and terminally exhausted CD8 states and include local cytokine niches, stromal entry barriers, regulatory T-cell homeostasis, and myeloid suppression. These modules create reciprocal coupling: tumor and stromal states shape immune access and function, while dendritic-cell priming, T-cell killing, and macrophage phagocytosis alter tumor burden and antigen availability. The compartment-resolved interaction map shows these couplings and treatment routes (Supplementary Figure S1).

Four scenarios were simulated. Baseline represents diagnosed PDAC, and clinical progression follows untreated tumor growth. Both neoadjuvant arms include low-dose cyclophosphamide on day 6 and GVAX on day 7. The combination arm adds nivolumab on day 6. Tumor immune composition is evaluated at surgical resection on day 21 (Table 1). The untreated progression scenario was followed through day 90 to characterize tumor growth. Its day-21 state also served as the untreated comparator for the treatment arms, which were evaluated at resection on day 21. Cyclophosphamide is represented by acute Treg depletion and delayed suppression of Treg renewal (Methods, Eq. (6)).

**Table 1.** Simulation scenarios and calibration evidence. Evidence counts summarize the calibration dataset. Doses and schedules follow the treatment definitions used for simulation. Evidence is reported as targets / statistics / cohorts. Cy, cyclophosphamide; nivo, nivolumab.

| Scenario | Intervention and schedule | Evaluation cohort | Evidence |
|---|---|---|---|
| Baseline | No treatment | Diagnosis state (day 0); 18 cohorts, *n* = 8–368 each | 23 / 52 / 18 |
| Progression | No treatment | Pre-day-90 diameter-growth interval; 1 cohort, *n* = 100 | 1 / 2 / 1 |
| GVAX + Cy | Cyclophosphamide 380 mg (day 6); GVAX 5 × 10<sup>8</sup> cells (day 7) | Resection (day 21); 1 cohort, *n* = 9 | 6 / 18 / 1 |
| GVAX + Cy + nivo | Cyclophosphamide 380 mg (day 6); Nivolumab 3.0 mg/kg (day 6); GVAX 5 × 10<sup>8</sup> cells (day 7) | Resection (day 21); 1 cohort, *n* = 10 | 7 / 21 / 1 |

A virtual patient’s biological parameter vector is held fixed across scenarios. Consequently, the scenarios yield paired counterfactual treatment contrasts within the same virtual patient.

### 2.2 A source-backed evidence dataset defines the calibratable population

The whole-model dataset contains 37 targets contributing 93 statistics from 21 cohorts in 17 source studies (Supplementary Figure S7). Supplementary Table S2 lists the contributing cohort and source for each statistic. Evidence was most extensive for the untreated tumor microenvironment. 23 baseline targets contributed 52 statistics from 18 cohorts. Untreated clinical progression added 2 tumor-growth statistics. The neoadjuvant evidence comprised 18 statistics from the GVAX arm and 21 from the GVAX plus nivolumab arm of the same randomized platform study. Baseline calibration therefore draws on multiple studies, whereas treatment calibration is concentrated in one small trial. The dataset spans immune and stromal composition, collagen, soluble mediators, circulating CD8 abundance, and tumor growth. Fractions were the most common target type (22 of 37).

Published evidence also differed in how population variation was reported. Of the 93 reported statistics used for calibration, 71 were quantiles. The remainder comprised means, standard errors, standard deviations, and interquartile ranges. For each reported summary, we calculated the same statistic in the virtual cohort using the study’s units, denominator, treatment, and sampling time. For example, a reported median was compared with a simulated median. When several summaries came from one cohort, each resampling step selected one shared sample of virtual patients and recalculated all summaries from that sample. This preserved the relationships among measurements from the same patients. Because the dataset is sparse relative to the 219 varied parameters and uneven across scenarios and processes, source-backed parameter and population priors are integral to the analysis.

Supplementary Table S2 lists each reported statistic and its source cohort. The complete source-annotated published-evidence dataset underlying these summaries can be viewed in the pdac-paper GitHub repository.

### 2.3 Calibration fit and inferred biological heterogeneity

We assessed fit to the calibration data, examined how calibration updated population parameters, and characterized the resulting variation in baseline immune and stromal phenotypes.

#### Fit to calibration data

We initially evaluated the calibrated model against the same data used to fit it. We generated virtual cohorts matching each study’s sample size and calculated the same reported summary statistics. Across 100 posterior draws sampled evenly from the 4 independent runs of the Bayesian fitting procedure, 84 of 93 statistics used for calibration (90%) fell within their 90% posterior predictive intervals (Figure 2). Coverage was 43 of 52 diagnosis-time statistics, both untreated-progression statistics, all 18 GVAX statistics, and 21 of 21 GVAX plus nivolumab statistics. All 9 misses were in the heterogeneous multi-study baseline dataset.

**Figure 2.**
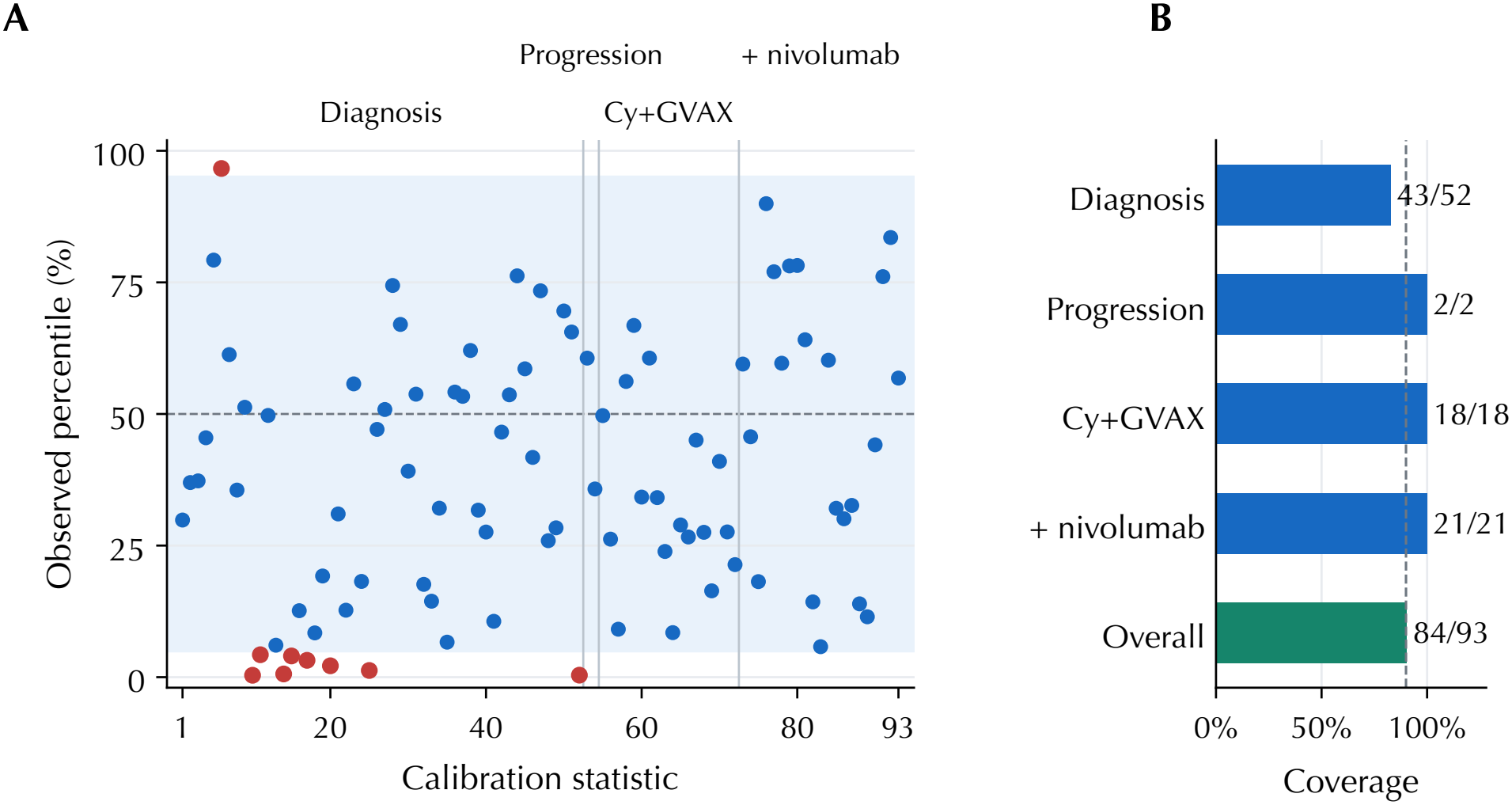
Posterior predictive checks of fit to the whole-model calibration dataset. (A) Each point represents one reported statistic, indexed and ordered by scenario. Its vertical coordinate is the percentile of the observed value in its posterior predictive distribution. The shaded region denotes the central 90% interval. Red points fall outside that interval and are identified in Supplementary Table S1. (B) Coverage by scenario and overall. The dashed line marks the nominal 90% level. Cy, cyclophosphamide.

#### Changes in population parameters

Calibration was joint rather than module-by-module, meaning that all 93 clinical statistics entered one likelihood. We simulated each virtual patient using all 219 varying parameters together, then calculated cohort summary statistics for comparison with the clinical data. Calibration estimated typical parameter values and how much they vary from patient to patient. Each posterior draw describes one plausible population. Patients differ within each population, and differences between populations show what remains uncertain after fitting the model.

The clinical calibration data did not move all parameters uniformly away from their literature-informed priors (Figure 3). Of the 218 estimated population centers (the typical parameter values across patients), 15 shifted by at least one marginal prior standard deviation, 30 shifted by 0.5–1 prior standard deviation, and 173 shifted by less than 0.5 prior standard deviation. The median variance contraction across center coordinates was only 0.082. Thus the whole-model PDAC dataset materially revised only a smaller set of mechanisms. Most population centers remained close to priors constructed from targeted experimental measurements.

**Figure 3.**
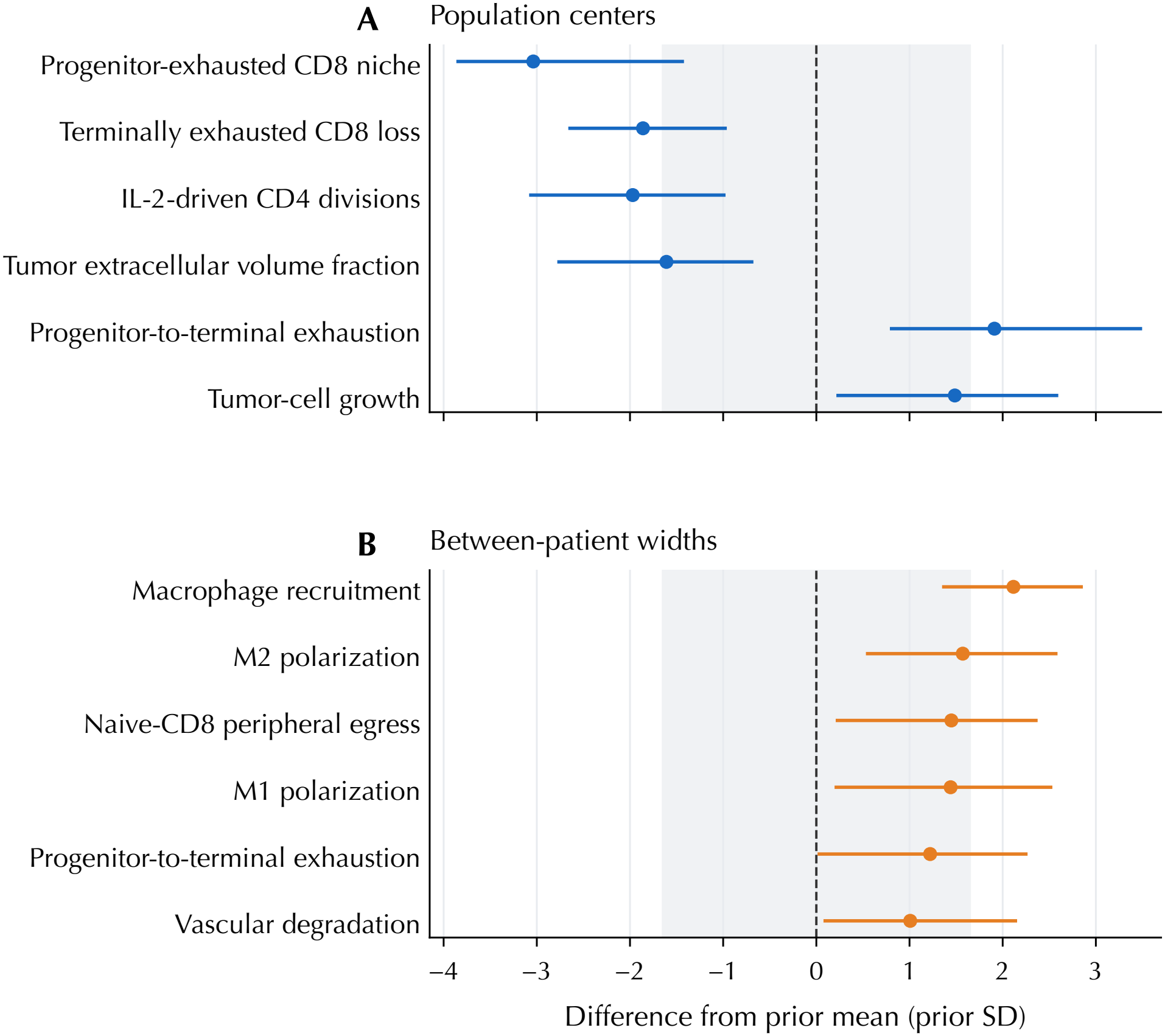
Prior-to-posterior learning in the calibrated population. The six most informative coordinates are shown separately for (A) population centers and (B) between-patient log widths, ranked within each panel by the absolute posterior mean shift plus nonnegative variance contraction. Coordinates are centered and scaled by their marginal prior standard deviations. Points and bars show posterior medians and 90% intervals. The gray band is the marginal prior 90% interval and the dashed vertical line is the prior mean. Supplementary Figure S5 shows ten coordinates per panel. All 218 estimated parameters are reported in Supplementary Table S4.

The largest changes in typical parameter values involved CD8 exhaustion. Progenitor-exhausted CD8 capacity decreased by 2.90 prior standard deviations, while the rate of progression to terminal exhaustion increased by 2.00. The terminally exhausted CD8 loss rate decreased by 1.87 prior standard deviations. Additional changes involved immune-cell recruitment and tumor growth (Figure 3, Supplementary Table S4).

Population centers describe typical parameter values, while between-patient widths describe how much those values vary among patients. Calibration generally increased these widths while leaving most centers close to their priors. For parameter *j*, the width *ω*_*j*_ describes the spread of patient values within one population, and *ω*_0*j*_ denotes its prior value. Across parameters, the median of the posterior-median ratios *ω*_*j*_*/ω*_0*j*_ was 1.38, and the central 90% of these parameter-specific ratios ranged from 1.26 to 1.50. Thus inferred within-population heterogeneity generally increased. Separately, the posterior variance of the fitted log-width coordinate across posterior draws contracted relative to its prior variance by a median of 0.446, or 44.6%. This variance measures uncertainty about the width, not the width itself: calibration inferred broader patient distributions while reducing uncertainty about how broad they were. The strongest specific width increase was macrophage recruitment, for which the posterior-median ratio *ω*_*j*_*/ω*_0*j*_ was 2.45. The corresponding ratios for naive-CD8 peripheral egress and M2 and M1 polarization were 1.85, 1.95, and 1.84, respectively. Progenitor-exhaustion differentiation, vascular degradation, basal CD8 exhaustion, and vaccine-dependent CD8 proliferation also showed prominent width increases. The aggregate result is that the clinical dataset primarily required broader coordinated patient heterogeneity while preserving many literature-supported population centers. A complete inventory is provided in Supplementary Table S4.

#### Baseline biological heterogeneity

We then examined how the calibrated parameter variation translated into differences in tumor immune and stromal composition at diagnosis (day 0). The calibrated population retained substantial immune, myeloid, and stromal heterogeneity (Figure 4). In a typical fitted population, the CD8/Treg ratio ranged from 0.055 to 38.5 across the middle 80% of patients.

**Figure 4.**
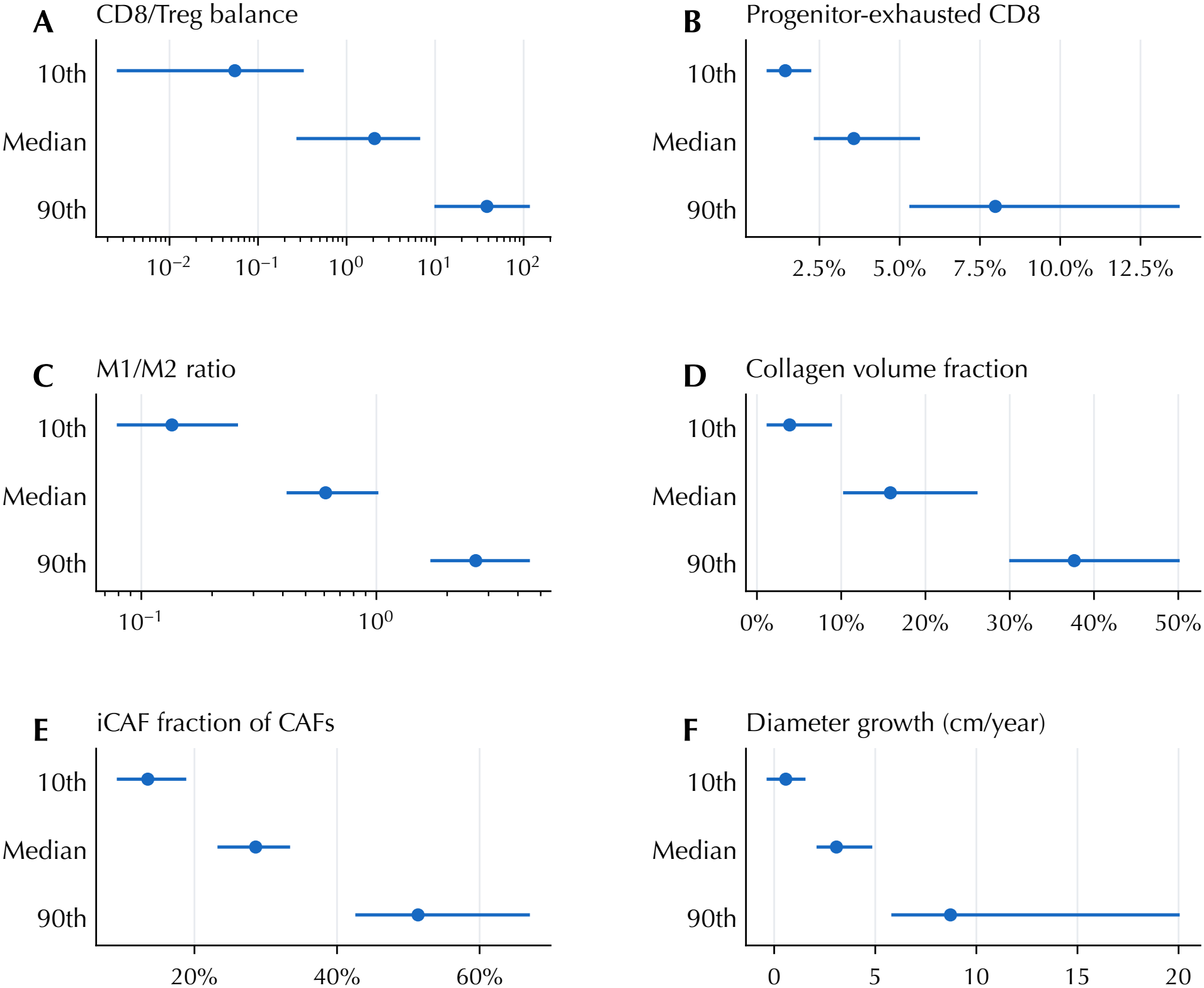
Biological heterogeneity in the diagnosed PDAC population. Immune, myeloid, and stromal features are evaluated at the untreated diagnosis baseline (day 0). Diameter growth is calculated over the subsequent untreated trajectory through day 90. Each row is a patient-level quantile within a posterior population. Points show the posterior median of that population quantile, and horizontal bars show its 90% posterior interval across posterior draws. Patients are summarized within each posterior population and are not pooled across populations. Supplementary Figure S6 also includes terminally exhausted CD8 and mature dendritic-cell fractions. CAF, cancer-associated fibroblast.

Virtual patients also differed in CD8 exhaustion, macrophage balance, and stromal composition (Figure 4; Supplementary Figure S6). The patient 10th–90th percentile range was 9.3–54.7% for the terminally exhausted fraction of CD8 cells, 0.135–2.65 for the M1/M2 ratio, and 3.9–37.7% for collagen volume fraction. These endpoints are posterior medians of the patient percentiles calculated within each population.

Subsequent untreated tumor growth also varied. We converted tumor volume to an equivalent spherical diameter and annualized its change through day 90. The posterior medians of the patient 10th and 90th percentiles were 0.57 and 8.72 cm/year, respectively.

Calibration therefore produced a population that reproduced most fitting statistics while retaining substantial differences in baseline immune composition, stroma, and untreated growth. We next used these virtual patients to examine how treatment changed their tumor immune environment.

### 2.4 Early immune remodeling precedes larger effects on cancer burden

We first asked whether treatment-induced immune remodeling at resection was accompanied by cancer-cell control. At day 21, GVAX plus low-dose cyclophosphamide increased the fraction of tumor-tissue cells that were CD8 T cells relative to untreated progression, while Treg and exhausted-CD8 fractions changed little. Adding nivolumab produced little further change in immune composition (Figure 5A). To separate vaccine effects from those of cyclophosphamide, we also compared Cy+GVAX with Cy alone. Adding GVAX to Cy produced a typical 0.38% reduction in live cancer cells. Adding nivolumab to Cy+GVAX produced a typical 0.46% reduction. At resection, the immune-composition changes were therefore accompanied by only small differences in live cancer burden.

**Figure 5.**
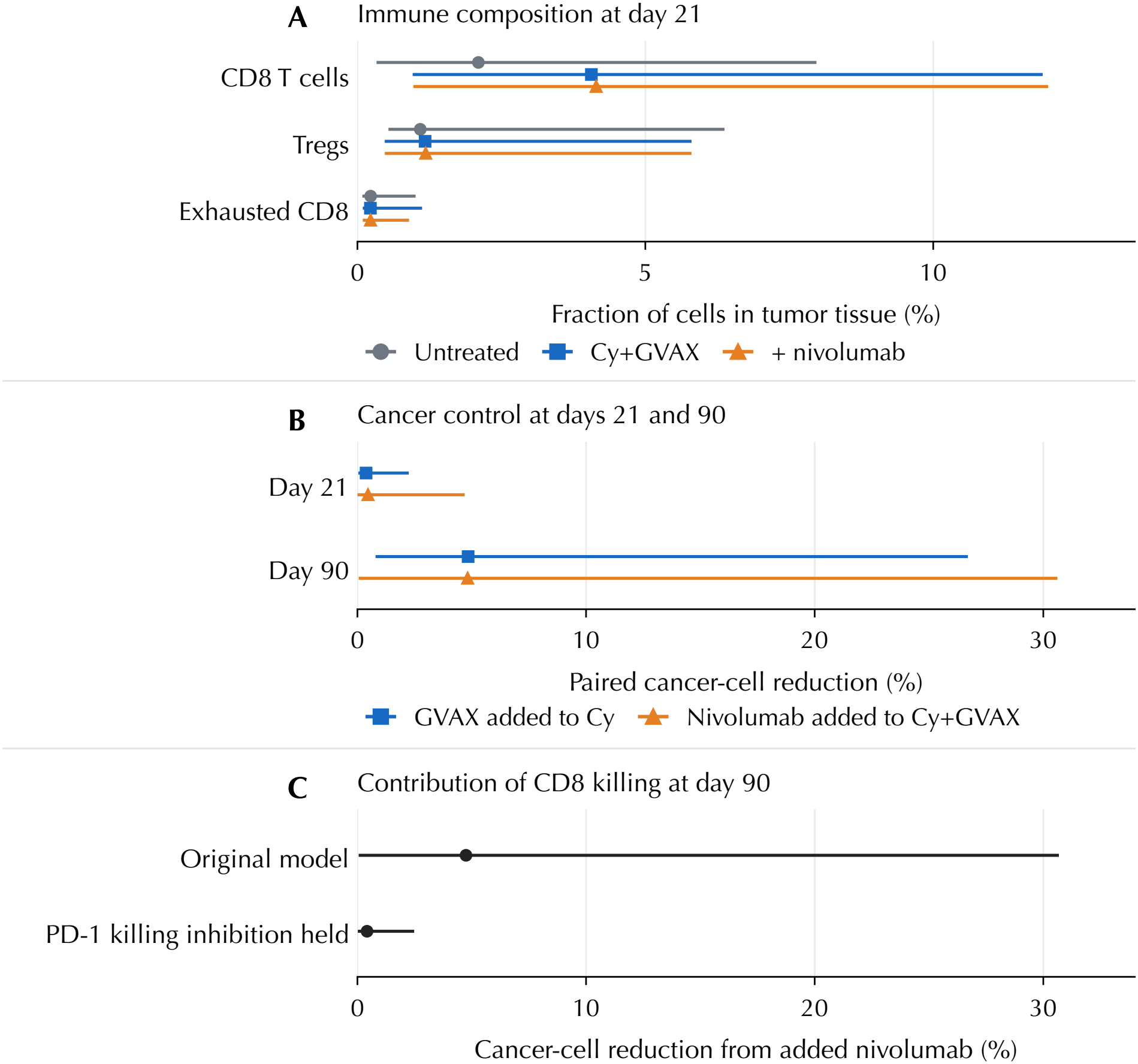
Early immune changes, later cancer control and the contribution of CD8 killing. (A) Patient-median CD8, Treg and exhausted-CD8 fractions at day 21 under untreated progression, Cy+GVAX and added nivolumab. Fractions use all modeled cells in tumor tissue as the denominator. (B) Paired reductions in live cancer cells at days 21 and 90. The two colors use different controls: blue compares Cy+GVAX with Cy alone, and orange compares Cy+GVAX+nivolumab with Cy+GVAX. Each reduction is relative to its own control. Day-90 projections leave tumors in place and retain the original doses and timing. (C) Day-90 cancer-cell reduction from adding nivolumab in the original model and with PD-1 inhibition of CD8 killing held at the matched Cy+GVAX level, retaining nivolumab’s other actions. Points summarize patient medians across 100 fitted populations, and bars span the middle 90% of population medians. The original-model point in C uses the same treatment comparison as the day-90 orange point in B. Cy, cyclophosphamide.

Because changes in killing can precede changes in cancer burden, we next asked whether the early endpoint understated later treatment effects. We continued matched simulations to day 90, leaving tumors in place and keeping the original treatment doses and timing, with no additional doses. We calculated the median paired percentage effect within each fitted population, then summarized these medians across the 100 posterior populations (Supplementary Table S10). By day 90, the median cancer-cell reduction reached 4.84% for GVAX added to Cy and 4.82% for nivolumab added to Cy+GVAX (Figure 5B). Both reductions were larger than at day 21 but still modest. They compare successive treatment steps, each against a different control.

We next asked whether nivolumab produced a similar cancer-cell reduction across the fitted populations or whether its benefit varied substantially. At day 90, the typical cancer-cell reduction from adding nivolumab ranged from 0.05% to 30.6% across the middle 90% of fitted populations. The same treatment schedule therefore produced substantially different predicted benefits across the fitted populations. Early immune composition captured only part of a treatment response that developed over time and varied across populations.

### 2.5 CD8 numbers alone do not explain predicted cancer control

At day 90, adding nivolumab to Cy+GVAX produced a modest additional reduction in live cancer cells (Figure 5B). We asked whether this reduction came mainly from stronger CD8-mediated killing. We compared matched Cy+GVAX simulations with and without nivolumab, measuring average functional CD8 numbers and CD8-mediated killing over the 90 days. Adding nivolumab produced a typical 0.17% decrease in the average functional CD8 count, while the average killing rate per live cancer cell increased by 37.8% (Supplementary Table S11). Stronger modeled killing therefore coexisted with little change in the number of functional CD8 cells.

We next tested whether nivolumab’s direct effect on cancer killing explained this benefit. We kept PD-1 inhibition of CD8-mediated killing at the level in the matched Cy+GVAX arm, while retaining nivolumab’s other actions. The typical day-90 cancer-cell reduction then fell from 4.75% to 0.42% (Figure 5C). Most of this modest predicted reduction therefore relied on removing PD-1 inhibition of CD8 killing.

### 2.6 Reducing collagen changes tumor size and cancer control differently

Tumor volume includes extracellular matrix as well as cells, so removing matrix can shrink a tumor without a comparable reduction in cancer cells. We therefore asked whether reducing collagen production mainly decreased tumor volume or also reduced the number of cancer cells. We halved collagen production while keeping the same starting tumor and Cy+GVAX schedule. At day 90, tumor volume was typically 6.33% lower than with unchanged collagen production, while live cancer cells were only 1.62% lower (Supplementary Table S12). The smaller tumor therefore overstated the reduction in cancer-cell burden.

Collagen can restrict immune access, but it also limits cancer growth in the model. We asked whether releasing this growth restraint offset some benefit of matrix reduction. We repeated the intervention while keeping collagen’s restraint on cancer growth at its original level over time, allowing its effects on immune access and other processes to change. The typical cancer-cell reduction increased from 1.62% to 2.79%. Removing collagen therefore had competing effects: improved access to cancer cells was accompanied by weaker restraint on their growth.

We next asked whether collagen reduction changed the size of the vaccine effect. Here, the vaccine effect is the percentage reduction in cancer cells from adding GVAX to Cy. We calculated this effect with original collagen production and again with production halved, using the same patients. This tests whether collagen reduction modifies the effect of vaccination. At day 90, adding GVAX produced a typical 4.87% cancer-cell reduction with original collagen production and a 7.10% reduction when production was halved (Figure 6A,B; Supplementary Table S15). Reducing collagen production therefore increased the predicted benefit of vaccination.

**Figure 6.**
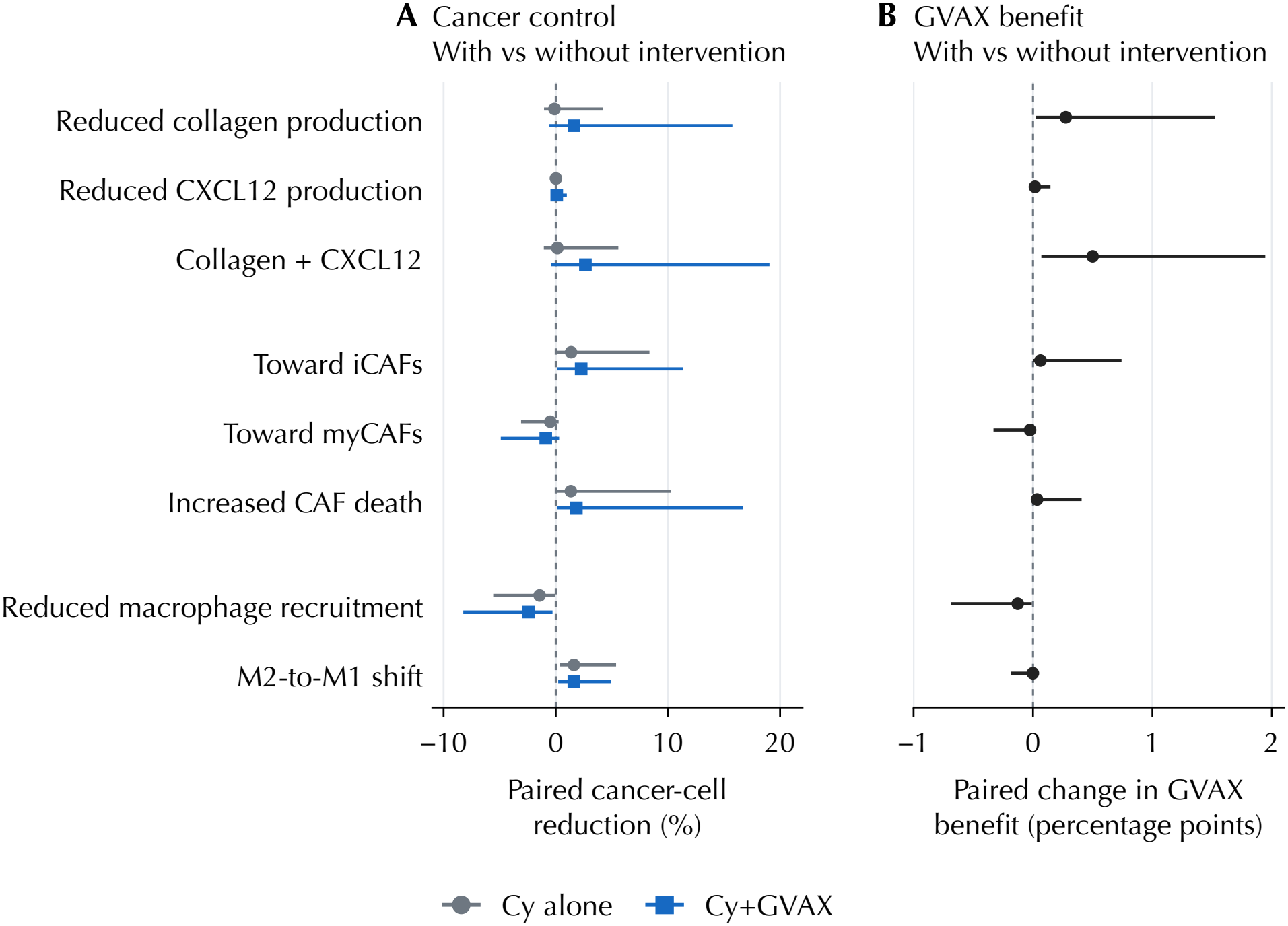
Paired intervention and vaccination effects at day 90. (A) Cancer-cell reduction from each mechanism intervention relative to the same patients without it, under Cy alone (gray circles) and Cy+GVAX (blue squares). (B) Interaction effect: how much the mechanism intervention changes the percentage reduction in cancer cells from adding GVAX to Cy. For each patient, we subtract the vaccine effect without the mechanism intervention from the effect with it, then summarize these differences using medians. The difference is reported in percentage points. It therefore differs from subtracting separately summarized vaccination effects. Rightward indicates greater cancer-cell reduction in A and greater added-GVAX benefit in B. Points summarize patient medians across 100 fitted populations, and bars span the middle 90% of population medians. All branches share each patient’s diagnosis state and retain the original treatment doses and timing. Intervention strengths and numerical screening are described in Supplementary Sections S1.20, S1.21 and S1.22. Cy, cyclophosphamide.

### 2.7 Changing fibroblast state also changes support for cancer growth

Our model gives CAFs a role in supporting cancer growth separate from their effects through collagen and immune regulation. Each CAF state contributes to the number of cancer cells the tumor can sustain. The prior assigns a larger contribution per myofibroblastic CAF (myCAF) than per inflammatory CAF (iCAF) or antigen-presenting CAF (apCAF). These relative weights are modeling assumptions informed by CAF functions, rather than measured differences in cancer-growth support, and can vary during inference. We therefore asked how changing CAF state affected cancer control under this model setup.

We increased transitions from myCAFs to iCAFs and decreased the reverse transition, then tested the opposite shift. Under Cy+GVAX, shifting toward iCAFs produced a typical 2.26% reduction in cancer cells at day 90 compared with the same patients receiving Cy+GVAX without the CAF shift. The shift toward myCAFs instead increased cancer cells by 0.89% (Figure 6A; Supplementary Table S13). Changing fibroblast state could therefore either improve or worsen predicted cancer control.

We next asked whether reduced fibroblast support for cancer growth helped explain the benefit of the iCAF-directed shift. We repeated the shift while keeping the direct CAF contribution to cancer-growth capacity at its original level over time, allowing fibroblast states, collagen and immune processes to change. The typical cancer-cell reduction fell from 2.26% to 0.54% (Supplementary Table S13). Reduced fibroblast support for cancer growth therefore accounted for part of the predicted benefit of changing CAF state.

We also asked whether CAF-state changes altered the added benefit of vaccination. The iCAF-directed shift reduced cancer cells under Cy alone as well as Cy+GVAX. Adding GVAX produced a typical 4.87% cancer-cell reduction without the shift and a 5.84% reduction with it at day 90. The reverse shift toward myCAFs weakened the added vaccine benefit (Figure 6B; Supplementary Table S15). CAF state therefore affected both cancer burden under Cy alone and the additional benefit of vaccination.

### 2.8 Reducing recruitment and shifting macrophages toward M1 have opposite effects

In the model, M1-like macrophages can kill cancer cells, whereas M2-like macrophages suppress T-cell function. We therefore asked whether reducing macrophage recruitment affected cancer control differently from shifting macrophages toward the M1 state. We assume that newly recruited macrophages enter the M1 state and can later become M2 cells. Reducing recruitment therefore limits the supply of both cancer-killing M1 cells and suppressive M2 cells. We compared a 90% reduction in the recruitment coefficient with a fourfold increase in the rate coefficient for transitions from M2 to M1, keeping each patient’s starting tumor and Cy+GVAX schedule unchanged. These tests compared reducing the supply of macrophages with changing the state of cells already present.

At day 90, reducing recruitment produced a typical 2.43% increase in cancer cells compared with the same patients receiving Cy+GVAX without the recruitment change. The M1-directed shift instead produced a 1.61% reduction (Figure 6A; Supplementary Table S14). Reducing recruitment lowered both M1 and M2 counts, whereas shifting cells toward M1 lowered M2 counts while increasing M1 counts. These opposite cancer effects show why the assumed route of macrophage recruitment matters: reducing recruitment also limits the supply of cancer-killing cells.

We then asked whether the M1-directed shift made vaccination more effective or provided a benefit also present under Cy alone. It reduced cancer cells in both drug arms. At day 90, the typical cancer-cell reduction from adding GVAX was 4.84% without a macrophage intervention and 4.79% with the M1-directed shift. Reducing recruitment lowered the added-GVAX benefit to 4.35% (Figure 6B; Supplementary Table S15). The M1-directed shift thus improved cancer control while leaving the typical added benefit of vaccination nearly unchanged.

### 2.9 An independent cohort reveals macrophage and cross-cell covariance mismatches

We next asked whether the calibrated baseline population reproduced immune-cell measurements in a cohort that was not used for calibration. Paired CD8 and CD163 measurements allowed us to examine both cell densities and whether CD8-rich tumors also contained more macrophages. We compared the diagnosed virtual population with an independent treatment-naive resection cohort. Sivakumar et al. (2025) reported paired CD8-positive and CD163-positive densities for 486 quality-controlled APACT tumors. Digitization of Figure 6a recovered 451 pairs for an approximate publication-level assessment (Figure 7). CD163 was compared with modeled M2-like macrophages and, as a sensitivity mapping, total tumor-associated macrophage (TAM) density.

**Figure 7.**
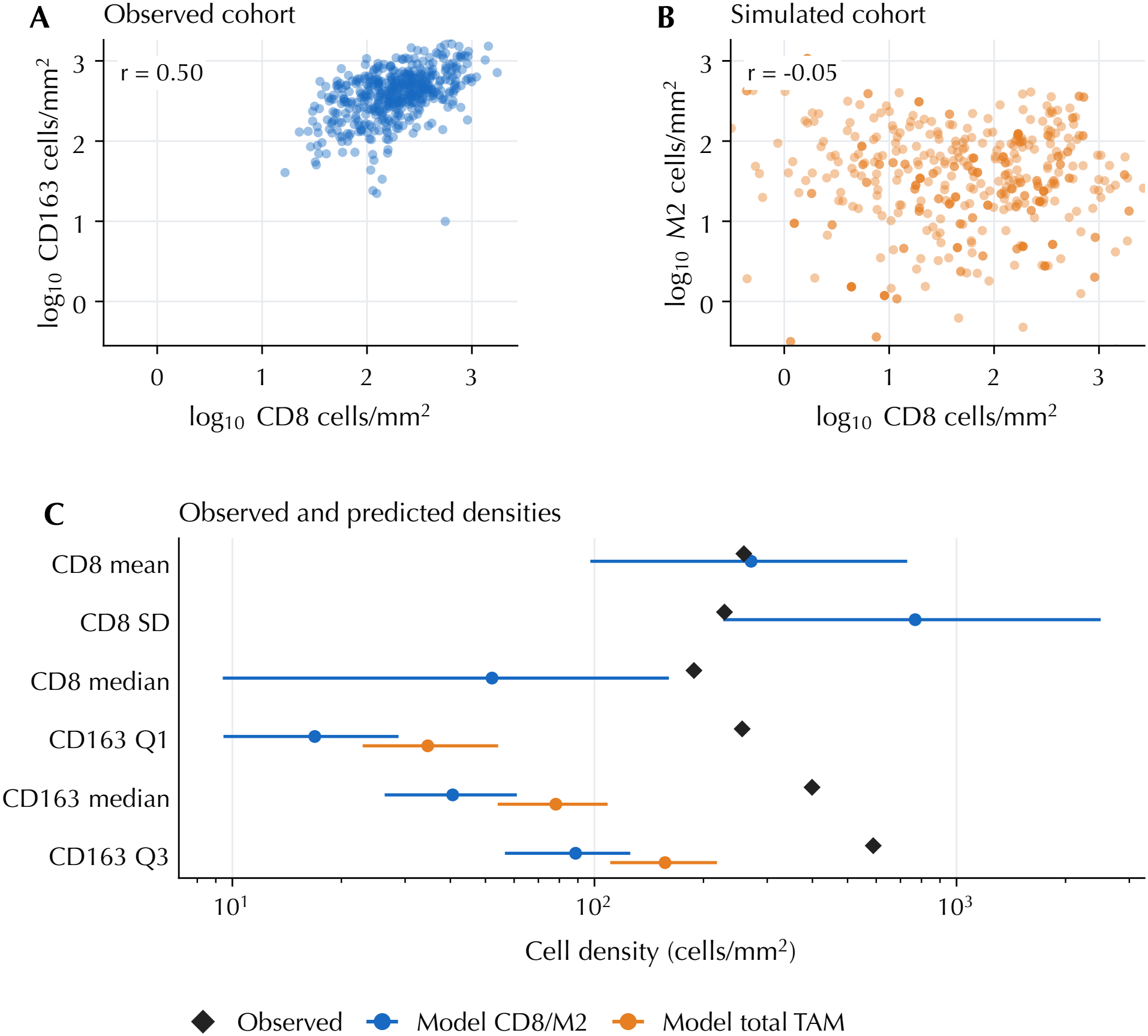
Independent assessment against digitized data from Sivakumar et al. (2025). (A) Observed CD8-positive and CD163-positive cell densities from their Figure 6a. (B) A representative simulated cohort of the same size. Modeled M2 density is reconstructed from total TAM and M1/M2. (C) Observed summaries (black diamonds) and modeled medians with 90% posterior-predictive intervals. Blue intervals use modeled CD8 or M2 density. Orange intervals compare observed CD163 density with total modeled TAM. The 451 digitized pairs yield approximate summaries. Scatter axes show the central 99% of pooled values. SD, standard deviation; Q1 and Q3, first and third quartiles; TAM, tumor-associated macrophage.

We first examined whether the model reproduced both average CD8 density and its variation across patients. The observed mean was 259 cells/mm^2^, compared with a median model prediction of 271 cells/mm^2^. However, the observed median exceeded the model’s 90% predictive interval, and the observed standard deviation was below the median prediction. The model therefore reproduced the mean while generating a more uneven distribution with a longer tail of CD8-rich tumors.

We next examined macrophage abundance using the CD163-positive cell measurements. The observed median density was 399 cells/mm^2^, compared with 41 cells/mm^2^ for modeled M2 macrophages. To check whether the discrepancy depended on comparing CD163 only with M2 cells, we also compared it with all modeled tumor-associated macrophages. Their predicted median was 78 cells/mm^2^. The model therefore underpredicted macrophage density even with this broader comparison.

We finally asked whether the model reproduced the relationship between CD8 and macrophage densities within patients. Observed CD8 and CD163 densities were positively correlated on the log scale (Pearson *r* = 0.496), whereas simulated cohorts showed little association (median *r* = *−*0.031). Because the patient correlation structure was fixed before calibration, this provided an independent test of that assumption. The model did not reproduce the observed tendency for CD8-rich tumors to also be macrophage-rich.

## 3 Discussion

We used a calibrated PDAC population model to ask how immune and stromal mechanisms affect cancer control and the benefit of treatment. The model reproduced 84 of 93 fitting statistics within 90% posterior predictive intervals while retaining differences in immune composition, stroma and growth among patients. The paired experiments then connected these differences to biological questions beyond calibration: when immune changes lead to cancer control, how CD8 killing contributes, and whether changing the tumor environment increases the benefit of vaccination.

The treatment comparisons showed why an early immune measurement can give an incomplete picture of cancer control. At day 21, Cy+GVAX increased the fraction of tumor-tissue cells that were CD8 T cells, but live cancer-cell differences remained small. Continuing the original schedules to day 90 revealed larger cancer effects, with substantial variation across fitted populations. Early immune remodeling and later cancer control therefore describe different parts of the modeled treatment course.

CD8 numbers also did not fully explain cancer control. Nivolumab increased CD8-mediated killing despite little change in average functional CD8 counts. Keeping PD-1 inhibition of killing at its Cy+GVAX level removed most of the added cancer benefit. Separately, entry of other CD8 cells into the progenitor-exhausted pool partly replaced cells returning to the functional state, helping maintain exhausted-cell numbers. These tests identify stronger killing as the main route to cancer benefit in the fitted model, while replacement helps explain the smaller change in the exhausted pool.

The stromal experiments showed why tumor shrinkage and cancer-cell control should be assessed separately. Reducing collagen production removed matrix and decreased tumor volume more than live cancer burden. Collagen reduction also released a modeled restraint on cancer growth, offsetting part of the benefit from improved immune access. CAF-state changes affected cancer control through another route: their direct contribution to cancer-growth capacity. The model assigns greater support per myCAF than per iCAF, and keeping that support fixed removed part of the benefit of an iCAF-directed shift. These comparisons separate matrix removal from changes in the conditions that support cancer growth.

The treatment interactions ask whether changing a mechanism makes the effect of vaccination larger or smaller. We measured the percentage reduction in cancer cells from adding GVAX to Cy, then compared that reduction with and without each mechanism intervention. Collagen reduction increased the vaccine effect. An M1-directed macrophage shift instead reduced cancer burden under both regimens while leaving the typical added vaccine effect nearly unchanged. Reducing macrophage recruitment increased cancer burden under the model’s assumption that recruited cells enter the cancer-killing M1 state. These comparisons show why it helps to model interventions and treatments together: improving cancer control does not necessarily mean increasing the effect of vaccination.

The baseline analyses further showed why immune fractions need careful interpretation. A higher progenitor-exhausted fraction mainly marked tumors with fewer CD8 cells at diagnosis, which had larger proportional gains but smaller absolute increases in CD8 fraction. Adjustment for starting CD8 abundance weakened the association with fold change. Similarly, the trial’s CD8 infiltration increase was measured in lymphoid aggregates, whereas our calibration targets describe non-aggregate tumor regions (Li et al., 2022). These findings make baseline abundance and tissue location important when relating model readouts to measured immune changes.

The independent Sivakumar cohort exposed discrepancies that calibration-fit checks could not reveal. Mean CD8 density transferred reasonably, but the model underestimated central CD8 and macrophage densities and missed their positive association within patients. These differences could reflect biological relationships absent from the model, its fixed patient-correlation structure, or differences in tissue sampling and cell classification. Matched measurements of immune and stromal states within patients would help distinguish these explanations and constrain their relationships directly.

The main limitations concern the data and the biological assumptions underlying these projections. Calibration relied largely on aggregate, cross-sectional measurements with different markers, denominators and tissue regions. These data do not identify the full patient-correlation structure, which was fixed using biological axes. The ODE model does not resolve tissue-scale spatial organization or PD-1/EOMES marker combinations. Relative CAF growth-support weights and M1 entry of recruited macrophages are modeling assumptions, so their intervention findings depend on those choices. Patient-count and numerical checks assessed sampling and simulation stability, but alternative correlation structures and population-width priors remain untested. The treatment and mechanism results are model projections rather than validated clinical benefits.

The next useful measurements are paired pretreatment and post-treatment cell counts, activation and exhaustion phenotypes, and joint immune–stromal measurements from the same patients. Spatial and single-cell data from the neoadjuvant studies could help connect these readouts to the model (Li et al., 2022; Montagne et al., 2025). The current comparisons identify specific questions for those data: whether collagen reduction increases vaccine benefit, how CAF state supports cancer growth, and when macrophage recruitment or polarization favors cancer control. Beyond GVAX, the same framework could be adapted to other pancreatic cancer vaccines, such as KRAS-targeted or personalized neoantigen vaccines, by updating how the model represents vaccine antigen delivery and T-cell priming.

## 4. Methods

### 4.1 Model framework and PDAC-specific extensions

The PDAC model extends the tumor–immune QSP framework of Wang et al. (2022) and the subsequent spatial HCC implementations of Zhang et al. (2024, 2026). Compartments, trafficking conventions, receptor-binding pharmacology, and mechanisms inherited without material change were retained. The present work adds or substantially revises the PDAC stroma, extracellular matrix (ECM), subtype-resolved conventional dendritic cells (cDCs), local T-cell homeostasis and exhaustion, myeloid–stromal coupling, tumor antigen release, and the GVAX and low-dose cyclophosphamide interventions. The scientific roles and defining relationships are summarized below. The complete state balances, modifier definitions, dimensional conventions, and treatment fluxes are reported in Supplementary Methods, which provide the full cumulative model specification.

### 4.2 PDAC stromal and immune extensions

#### Stroma and extracellular matrix

The stromal extension resolves quiescent pancreatic stellate cells and inflammatory, myofibroblastic, and antigen-presenting CAF states (Figure 1A) (Öhlund et al., 2017; Elyada et al., 2019; Biffi et al., 2019). TGF-*β* drives the myCAF program, whereas IL-1 drives the iCAF program, is antagonized by TGF-*β*, and is amplified by IL-6. Let *T, L*_1_, and *L*_6_ denote the tumor-compartment concentrations of TGF-*β*, IL-1, and IL-6. The central signaling terms are

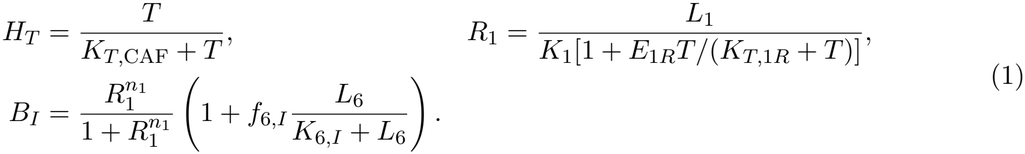

Here *H*_*T*_ is the TGF-*β* activation gate, *R*_1_ is the effective IL-1 signal after TGF-*β* antagonism, and *B*_*I*_ is the IL-1 drive amplified by IL-6. These terms control stellate-cell activation and reversible iCAF–myCAF transitions. Activated CAFs proliferate within subtype-specific shares of a shared stromal capacity, undergo constitutive death and tumor-clearance-linked loss, and provide distinct sources of collagen, TGF-*β*, vascular support, IL-6, CXCL12, and antigen-dependent helper-to-Treg conversion. All four cell balances and the associated source terms are given in Supplementary Methods.

The modeled extracellular matrix is represented by collagen produced by myCAFs. Collagen contributes explicitly to tumor volume and is lost through constitutive and M2-dependent turnover. Its volume fraction *ϕ*_*L*_ determines pore size and stiffness:

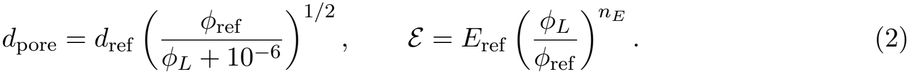

Here *d*_ref_, *ϕ*_ref_, and *E*_ref_ are the reference pore size, collagen fraction, and stiffness, and *n*_*E*_ controls the stiffness response. Pore gates reduce cDC access and cancer-nest access by CD8 cells, while stiffness promotes CAF persistence and CD8 dysfunction (Wolf et al., 2013; Kuczek et al., 2019; Calvo et al., 2013). CXCL12 further reduces CD8 entry, and IL-6 increases MDSC recruitment and M2-like polarization. The collagen fraction also attenuates the realizable cancer-cell carrying capacity.

#### Dendritic-cell subtypes and antigen presentation

The cDC formulation is an enhancement of the inherited lumped APC/mature-APC module. Immature and mature populations are resolved into cDC1 and cDC2 in the tumor and draining lymph node. Tumor-cell death, IL-12, IL-10, and TGF-*β* jointly determine maturation,

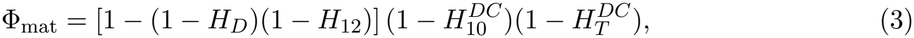

Here *H*_*D*_ is a damage-associated gate driven by cancer-cell death, *H*_12_ is an activating IL-12 gate, and 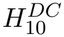 and 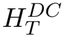 are inhibitory IL-10 and TGF-*β* gates. Subtype identity is retained for priming. Mature cDC1 cross-presents tumor antigen to CD8 cells with bounded CD4 help, whereas mature cDC2 supplies the MHC-II route to conventional CD4 cells and the shared cDC2-capacity route to natural and induced Tregs (Wculek et al., 2020; Schoenberger et al., 1998):

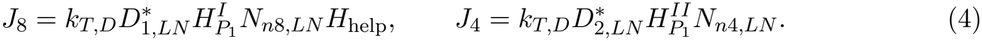

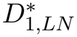 and 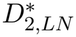 are mature lymph-node cDC1 and cDC2 counts, *N*_*n*8,*LN*_ and *N*_*n*4,*LN*_ are naive T-cell counts, 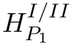 are antigen-presentation gates, and *H*_help_ is bounded CD4 help. In inherited equations that depend only on total APC abundance, cDC1 and cDC2 are summed to preserve the antecedent antigen-processing structure.

#### T-cell homeostasis and exhaustion

The systemic T-cell trafficking structure is inherited, but lymph-node expansion now uses a local IL-2 supply–demand niche in which activated helper and CD8 cells provide IL-2 and activated CD8 cells and CD25-high Tregs consume it (Busse et al., 2010; Oyler-Yaniv et al., 2017). CD4 help licenses the costimulatory contribution to CD8 division. Tumor entry depends on vascular access and CXCL12 exclusion, while saturating nonnegative renewal terms govern local CD8, helper, and Treg homeostasis.

Functional tumor CD8 cells can enter progenitor-exhausted and terminally exhausted states through chronic antigen, Treg/IL-10, PD-1/PD-L1, and ECM-stiffness routes. Only the progenitor compartment is reinvigorated by anti-PD-1, consistent with stem-like T-cell niches (Miller et al., 2019; Jansen et al., 2019; Siddiqui et al., 2019). CD8-mediated cancer killing is reduced independently by collagen exclusion, Tregs, checkpoint engagement, myeloid nitric oxide and arginase, and TGF-*β*. Helper exhaustion is represented by a separate reversible reservoir.

#### Myeloid regulation

The myeloid extension retains M1-like macrophages, M2-like macrophages, and MDSCs but revises recruitment, polarization, and mediator production for PDAC. CCL2 recruits both lineages. IL-6 amplifies MDSC entry and M2 polarization, IL-12 and IFN-*γ* favor M1-like polarization, and IL-10 and TGF-*β* favor M2-like polarization (Huang et al., 2007; Gu et al., 2021; Sharma et al., 2021). M1-mediated phagocytosis and CD8 killing feed one cancer-death accumulator, which drives both HMGB1-dependent cDC maturation and tumor-antigen release. This construction couples tumor killing, antigen availability, and subsequent priming without counting the same death event twice. The complete cytokine, checkpoint, antigen-release, and cross-compartment balances are reported in Supplementary Methods.

### 4.3 Treatment mechanisms

The modeled neoadjuvant regimens are GVAX plus low-dose cyclophosphamide, with or without nivolumab. The urelumab-containing arm of the source platform trial is outside this model’s treatment scope (Heumann et al., 2023).

#### GVAX

GVAX is represented as an intradermal depot of irradiated, GM-CSF-secreting allogeneic PDAC cells. A 5 *×* 10^8^-cell dose is applied on day 7. Cleared vaccine cells release antigen and a representative danger signal, while GM-CSF recruits dendritic cells. Both antigen and danger are required for productive maturation. Vaccine-site dendritic cells enter the draining lymph node as cDC2-like cells and transfer antigen to resident cDC1, consistent with the dependence of GM-CSF-based vaccines on host cDC1 (Ferris et al., 2022). GVAX also broadens the recruited T-cell repertoire, increases help-licensed expansion, and adds an antigen-gated tumor-local CD8 proliferation source. The dose, antigen-handoff flux, and local-proliferation flux are

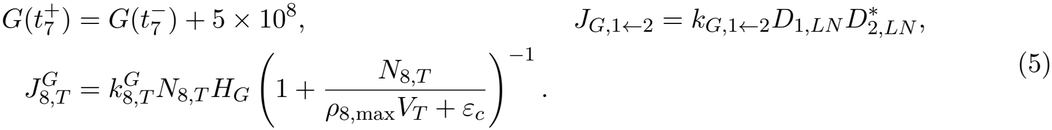

*G* is the injection-site vaccine-cell count, and *H*_*G*_ is the vaccine-antigen gate. The flux *J*_*G*,1*←*2_ transfers antigen from mature cDC2 to resident cDC1 in the lymph node. The flux 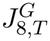 acts on the tumor-CD8 count *N*_8,*T*_ and saturates as that count approaches the local capacity *ρ*_8,max_*V*_*T*_.

#### Low-dose cyclophosphamide

Low-dose cyclophosphamide is modeled as Treg-directed immunomodulation rather than direct cancer cytotoxicity. A 380-mg dose is applied on day 6.

Parent-drug amount declines by first-order clearance in the central compartment. This simplified pharmacokinetic/pharmacodynamic (PK/PD) representation links drug exposure to an immediate Treg effect and a delayed indirect response. Parent-drug exposure acutely depletes tumor Tregs and drives a slower indirect-response state that suppresses local Treg renewal after the parent drug has cleared:

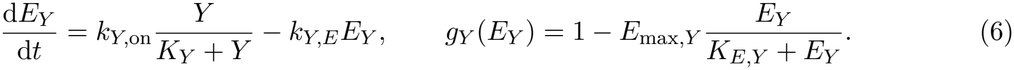

Here *Y* is the parent-drug amount, *E*_*Y*_ is the delayed Treg-suppression state, and *g*_*Y*_ scales tumor-Treg renewal from its untreated value of 1 toward its maximally suppressed value. The constants *K*_*Y*_ and *K*_*E,Y*_ are the half-maximal parent-drug and effect-state scales, and *E*_max,*Y*_ is the maximum fractional inhibition. The acute depletion flux and complete Treg balance are given in Supplementary Methods.

#### Nivolumab

Nivolumab is administered on day 6 at 3 mg/kg for a standardized 70-kg virtual patient, matching the predominant weight-based regimen in the source trial (Li et al., 2022; Heumann et al., 2023). The antibody-distribution and bivalent PD-1-binding structure follows the inherited QSP framework (Wang et al., 2022). Related HCC applications modeled nivolumab in combination with cabozantinib (Zhang et al., 2024, 2026). In the present implementation, the central clearance, central-to-peripheral exchange, and central and peripheral volume-fraction values are sourced to the population-PK analysis of Bajaj et al. (2017). This does not import that study’s full covariate or time-varying-clearance model. PD-1 blockade modulates checkpoint inhibition of CD8 killing, entry into exhaustion, progenitor-exhausted reinvigoration, and inherited macrophage phagocytosis. No separate effect on priming, GVAX clearance, cDC recruitment, or tumor growth was introduced.

### 4.4 Calibration evidence and model-observable mapping

The whole-model dataset was restricted to quantitative human-PDAC summaries for which the modeled scenario, cohort size, observation time, and corresponding model readout could all be specified. It contains 37 targets contributing 93 statistics from 21 cohorts in 17 studies. These comprise 52 baseline, 2 untreated-progression, 18 GVAX, and 21 GVAX plus nivolumab statistics. Supplementary Table S2 accounts for the contributing cohorts and source studies at the level of individual statistics.

A target is a model-linked quantity measured at one time in a defined patient group from a source study (a cohort). Each reported summary of that target (e.g., a mean, standard error, or quantile) contributes one calibration row. Each target includes an observation function that converts the simulated state into the quantity reported by its source. For virtual patient *n* in scenario *a*, the model is evaluated at the target time *t*_*q*_, converted to observable 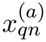, and then summarized across the matched virtual cohort:

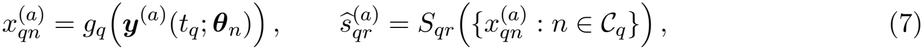

Here ***y***^(*a*)^(*t*_*q*_; ***θ***_*n*_) is the QSP state generated with patient parameter vector ***θ***_*n*_, *q* indexes the target, *r* a statistic reported for that target, and *C*_*q*_ the matched virtual cohort. The function *g*_*q*_ applies the source-specific denominator and units, while *S*_*qr*_ reproduces its mean, spread, or type-7 sample quantile.

Residuals were evaluated on scales appropriate to each statistic: logit for means and quantiles of fractions, inverse hyperbolic sine for other means and quantiles, and log for strictly positive measures of spread. Statistics reported from the same cohort were resampled together so that they were compared using the same virtual-patient sample. Two documented patient-sharing blocks likewise preserved known overlap between cohorts. Complete observation functions, comparison rules, and the full set of reported statistics are provided in Supplementary Methods and Supplementary Table S2.

### 4.5 Stage 1: targeted-evidence parameter inference

Model fitting was organized in two Bayesian stages. Stage 1 used targeted mechanistic evidence to estimate posterior distributions for individual QSP parameters and small parameter groups. Stage 2 used those posteriors as priors for the population centers and jointly calibrated the full model against all 93 clinical statistics. This division is important because those population statistics inform only a subset of directions in the 219 varying parameters. The two-stage design focuses whole-model calibration on the population directions supported by the clinical data.

Literature evidence was identified and codified with MAPLE (Eliason and Popel, 2026b). Investigators reviewed source fidelity, mechanistic mapping, assumptions, and uncertainty. Bayesian inference and posterior aggregation were performed with qsp-submodel (Eliason, 2026). The retained library contains 134 targets from 121 primary-source records, defines 374 observation terms, and directly constrains 147 parameters.

Positive target observations use a lognormal likelihood whose width combines sampling and source-to-model translation uncertainty:

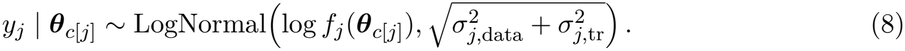

*y*_*j*_ is target observation *j, f*_*j*_(***θ***_*c*[*j*]_) is its submodel prediction from the connected parameter component, and *σ*_*j*,data_ and *σ*_*j*,tr_ represent observation and source-to-model translation uncertainty. Normal likelihoods are used when observations can be nonpositive. Translation widths combine recorded penalties for indication, species, source quality, perturbation, tumor-microenvironment compatibility, measurement directness, temporal resolution, and experimental system, with an irreducible log-scale floor of 0.15.

Six related biological families are partially pooled: CAF death rates, immune TGF-*β* half-maximal concentrations, myeloid IL-6 half-maximal concentrations, naive-T-cell death rates, CXCL12 secretion rates, and IL-10 secretion rates. For family *g*, members follow

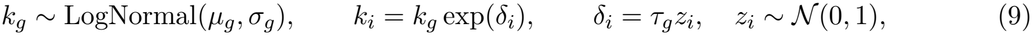

Here *µ*_*g*_ and *σ*_*g*_ define the family-level lognormal distribution, while *τ*_*g*_*z*_*i*_ permits member-specific deviations. An independently justified directional offset is used only where supported. This permits an evidence-supported member to inform an unmeasured but related process while retaining member-specific variation.

We represented which literature targets informed which parameters as a graph. Its 109 disconnected groups were inferred separately, while parameters linked through common evidence were estimated jointly. The resulting aggregate contains posterior distributions for 152 parameters. Each distribution was stored on the log scale as a grid of 199 quantiles, preserving its nonparametric shape.

For parameters estimated jointly, dependence between their posterior uncertainties was retained using a rank-based Gaussian copula. After weak correlations were removed, 56 parameters formed 23 dependence blocks (Supplementary Table S3). Parameters from disconnected groups were assigned zero correlation. One vaccine-dependent CD8 proliferation parameter had no direct quantitative target. Rather than assigning it an independent prior, it was modeled as a noisy fraction of the constitutive tumor-CD8 proliferation rate. Sampler choices, diagnostics, quantile interpolation, correlation thresholding, and checks that analysis outputs match the current inputs are reported in Supplementary Methods.

### 4.6 Stage 2: whole-model virtual-population calibration

The Stage 1 posterior marginals and copula were used to construct the Stage 2 prior for the transformed population center ***µ***. Thus the posterior uncertainty learned from targeted mechanistic evidence became prior uncertainty for whole-model calibration. It was not interpreted as patient-to-patient variability, which was specified separately. The two forms of uncertainty are therefore kept conceptually separate. For virtual patient *n*,

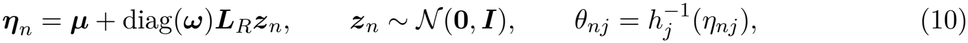

***µ*** is the transformed population center, ***ω*** contains between-patient widths, and ***L***_*R*_ encodes elicited between-patient correlation. The transform *h*_*j*_ is log for positive parameters and logit for intrinsically bounded fractions.

Initial between-patient widths were assigned using six biological role classes. Patient traits and lumped mechanisms received the broadest distributions, default biological parameters received intermediate widths, and packing limits, material constants, and structural parameters received progressively narrower widths. These assignments describe expected variation among patients and are distinct from the Stage 1 uncertainty in ***µ***.

Between-patient correlations were not estimated from the aggregate clinical dataset. Instead, signed parameter coefficients, or loadings, were specified on eight elicited patient axes. A loading specifies the direction and strength of the parameter’s standardized deviation as a shared patient axis increases. These coefficients were used to construct the sparse positive-definite correlation 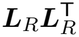. The axes describe myCAF desmoplasia, iCAF chemokine exclusion, suppressive myeloid biology, Treg/apCAF tolerance, effector-T-cell inflammation, growth/angiogenesis, antigenicity/priming, and exhaustion/checkpoint biology. At least one loading was assigned to 83 of the 219 varying parameters, allowing parameters linked to the same axis to covary across patients. The other 136 parameters still varied among patients according to their assigned widths, but their deviations were sampled independently of all other parameters. The correlation matrix remained fixed during Stage 2. Calibration could update the overall scale and relative pattern of the widths only along the sensitivity-based directions described below. The complete role rubric, loading rationales, and width-update parameterization are given in Supplementary Methods.

We then used Bayes-VPop to update this population prior under untreated baseline, untreated progression, GVAX, and GVAX plus nivolumab scenarios. Scenario-specific neural-network emulators mapped the 219 patient parameters to the model readouts required by the dataset. Population center and width changes were represented by 20 and 12 sensitivity-based reduced coordinates, respectively. For each proposed population, 2,000 fixed correlated candidate-patient draws were propagated through the emulators. Patients entered the finite-cohort calculation in proportion to the probability that a fixed diagnosis classifier assigned them to the diagnosed population. The same candidate draws and resampling uniforms were used at every proposal. This eligibility-proportional construction conditions the fit on diagnosis without a discontinuous accept/reject gate. Both the outcome emulators and the fixed diagnosis classifier were evaluated against independent QSP simulations from the population-prior region used for fitting and from a deliberately broader parameter region.

The likelihood compared 1,000 bootstrap replicates of each cohort with the reported transformed statistics while propagating finite-cohort and omitted-coordinate uncertainty. Emulator and classifier approximation errors were assessed externally rather than estimated jointly in the likelihood. Posterior sampling used 4 independent runs of the differential-evolution affine-invariant ensemble sampler (AIES). Each run used a distinct random seed and contained 64 interacting walkers, with 4,000 warm-up iterations and 100,000 retained iterations per walker. Each run started from its corresponding preliminary run’s final saved walker positions with fresh random seeds and a new warm-up. All retained iterations were saved. Mean acceptance was 0.099. Convergence was assessed across the independent runs for both fitted coordinates and emulator-derived biological summaries. The latter agreed across runs, with a maximum rank *R̂* of 1.002 and minimum pairwise overlap of 90% intervals of 0.961. Autocorrelation estimates nevertheless identified weakly mixed parameter directions. Complete parameter- and output-level diagnostics, including Monte Carlo errors and effective iteration counts, are reported in Supplementary Methods. Posterior draws generated fresh virtual populations for posterior predictive checks, and the full QSP ODE simulator produced the final treatment comparisons.

Algorithm derivation, architecture and training choices, held-out emulator accuracy and classifier probability-calibration diagnostics, benchmark validation, and general convergence assessment of Bayes-VPop are reported in its separate methods paper (Eliason and Popel, 2026a). The present study reports the application-specific design and diagnostics needed to interpret the PDAC results. Supplementary Methods report how these procedures were instantiated for the PDAC analysis, including the eligibility-weighted cohort definition, retained dimensions, finite-cohort resampling, sampling settings, and fit-specific convergence diagnostics.

Prior-to-posterior learning was summarized on the transformed population coordinates. For parameter *j*, we calculated

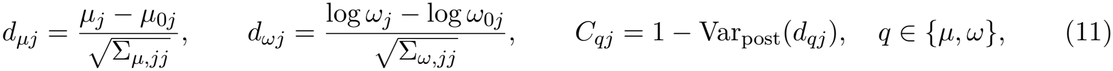

where *d* is a marginal-prior-standardized shift and *C* is variance contraction. The standardized marginal prior variance is one, so negative *C* denotes posterior variance expansion. Because calibration estimated only the retained sensitivity directions, we reconstructed the full parameter coordinates before calculating these summaries. Components outside the retained subspaces were sampled from their conditional distribution under the same linearized approximation used in the reduced likelihood.

The summaries used 100 posterior draws sampled evenly across the 4 independent runs so that no run dominated the result. The initial tumor-diameter distribution was fixed during calibration and was therefore excluded from the learning analysis. To select a legible set of coordinates for the main-text figure without manual curation, center and width coordinates were ranked separately by |E_post_ *d*| + max(*C*, 0). This ranking affected display only. The complete, unthresholded inventory is reported in Supplementary Table S4.

### 4.7 Biological endpoints and paired treatment contrasts

Treatment effects were organized according to the biological endpoints and reporting hierarchy in Table 2. Let *U, G*, and *N* denote the untreated clinical-progression, GVAX plus low-dose cyclophosphamide, and GVAX plus low-dose cyclophosphamide plus nivolumab scenarios, respectively. The untreated comparator at day 21 is taken from the clinical-progression trajectory. The baseline scenario is reserved for the diagnosis state at day 0.

**Table 2.** Model outcomes, comparisons, and time points. All treatment contrasts are paired within virtual patient. *U* denotes untreated progression, *G* denotes GVAX plus low-dose cyclophosphamide, and *N* denotes GVAX plus low-dose cyclophosphamide plus nivolumab. For the day-21 immune analyses, Δ_*G*_ = log_2_(*B*_*G*_*/B*_*U*_) and Δ_*N*_ = log_2_(*B*_*N*_ */B*_*G*_) denote the paired CD8/Treg contrasts. Day-90 results are model projections with no resection or additional doses.

| Endpoint | Definition | Scenario and time |
|---|---|---|
| **Primary treatment endpoints** |  |  |
| Immune remodeling | Fractions of modeled nucleated tumor-tissue cells that are total CD8 T cells, Tregs, or exhausted CD8 T cells | *U*, *G*, and *N* at day 21 (scheduled resection in the treatment arms) |
| CD8/Treg balance | Ratio of total CD8 T cells to Tregs and its within-patient log<sub>2</sub> fold change between scenarios | *G* versus *U*, and *N* versus *G*, day 21 |
| **Baseline and mechanistic summaries** |  |  |
| Population heterogeneity | CD8/Treg balance; progenitor- and terminal-exhausted fractions of total CD8; M1/M2 ratio; mature cDC fraction; collagen fraction; iCAF fraction of CAFs; untreated diameter growth | Diagnosis, day 0; growth from the untreated trajectory |
| Treatment mechanism (early immune and stromal changes) | Paired changes in exhausted CD8 composition, M1/M2 ratio, cDC abundance and maturation, collagen fraction, and CAF composition | *G* versus *U*, and *N* versus *G*, day 21 |
| **Exploratory analyses** |  |  |
| Baseline-response associations | Within-population rank associations between diagnosis-time immune–stromal phenotypes and paired CD8/Treg remodeling; multivariable and response-component sensitivity analyses (Supplementary Section S1.18) | Day-0 phenotypes versus Δ<sub>*G*</sub> and Δ<sub>*N*</sub> at day 21 |
| Tumor burden | Live cancer-cell contrasts (Supplementary Table S10) and tumor volume (Supplementary Table S8) | Cancer cells: adding GVAX to Cy or nivolumab to *G*, days 21 and 90. Volume: day 21 in the original treatment comparisons. |
| Mechanistic interventions | Live cancer-cell counts after changing CD8 killing, collagen production, CAF state, or macrophage recruitment or state. Tumor volume was also assessed after reducing collagen production. | Matched simulations with and without the mechanism change, day 90. Vaccination effects compare Cy alone with *G*. |

The primary endpoint family maps measured CD8, Treg, and PD-1-positive CD8 fractions to modeled total CD8, Treg, and exhausted-CD8 fractions at resection. PD-1 positivity is an imperfect proxy for functional exhaustion. If *N*_8_ is the sum of functional, progenitor-exhausted, and terminally exhausted CD8 cells, *N*_*R*_ is the Treg count, *N*_8,*p*_ and *N*_8,*x*_ are the two exhausted CD8 states, and *N*_nuc_ is the modeled nucleated-cell total, these fractions are

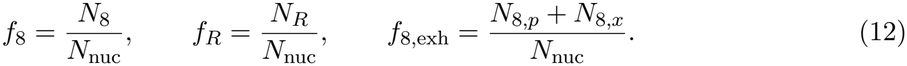

The modeled denominator includes cancer, immune, and stromal cells in the tumor compartment. It approximates the measured total of nucleated cells in the sampled tumor region, but does not include every cell population present in tissue, such as B cells.

The headline integrative pharmacodynamic endpoint is the effector-regulatory balance *B* = *N*_8_*/N*_*R*_ = *f*_8_*/f*_*R*_. For virtual patient *i*, the two primary paired contrasts are

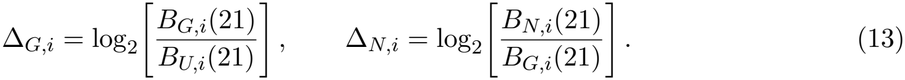

Because the treatment dataset reports marginal CD8 and Treg summaries rather than patient-level CD8/Treg ratios, the population distribution of *B* is a model-derived quantity that depends partly on the inferred dependence structure. We therefore report *f*_8_ and *f*_*R*_ alongside every result for *B*. We also report the exhausted-CD8 fraction *f*_8,exh_ to distinguish total CD8 accumulation from changes in exhaustion. The paired effects remain continuous primary outcomes. For descriptive summaries, a ratio fold change above 1.20 is classified as favorable, a fold change from 0.80 through 1.20 as neutral, and a fold change below 0.80 as unfavorable. We repeat this categorization with 10% and 50% practical-change thresholds as sensitivity analyses (Supplementary Table S7).

For each posterior draw, contrasts are computed within virtual patient before calculating the population median, interval, and fractions in the three descriptive response categories. Those draw-level summaries are then aggregated across the posterior. Virtual patients from different posterior populations are not pooled and treated as independent observations. Day-21 tumor-volume change is retained as a mechanistic projection, not a primary response, because the neoadjuvant dataset contains immune measurements at resection but no treated tumor-burden target and the interval is short relative to durable tumor control.

To avoid relying on the calibration emulators for the reported treatment comparisons, we reran the selected virtual patients with the full QSP ODE model. We selected 25 posterior draws from each of the 4 independent runs of the Bayesian fitting procedure, yielding 100 posterior populations. Within each population, 500 virtual patients were sampled in proportion to their predicted diagnosis eligibility. This patient count improved precision for population tails while remaining computationally tractable. We repeated the summaries with nested 125- and 250-patient subsets to assess sensitivity to virtual-patient sample size. Eligibility probabilities came from the same fixed diagnosis classifier used during fitting. They supplied sampling weights, not a hard guarantee that every row would satisfy the full simulator’s diagnosis-time admissibility rules. The same reconstructed patient parameter vector was simulated under *U, G*, and *N*, and paired contrasts were retained only when all three full-QSP trajectories completed successfully and passed the model’s diagnosis-time admissibility rules. Full-QSP screening found that approximately 43% of sampled rows fell outside the admissible diagnosis window and 4.8% encountered integration failure. Of the 50,000 sampled virtual-patient assignments, 26,168 had successful simulations and finite endpoints in all three arms. The median number retained per posterior population was 268 (range, 61–420). Because fitting already weighted virtual patients by their chance of passing diagnosis screening, excluding patients that failed the exact diagnosis check matches how the population was calibrated. Computational details and exclusion counts are given in Supplementary Methods.

#### Exploratory baseline-response associations

We evaluated seven prespecified diagnosis-time phenotypes: CD8/Treg balance, progenitor- and terminally exhausted fractions of CD8, M1/M2 ratio, mature-cDC fraction, collagen volume fraction, and iCAF fraction of total CAFs. These analyses are descriptive and model-derived. No clinical outcome was available, and robustness to alternative between-patient covariance structures was not tested. Within each posterior population, we calculated Spearman correlations between each phenotype and the paired contrasts Δ_*G*_ and Δ_*N*_. We summarized the resulting 100 population-specific coefficients by their median, 5th and 95th percentiles, and fraction with the same sign. Sensitivity analyses compared the upper and lower within-population response quintiles, removed repeated parameter vectors introduced by eligibility-weighted resampling, and fitted a regression using ranked values of treatment response and all seven baseline phenotypes together. Within each population, we replaced each variable’s values with their ranks from lowest to highest, standardized the ranks to mean zero and unit standard deviation, and fitted a linear regression. Each coefficient describes the association of one phenotype with response after accounting for the other six. Associations with the paired changes in CD8, Treg, and exhausted-CD8 fractions were examined to determine which component produced a CD8/Treg association. Virtual-patient rows were analyzed within posterior population, preserving the hierarchy between patient heterogeneity and uncertainty across posterior draws.

To examine the role of baseline abundance, we calculated partial rank correlations between baseline progenitor-exhausted CD8 fraction and Δ_*G*_, controlling for baseline total CD8 fraction alone or together with baseline Treg fraction. We compared CD8 fold changes with absolute differences in CD8 fraction between treated and untreated simulations. These checks used all posterior populations. Absolute cell counts, the fraction of progenitor capacity occupied, and simulations changing one parameter at a time after diagnosis were examined in the existing representative 60-patient trajectory subset, as detailed in Supplementary Methods.

### 4.8 Independent publication-level assessment

The external assessment used Figure 6a of Sivakumar et al. (2025), which reports paired CD8-positive and CD163-positive densities in treatment-naive, resected primary PDAC. This study and figure were not included in the whole-model calibration dataset. Digitization recovered 451 paired points on the printed log_10_ density axes. Because image extraction does not recover every plotted point exactly, all derived statistics are reported as approximate. The resulting pairs support a publication-level assessment of immune-cell distributions and their cross-patient association.

Using 100 posterior draws, with equal numbers selected from each of the 4 independent runs of the Bayesian fitting procedure, we generated a fresh diagnosed virtual cohort of size 451 for each draw using eligibility-proportional sampling. Model CD8 density was compared directly with the CD8-positive density. The primary macrophage mapping reconstructed M2 density from total TAM density *N*_*M*_ and the modeled M1/M2 ratio *R*_12_,

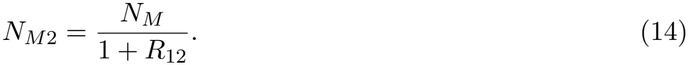

Because CD163 positivity need not equal the model’s M2 lineage definition, we also compared CD163 with total TAM as a sensitivity mapping. Assessment statistics included the CD8 mean, standard deviation, and median, the CD163 first quartile, median, and third quartile, and the Pearson correlation of paired log_10_ densities. Posterior predictive intervals summarize these statistics across posterior draws and fresh finite cohorts.

### 4.9 Use of artificial intelligence

Claude Opus 4.6 (Anthropic, model identifier `claude-opus-4-6)` and GPT-5.1 (OpenAI, model identifier gpt-5.1) supported literature search, data extraction, and code generation. Claude Code assisted manuscript preparation and interactive curation. OpenAI Codex (including GPT-6.1 Sol) assisted manuscript revision, reference checking, and code and document editing. The evidence-curation and review procedures are described above. The authors retain responsibility for the scientific content.

## Data availability

No new primary human-participant data were generated in this study. The quantitative evidence used for parameterization and whole-model calibration was obtained from published studies. Machine-readable evidence records—including source identifiers and locations, extracted values, analysis cohorts, transformations, model mappings, and review annotations—are available in the `corpus/` directory of the `pdac-paper` repository. The complete evidence, submodel-prior, and posterior-learning inventories are reproduced in Supplementary Tables S2–S4. Generated posterior summaries, full-QSP treatment numerical records, the record of full-QSP simulation inputs and settings, and the external-assessment statistics are distributed with the versioned manuscript source.

## Code availability

The PDAC QSP model and simulation code are available in `qspio-pdac`. The calibration dataset, prior construction, simulation preparation and output processing, manuscript sources, and figure and table generation code are available in `pdac-paper`. The submodel-fitting software is available in `qsp-submodel`, and the Bayes-VPop inference software is maintained in `bayes-vpop`, with methods-paper analyses in `bayes-vpop-paper`. The generated analysis record stores the source revisions and file checksums identifying the exact analysis inputs used for every reported posterior result.

## Acknowledgments

This work was supported by the Lustgarten Foundation and in part by National Institutes of Health grant R21CA299548 and National Science Foundation grant 2527296. A.D. reports funding from the National Cancer Institute (U24CA284156) and Break Through Cancer. The authors thank Nathaniel Wolff for his constructive comments.

## Author contributions

J.E. designed and performed the research, analyzed the data, and wrote the manuscript. C.C. contributed to methodology and revised and edited the manuscript. S.D. conducted literature review and parameter curation and contributed to initial model development and evaluation. E.S.C. provided medical oncology perspective and contributed feedback and revisions to the manuscript. E.M.J. provided clinical trial data, helped formulate the scientific questions, acquired funding, and reviewed the manuscript. A.D. provided supervision and reviewed and edited the manuscript. A.S.P. designed the research, provided supervision, and wrote the manuscript. All authors reviewed and approved the final manuscript.

## Competing interests

A.S.P. receives research funding from Merck and Pfizer in QSP modeling, consults for Johnson & Johnson/Innovative Medicine, and is a founder of and holds equity in OptaNova Pharma and Terebra Therapeutics, outside the work described here. This arrangement has been reviewed and approved by the Johns Hopkins University in accordance with its conflict-of-interest policies.

E.S.C. receives consulting fees from Boston Scientific, Parabilis, Roche, and Tatum Biosciences; travel support from NextCure; and has research collaborations with Affirmed GMBH, Parabilis, Haystack, Incyte, NextCure, Pfizer, and Regeneron.

E.M.J. serves as Chief Medical Advisor for the Lustgarten Foundation, is a co-founder of Abmeta Therapeutics and Adventris, and serves on the Scientific Advisory Boards of Mestag Therapeutics, Surge Therapeutics, Break Through Cancer Foundation, HDT Bio, Neuvogen, Candel Therapeutics, Sanofi, NeoTX, Moderna, and AstraZeneca. E.M.J. reports industry grants from Genentech and Agenus. E.M.J. is a founder of, holds equity in, and serves as a consultant to Adventris Pharmaceuticals. Further, Adventris Pharmaceuticals has licensed a technology described in this study from the Johns Hopkins University; as a result of that agreement, E.M.J. and the University are entitled to royalty distributions related to technology described in the study discussed in this publication. This arrangement has been reviewed and approved by the Johns Hopkins University in accordance with its conflict-of-interest policies. Outside the submitted work, E.M.J. reports personal fees from Abmeta, Adventris, HDT Bio, Surge, NeoTX, Neuvogen, Candel, Moderna, and AstraZeneca; grants from Lustgarten, Genentech, and Break Through Cancer; and other support from Mestag and Agenus.

J.E. is employed by Vylor, an agricultural seed and genetics company. This employment is unrelated to the work reported here. J.E. declares no other competing interests.

C.C. and S.D. declare no competing interests.

