## Supplement for "Quantitative systems pharmacology modeling of stromal–immune interactions and immunotherapy response in pancreatic cancer"


Detailed equations and computational procedures are followed by the complete evidence and prior inventories. The machine-readable, source-annotated records underlying Supplementary Table S2 are available in the `pdac-paper` GitHub repository.

Reading guide. The supplement follows the path from model mechanisms to evidence, inference, and supporting results.

- Model equations and treatments: Sections S1.1–S1.12.
- Clinical measurements and parameter priors: Sections S1.13–S1.15.
- Population calibration and posterior analysis: Sections S1.16–S1.24.
- Evidence and parameter inventories: Tables S2–S4. Supporting summaries and checks: Tables S5–S15.

#### S1 Detailed mathematical and computational methods

Tables S3 and S4 list equation symbols alongside model parameter identifiers to connect the equations to their numerical summaries.

##### S1.1 Cumulative QSP framework and PDAC scope

We developed the pancreatic ductal adenocarcinoma (PDAC) model as a cumulative extension of the QSPIO immuno-oncology platform. The inherited systemic model is based principally on the ordinary differential equation (ODE) model used by Wang et al. (2022) to represent tumor-associated macrophage dynamics in triple-negative breast cancer and the systemic component of the spatial QSP model used by Zhang et al. (2026) for hepatocellular carcinoma (HCC). The inherited framework accounts for tumor growth and antigen release, antigen processing and presentation, T-cell priming and trafficking, immune-mediated tumor-cell killing, regulatory and myeloid immune populations, immune-checkpoint binding, and monoclonal-antibody pharmacokinetics. We refer readers to those studies and their supplementary material for the complete mathematical formulation of mechanisms retained without substantive change.

The HCC study also established the immediate fibroblast and extracellular matrix (ECM) modeling precedent: TGF-$\beta$-dependent stellate-cell activation, CAF production of ECM, and an

ECM-dependent barrier to immune-cell movement. For PDAC, that stromal layer was substantially rebuilt rather than transferred by parameter substitution. The PDAC formulation resolves quiescent pancreatic stellate cells and three CAF phenotypes, introduces phenotype-specific cytokine and collagen functions, and couples collagen content to pore size, stiffness, immune access, T-cell exhaustion, and tumor carrying capacity. We therefore report the complete PDAC stromal formulation below while citing the HCC study for its conceptual and modeling precedent.

The present study uses the non-spatial, whole-body ODE component of this model lineage; it does not include the agent-based spatial component of the HCC spatial QSP model. The physiological system comprises central, peripheral, tumor, and tumor-draining lymph-node compartments. An intradermal compartment was added to represent the GVAX injection site. Mechanistic microcompartments represent antigen processing and immune-cell synapses but do not encode tissue-scale spatial organization. The assembled PDAC implementation contains 143 dynamic species and 267 reactions across 11 physiological and mechanistic compartments. Figure S1 shows the complete compartmental interaction map and treatment routes.

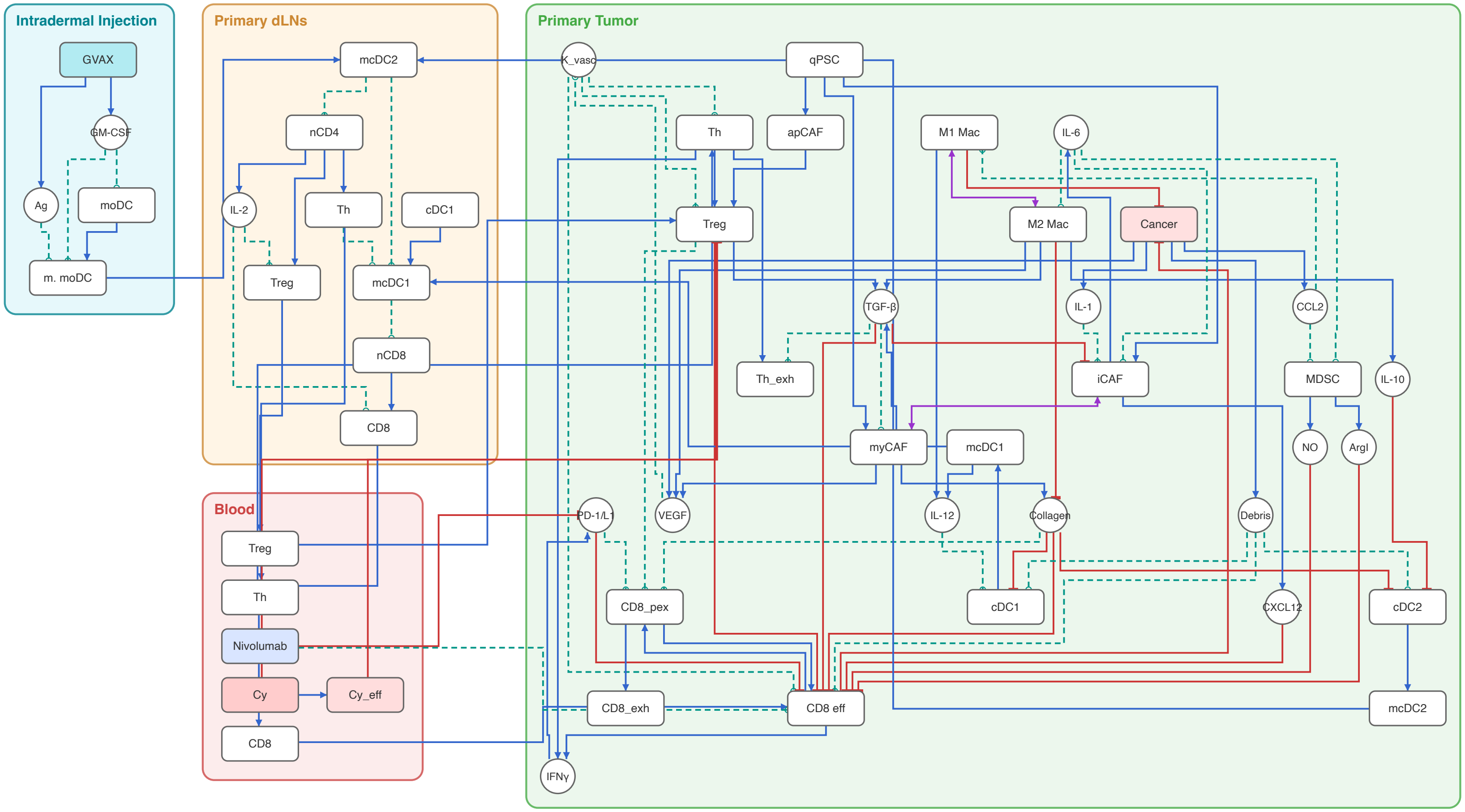


Figure S1: Detailed compartmental interaction map of the cumulative PDAC QSP model. The schematic resolves the intradermal GVAX injection site, primary draining lymph nodes (dLNs), blood, and primary tumor. Rectangles denote cell populations, cellular states, or administered agents, whereas circles denote soluble mediators or aggregate capacities. Blue solid arrows denote production, differentiation, migration, or transport. Red tee-ended links denote inhibition, teal dashed links denote modulation or gating, and purple bidirectional links denote reversible phenotypic transitions. Pharmacokinetic detail is omitted for clarity. The diagram emphasizes the PDAC-relevant cellular and signaling network.

#### S1.2 Pancreatic stellate-cell and CAF subtype dynamics

The PDAC stromal extension resolves quiescent pancreatic stellate cells (qPSCs) and inflammatory, myofibroblastic, and antigen-presenting cancer-associated fibroblasts (iCAFs, myCAFs, and apCAFs, respectively) (Öhlund et al., 2017; Elyada et al., 2019; Biffi et al., 2019). Let $Q$, $I$, $M$, and $A$ denote their tumor-compartment cell counts; $C$ the total viable cancer cell count; and $V_T$ the tumor volume. We write the tumor concentrations of TGF-$\beta$, IL-1, and IL-6 as $T$, $L_1$, and $L_6$. TGF-$\beta$ drives the myCAF program, whereas tumor-derived IL-1 drives the iCAF program and IL-6 provides positive feedback. These signals are represented by

$$H_T = \frac{T}{K_{T,\mathrm{CAF}} + T}, \tag{S1}$$

$$R_1 = \frac{L_1}{K_1 \left[ 1 + E_{1R} \dfrac{T}{K_{T,1R} + T} \right]}, \tag{S2}$$

$$H_1 = \frac{R_1^{n_1}}{1 + R_1^{n_1}}, \qquad H_6 = \frac{L_6}{K_{6,I} + L_6}, \tag{S3}$$

$$B_I = H_1 \left( 1 + f_{6,I} H_6 \right). \tag{S4}$$

Thus, TGF-$\beta$ raises the myCAF drive directly and antagonizes the iCAF drive by increasing the effective IL-1 half-maximal concentration. The finite shift $E_{1R}$ prevents TGF-$\beta$ from abolishing IL-1 signaling completely.

As tumor volume expands, resident qPSCs are encountered at flux

$$J_{\mathrm{enc}} = k_{\mathrm{enc}} V_T \left( \frac{\rho_{Q,0} - Q/V_T}{\rho_{Q,0}} \right). \tag{S5}$$

The phenotype-transition fluxes are

$$J_{Q \to I} = k_{QI} Q B_I, \qquad J_{Q \to M} = k_{QM} Q H_T, \qquad J_{Q \to A} = k_{QA} Q, \tag{S6}$$

$$J_{I \to M} = k_{IM} I H_T, \qquad J_{M \to I} = k_{MI} M B_I. \tag{S7}$$

The three activated phenotypes proliferate under subtype-specific partitions of a shared stromal capacity. Using a stick-breaking parameterization,

$$s_A = f_A, \qquad s_I = (1 - f_A) f_I,$$

$$s_M = (1 - f_A)(1 - f_I), \qquad s_A + s_I + s_M = 1, \tag{S8}$$

$$K_F = f_{F,\max} C + K_{E,F} H_{\mathrm{stiff},F}, \tag{S9}$$

$$J_{\mathrm{pro},X} = k_{\mathrm{pro},X} X \left( 1 - \frac{X}{s_X K_F + \varepsilon_c} \right), \quad X \in \{I, M, A\}, \tag{S10}$$

where $H_{\mathrm{stiff},F}$ is the stiffness-dependent fibroblast-maintenance signal defined in Eq. (S27), and $\varepsilon_c$ is the one-cell regularizer used in the implementation. The stiffness term permits activated CAFs to persist in a fibrotic niche even when the cancer-cell contribution to $K_F$ is small.

Clearance associated with tumor eradication is controlled by

$$G_C = \frac{K_{C,\mathrm{clr}}}{C^2 + K_{C,\mathrm{clr}}}. \tag{S11}$$

For qPSCs the corresponding flux is $k_{\mathrm{clr}}QG_C$. For each activated phenotype it is $k_{\mathrm{clr}}XG_C(1 - H_{\mathrm{stiff},F})$, allowing a stiff matrix to oppose clearance. Including constitutive death, the four state balances are

$$\frac{\mathrm{d}Q}{\mathrm{d}t} = J_{\mathrm{enc}} - J_{Q\to I} - J_{Q\to M} - J_{Q\to A} - k_{\mathrm{clr}}QG_C - k_{d,Q}Q, \tag{S12}$$

$$\frac{\mathrm{d}I}{\mathrm{d}t} = J_{Q\to I} + J_{M\to I} - J_{I\to M} + J_{\mathrm{pro},I} - k_{\mathrm{clr}}IG_C(1 - H_{\mathrm{stiff},F}) - k_{d,I}I, \tag{S13}$$

$$\frac{\mathrm{d}M}{\mathrm{d}t} = J_{Q\to M} + J_{I\to M} - J_{M\to I} + J_{\mathrm{pro},M} - k_{\mathrm{clr}}MG_C(1 - H_{\mathrm{stiff},F}) - k_{d,M}M, \tag{S14}$$

$$\frac{\mathrm{d}A}{\mathrm{d}t} = J_{Q\to A} + J_{\mathrm{pro},A} - k_{\mathrm{clr}}AG_C(1 - H_{\mathrm{stiff},F}) - k_{d,A}A. \tag{S15}$$

##### S1.3 Collagen dynamics and ECM mechanics

The model represents the extracellular matrix component through collagen rather than resolving its full molecular composition. Let $L$ denote tumor collagen mass and $\rho_L$ its material density. The tumor volume is the sum of a minimum volume, cellular volumes corrected by the tumor cellular-volume fraction $f_{\mathrm{cell}}$, and collagen volume:

$$V_{\mathrm{cell}} = (C_x + C)v_C + (X + P + Z + T_{\mathrm{tot}})v_T + N_M v_M + Qv_Q + Iv_I + Mv_{M,F} + Av_A, \tag{S16}$$

$$V_T = V_{T,\mathrm{min}} + \frac{V_{\mathrm{cell}}}{f_{\mathrm{cell}}} + \frac{L}{\rho_L}, \tag{S17}$$

$$\phi_L = \frac{L/\rho_L}{L/\rho_L + V_{T,\mathrm{min}} + V_{\mathrm{cell}}/f_{\mathrm{cell}}}. \tag{S18}$$

Here $C_x$ denotes nonviable cancer cells. $X$ and $P$ are terminally and progenitor-exhausted CD8 T cells; $Z$ is exhausted helper T cells; $T_{\mathrm{tot}}$ is the remaining tumor T-cell count; and $N_M$ is the total macrophage count. Collagen does not multiply the cellular term by an additional packing factor; this avoids a circular dependence between $V_T$ and $\phi_L$.

Only myCAFs produce collagen in the retained model. Production contains a basal component, a TGF-$\beta$-responsive component, and a physical packing ceiling:

$$H_{T,L} = \frac{T}{K_{T,L} + T}, \tag{S19}$$

$$J_{L,+} = k_{L,M}M\left(1 - \frac{\phi_L}{\phi_{L,\mathrm{max}}}\right)\left[f_{L,0} + (1 - f_{L,0})H_{T,L}\right]. \tag{S20}$$

Collagen loss combines constitutive turnover with M2-like macrophage-mediated turnover (Madsen et al., 2013; LaRue et al., 2022). Because cross-linked collagen is less susceptible to macrophage degradation, the susceptible fraction and degradation flux are

$$f_{\text{nas}} = \frac{\phi_{\text{cross},50}}{\phi_{\text{cross},50} + \phi_L}, \tag{S21}$$

$$J_{L,-} = \left( k_{L,0} + k_{L,M2} \frac{N_{M2}}{V_T} f_{\text{nas}} \right) L, \tag{S22}$$

$$\frac{\mathrm{d}L}{\mathrm{d}t} = J_{L,+} - J_{L,-}. \tag{S23}$$

Collagen fraction determines both inter-fiber pore size and matrix stiffness. The implemented relationships are

$$d_{\text{pore}} = d_{\text{ref}} \left( \frac{\phi_{\text{ref}}}{\phi_L + 10^{-6}} \right)^{1/2}, \tag{S24}$$

$$H_{\text{pore},T} = \frac{1}{1 + (d_{\text{pore}}/d_T)^{n_{\text{pore}}}}, \qquad H_{\text{pore},APC} = \frac{1}{1 + (d_{\text{pore}}/d_{APC})^{n_{\text{pore}}}}, \tag{S25}$$

$$\mathcal{E} = E_{\text{ref}} \left( \frac{\phi_L}{\phi_{\text{ref}}} \right)^{n_E}, \tag{S26}$$

$$H_{\text{stiff},8} = \frac{\mathcal{E}^{n_{E,T}}}{E_{50,T}^{n_{E,T}} + \mathcal{E}^{n_{E,T}}}, \qquad H_{\text{stiff},F} = \frac{\mathcal{E}^{n_{E,F}}}{E_{50,F}^{n_{E,F}} + \mathcal{E}^{n_{E,F}}}. \tag{S27}$$

The pore gates represent physical exclusion of T cells and antigen-presenting cells (Wolf et al., 2013); $H_{\text{stiff},8}$ supplies the matrix-driven CD8 exhaustion signal, whereas $H_{\text{stiff},F}$ sustains the CAF niche (Kuczek et al., 2019; Calvo et al., 2013).

The inherited tumor-growth model uses a dynamic cancer-cell carrying capacity. For PDAC this capacity was replaced by a vascular-plus-stromal support term attenuated by collagen:

$$C_{\max} = \left[ C_0 + K_{\text{vas}} + k_S \left( w_M M + w_I I + w_A A \right) \right] \left( 1 - \frac{\phi_L}{\phi_L + \phi_{L,50}^C} \right). \tag{S28}$$

Thus myCAFs, iCAFs, and apCAFs may contribute differently to structural tumor support, while high collagen fraction reduces the realizable cancer-cell capacity.

#### S1.4 CAF-derived soluble mediators and immune coupling

The stromal module adds IL-1, IL-6, and CXCL12 balances. Let $S$ denote tumor CXCL12 concentration. Because these species are represented as concentrations in a time-varying tumor volume, their amount balances are

$$\frac{\mathrm{d}(V_T L_1)}{\mathrm{d}t} = k_{1,C} C - k_{d,1} V_T L_1, \tag{S29}$$

$$\frac{\mathrm{d}(V_T L_6)}{\mathrm{d}t} = k_{6,I} I - k_{d,6} V_T L_6, \tag{S30}$$

$$\frac{\mathrm{d}(V_T S)}{\mathrm{d}t} = k_{S,I} I + k_{S,C} C - k_{d,S} V_T S. \tag{S31}$$

The retained IL-6 source is an effective iCAF-scaled source: cancer- and macrophage-derived IL-6 are acknowledged biologically but are not assigned separately because the available bulk IL-6 evidence does not identify their individual contributions. CXCL12 suppresses CD8 entry into the tumor region through

$$H_{S,T} = \frac{S}{K_{S,T} + S}, \qquad J_{C \to T}^{CD8} = q_{T,\mathrm{in}} V_T N_C^{CD8} \frac{C^2}{C^2 + K_{C,\mathrm{rec}}} (1 - H_{S,T}) H_{\mathrm{vas}}, \tag{S32}$$

where $H_{\mathrm{vas}}$ is the PDAC vascular-access gate defined with the tumor-growth equations. This representation is motivated by the CXCL12-mediated immune-exclusion axis in PDAC (Feig et al., 2013). The pore gate is not included in Eq. (S32): tumor CD8 measurements include stromal CD8 cells, so $H_{\mathrm{pore},T}$ instead reduces access to cancer nests in the effective killing term, defined below with the CD8 module.

IL-6 couples the stromal module to myeloid recruitment and polarization through

$$H_{6,MDSC} = \frac{L_6}{K_{6,MDSC} + L_6}, \qquad H_{6,M2} = \frac{L_6}{K_{6,M2} + L_6}. \tag{S33}$$

The complete MDSC and macrophage fluxes containing these factors are given with the corresponding myeloid equations. In addition, myCAFs add the following source fluxes to the inherited TGF-$\beta$ and angiogenic-factor balances:

$$J_{T,+}^{M} = f_{T,\mathrm{act}} k_{T,F} M, \qquad J_{\mathrm{vas},+}^{M} = k_{\mathrm{vas},F} M. \tag{S34}$$

Finally, apCAFs add an antigen-dependent route from conventional helper T cells to regulatory T cells. With $P_1$ denoting local tumor antigen and $F = I + M + A$, the existing TGF-$\beta$/arginase conversion flux is augmented to

$$H_{P,A} = \frac{P_1}{P_1 + K_{P,A}}, \tag{S35}$$

$$J_{Th \to Treg} = k_{Th,Treg} N_{Th} H_{T,Th \to Treg} \left(1 + E_{\mathrm{Arg}} H_{\mathrm{Arg},R}\right) + k_{A,Treg} N_{Th} \frac{A}{F + \varepsilon_c} H_{P,A}. \tag{S36}$$

The apCAF fraction represents encounter opportunity without adding a second absolute-cell-count saturation parameter, and antigen acts as a presentation gate rather than being consumed by this effective conversion flux.

#### S1.5 Subtype-resolved dendritic-cell dynamics and antigen-presentation routing

The cDC1/cDC2 formulation is an enhancement of the lumped APC/mature-APC (mAPC) module inherited from the earlier QSP models. The inherited module represented APC recruitment, maturation, migration from tumor to tumor-draining lymph node, turnover, antigen uptake, and T-cell priming using a single APC phenotype. We retained that compartmental structure but resolved the immature and mature populations into conventional dendritic-cell type 1 (cDC1) and type 2 (cDC2) states. This distinction separates the cDC1 cross-presentation route to CD8 T cells from the cDC2 MHC-II route to CD4 T cells, consistent with their established functional specialization (Wculek et al., 2020). Tumor recruitment targets for the two populations were independently calibrated because subtype-resolved measurements in human PDAC do not support a fixed cDC1:cDC2 ratio (Plesca et al., 2022).

Let $D_{x,r}$ and $D_{x,r}^{*}$ denote immature and mature dendritic-cell counts, respectively, for subtype $x \in \{1, 2\}$ in region $r \in \{T, LN\}$. The tumor maturation signal combines a damage-associated molecular pattern represented by HMGB1 release, IL-12 amplification, and inhibition by IL-10 and TGF-$\beta$:

$$H_D = \frac{R_{\text{death}}}{R_{\text{death}} + K_D}, \qquad H_{12} = \frac{L_{12}}{L_{12} + K_{12}}, \tag{S37}$$

$$H_{10}^{DC} = \frac{L_{10}}{L_{10} + K_{10}^{DC}}, \qquad H_T^{DC} = \frac{T}{T + K_T^{DC}}, \tag{S38}$$

$$\Phi_{\text{mat}} = [1 - (1 - H_D)(1 - H_{12})]\,(1 - H_{10}^{DC})(1 - H_T^{DC}). \tag{S39}$$

Here $R_{\text{death}}$ is the total cancer-cell death flux and therefore a proxy for HMGB1 release; $L_{12}$, $L_{10}$, and $T$ are tumor IL-12, IL-10, and TGF-$\beta$ concentrations. The bracketed term implements OR logic between damage-mediated maturation and IL-12-mediated amplification, while IL-10 and TGF-$\beta$ independently suppress the resulting maturation drive.

The subtype-specific fluxes are

$$J_{\text{rec},x} = k_D \bar{d}_{x,T} V_T (1 - H_{\text{pore},APC}), \tag{S40}$$

$$J_{\text{mat},x} = k_{\text{mat},x} D_{x,T} \Phi_{\text{mat}}, \tag{S41}$$

$$J_{\text{mig},x} = k_{\text{mig}} D_{x,T}^{*} (1 - H_{\text{pore},APC}), \tag{S42}$$

where $\bar{d}_{x,T}$ is the tumor recruitment-target density. Collagen-dependent physical exclusion therefore reduces both recruitment to the tumor and migration of mature cells out of the tumor, using the APC pore gate in Eq. (S25). Before addition of treatment-specific sources, the four balances for each subtype are

$$\frac{\mathrm{d}D_{x,T}}{\mathrm{d}t} = J_{\text{rec},x} - J_{\text{mat},x} - k_D D_{x,T}, \tag{S43}$$

$$\frac{\mathrm{d}D_{x,T}^{*}}{\mathrm{d}t} = J_{\text{mat},x} - J_{\text{mig},x} - k_{D^*} D_{x,T}^{*}, \tag{S44}$$

$$\frac{\mathrm{d}D_{x,LN}}{\mathrm{d}t} = k_D \bar{d}_{x,LN} V_{LN} - k_D D_{x,LN}, \tag{S45}$$

$$\frac{\mathrm{d}D_{x,LN}^{*}}{\mathrm{d}t} = J_{\text{mig},x} - k_{D^*} D_{x,LN}^{*}. \tag{S46}$$

The mature-cell death term in Eq. (S44) is distinct from migration; it prevents indefinite accumulation when dense ECM reduces the migratory sink. To preserve the interfaces of the inherited mAPC model, downstream mechanisms that do not require subtype identity use the aggregate assignments

$$D_T = \sum_{x=1}^{2} D_{x,T}, \qquad D_T^{*} = \sum_{x=1}^{2} D_{x,T}^{*}, \qquad D_{LN}^{*} = \sum_{x=1}^{2} D_{x,LN}^{*}. \tag{S47}$$

For example, inherited tumor-antigen uptake depends on $D_T$, whereas the IL-12 source formerly assigned to lumped mAPCs is restricted in the enhanced model to mature cDC1:

$$J_{12,+}^{DC} = k_{12,D} D_{1,T}^{*}. \tag{S48}$$

Subtype identity is retained for lymph-node priming. Let $P_e$ be the internalized endosomal tumor-antigen concentration. CD8 priming uses the inherited MHC-I cross-presentation gate $H_{P_1}^{I}$, whereas the new cDC2 route uses a separate quasi-steady-state MHC-II gate:

$$H_{P_1}^{II} = \frac{P_e}{P_e + K_{P_1}^{II}}. \tag{S49}$$

CD4 helper cells license cDC1-mediated CD8 priming through a bounded CD40L-help factor with a nonzero innate-licensing floor (Schoenberger et al., 1998):

$$H_{\text{help}} = f_{\text{ind}} + (1 - f_{\text{ind}}) \frac{N_{Th,LN}}{N_{Th,LN} + K_{Th,\text{help}}}. \tag{S50}$$

The cDC1-to-CD8 and cDC2-to-helper commitment fluxes are then

$$J_8 = k_{T,D} D_{1,LN}^{*} H_{P_1}^{I} N_{n8,LN} H_{\text{help}}, \tag{S51}$$

$$J_4 = k_{T,D} D_{2,LN}^{*} H_{P_1}^{II} N_{n4,LN}. \tag{S52}$$

Each flux is removed from its corresponding naive pool. The activated CD8 and conventional helper pools receive $n_8 J_8$ and $n_4 J_4$, respectively, where $n_8$ and $n_4$ are the numbers of antigen-reactive clones represented by one naive-cell commitment event. Subsequent proliferative expansion remains the inherited division-cascade formulation, with the PDAC-specific cytokine niche and helper-licensing modifications specified below.

The cDC2 branch also controls regulatory-T-cell commitment. Competition between the cDC2 interaction capacity and the shared naive-CD4 pool is represented by

$$H_{D,Treg} = \frac{n_{\text{site}} D_{2,LN}^{*}}{n_{\text{site}} D_{2,LN}^{*} + n_4 N_{n4,LN} + \varepsilon_c}. \tag{S53}$$

With $f_{nTreg}$ the naturally occurring Treg fraction and $H_{P_0}$ the inherited self-antigen gate, the induced and natural commitment fluxes are

$$J_{iTreg} = (1 - f_{nTreg}) k_{Treg} H_{D,Treg} H_{P_0} N_{n4,LN}, \tag{S54}$$

$$J_{nTreg} = f_{nTreg} k_{Treg} H_{D,Treg} N_{n4,LN}. \tag{S55}$$

Their sum is removed from the naive-CD4 pool and $n_4(J_{iTreg} + J_{nTreg})$ enters the activated-Treg pool. Thus the enhanced module preserves the shared naive-CD4 competition of the inherited model while assigning both regulatory and conventional CD4 presentation specifically to cDC2. GVAX adds treatment-dependent dendritic-cell trafficking and antigen handoff to these baseline balances; those additive fluxes are defined with the vaccine module below.

#### S1.6 T-cell expansion, tumor entry, and local homeostasis

The inherited model tracks naive, activated, and mature CD8, conventional CD4 helper, and regulatory T cells across the central, peripheral, lymph-node, and tumor compartments. We retained those systemic trafficking balances but modified the lymph-node expansion niche and tumor-local homeostasis. Let $A_8$, $A_4$, and $R_{LN}$ denote activated CD8 cells, activated helper cells, and mature Tregs in the draining lymph node. The local IL-2 supply and demand are

$$S_2 = w_{2,4} A_4 + A_8, \qquad D_2 = A_8 + \kappa_{2,R} R_{LN}. \tag{S56}$$

Assuming rapid equilibration of IL-2 within a priming microvolume $V_2$, its quasi-steady-state concentration is

$$I_{2,\text{niche}} = \frac{k_{2,\text{sec}} S_2}{(k_{2,\text{cons}}/K_{I2}) D_2 + k_{2,\text{deg}} V_2}. \tag{S57}$$

Thus activated helper and CD8 cells supply IL-2, whereas activated CD8 cells and CD25-high Tregs compete for it. This replaces a well-mixed lymph-node IL-2 pool with a local diffusion–consumption niche (Busse et al., 2010; Oyler-Yaniv et al., 2017). The division destiny integrates TCR, costimulatory, and cytokine inputs additively (Marchingo et al., 2014). Defining

$$H_{\text{div}} = \frac{N_{Th,LN}}{N_{Th,LN} + K_{Th,\text{div}}}, \tag{S58}$$

the numbers of divisions assigned to activated CD8 and helper cells are

$$N_8 = N_{\text{base}} + N_{\text{costim}} H_{CD28} H_{\text{div}} + N_{IL2,8} \frac{I_{2,\text{niche}}}{K_{I2} + I_{2,\text{niche}}}, \tag{S59}$$

$$N_4 = N_{\text{base}} + N_{\text{costim}} H_{CD28} + N_{IL2,4} \frac{I_{2,\text{niche}}}{K_{I2} + I_{2,\text{niche}}}. \tag{S60}$$

CD4 help therefore licenses the costimulatory contribution to CD8 division but does not multiply either the basal or IL-2 contribution. The division cascade removes activated cells and produces mature cells at

$$J_{8,\text{exp}} = \frac{k_{8,\text{pro}}}{N_8} 2^{N_8} A_8, \qquad J_{4,\text{exp}} = \frac{k_{4,\text{pro}}}{N_4} 2^{N_4} A_4. \tag{S61}$$

For the tumor equations, let $E$, $H$, and $R$ denote live CD8, conventional helper, and regulatory T-cell counts, respectively; $E_C$, $H_C$, and $R_C$ denote their central-compartment counts; and $C$ denote total viable cancer cells. Vascular density controls access through

$$r_{\text{vas}} = \frac{K_{\text{vas}}/V_T}{K_{50,\text{vas}}}, \qquad H_{\text{vas}} = \frac{r_{\text{vas}}^{n_{\text{vas}}}}{1 + r_{\text{vas}}^{n_{\text{vas}}}}. \tag{S62}$$

The tumor-entry fluxes are

$$J_{E,\text{in}} = q_{8,T} V_T E_C \frac{C^2}{C^2 + K_{C2}} (1 - H_{S,T}) H_{\text{vas}}, \tag{S63}$$

$$J_{H,\text{in}} = q_{4,T} V_T H_C \frac{C^2}{C^2 + K_{C2}} (1 - H_{S,T}) H_{\text{vas}}, \tag{S64}$$

$$J_{R,\text{in}} = q_{R,T} V_T R_C \frac{C^2}{C^2 + K_{C2}} H_{\text{vas}}. \tag{S65}$$

Here $H_{S,T}$ is the CXCL12 exclusion gate in Eq. (S32); Treg entry is not CXCL12-gated in the current model. The collagen pore gate is deliberately absent because tumor T-cell measurements include stromal cells. It acts later on contact with cancer nests.

Tumor-local renewal is saturating rather than logistic, so these reactions remain nonnegative above their density scales. The renewal, death, and helper seeding fluxes are

$$J_{E,+}^{0} = k_{8,T}E\left(1+\frac{E}{\rho_{8,50}V_T+\varepsilon_c}\right)^{-1}, \qquad J_{E,-}^{0} = k_{8,d}E\left(1+\frac{E}{\rho_{8,c}V_T+\varepsilon_c}\right), \tag{S66}$$

$$J_{H,+}^{0} = k_{4,T}H\left(1+\frac{H}{\rho_{4,50}V_T+\varepsilon_c}\right)^{-1}, \qquad J_{H,-}^{0} = k_{4,d}H, \tag{S67}$$

$$J_{H,\text{seed}} = k_{H,\text{seed}}V_T\frac{C^2}{C^2+K_{C2}}, \tag{S68}$$

$$J_{R,+}^{0} = k_{R,T}R\left(1+\frac{R}{\rho_{R,50}V_T+\varepsilon_c}\right)^{-1}, \qquad J_{R,-}^{0} = k_{R,d}R. \tag{S69}$$

The CD8 death flux includes a density-dependent crowding term that bounds the high-density branch. Helper seeding prevents an artificial zero-cell absorbing state while switching off after tumor clearance. The Treg renewal flux in Eq. (S69) is subsequently multiplied by the cyclophosphamide gate defined in Eq. (S139).

#### S1.7 Progenitor and terminal T-cell exhaustion

The PDAC model resolves functional tumor CD8 cells ($E$), progenitor-exhausted cells ($P$), and terminally exhausted cells ($X$). The progenitor reservoir has the available-niche factor

$$G_P = 1-\frac{P}{\rho_{P,\max}V_T+\varepsilon_c}. \tag{S70}$$

Four routes send live CD8 cells into this reservoir: PD-L1-independent chronic antigen exposure, IL-10-dependent Treg suppression, PD-1/PD-L1-dependent cancer contact, and collagen stiffness. Their fluxes are

$$J_{P,\text{Ag}} = k_{8,\text{Ag}}E\frac{C}{C+K_{C,\text{exh}}+\varepsilon_c}(1-H_{PD1})G_P, \tag{S71}$$

$$J_{P,R} = k_{R,8}E\frac{R}{E+R+\varepsilon_c}H_{10,R}G_P, \tag{S72}$$

$$J_{P,PD1} = k_{C,8}E\frac{C}{C+E+\varepsilon_c}H_{PD1}G_P, \tag{S73}$$

$$J_{P,\text{ECM}} = k_{S,8}EH_{\text{stiff},8}G_P. \tag{S74}$$

Here $H_{10,R} = L_{10}/(L_{10}+K_{10,R})$ is the IL-10 gate on the Treg-specific route. The two antigen-driven terms partition the same chronic stimulus by $H_{PD1}$ and $1-H_{PD1}$ rather than adding two full-strength routes. When antigen is cleared, residual functional CD8 cells instead enter the terminal pool directly through

$$J_{X,\text{clear}} = k_{\text{clear}}E\frac{K_{C2}}{C^2+K_{C2}}. \tag{S75}$$

Progenitor cells differentiate, die, or return to the functional pool. Only this progenitor compartment, not the terminal compartment, is reinvigorated by anti-PD-1, consistent with stem-like T-cell niches and differential checkpoint responsiveness (Miller et al., 2019; Jansen et al., 2019; Siddiqui et al., 2019). With $\phi_{aPD1}$ denoting inherited anti-PD-1 occupancy, the balances are

$$\frac{\mathrm{d}P}{\mathrm{d}t} = J_{P,\mathrm{Ag}} + J_{P,R} + J_{P,PD1} + J_{P,\mathrm{ECM}} - \left(k_{P,X} + k_{P,d} + k_{P,E} + k_{\mathrm{reinv}}\phi_{aPD1}\right) P, \tag{S76}$$

$$\frac{\mathrm{d}X}{\mathrm{d}t} = k_{P,X}P + J_{X,\mathrm{clear}} - k_{X,d}X, \tag{S77}$$

$$\frac{\mathrm{d}E}{\mathrm{d}t} = J_{E,\mathrm{in}} + J_{E,+}^{0} - J_{E,-}^{0} - J_{P,\mathrm{Ag}} - J_{P,R} - J_{P,PD1} - J_{P,\mathrm{ECM}} - J_{X,\mathrm{clear}} + \left(k_{P,E} + k_{\mathrm{reinv}}\phi_{aPD1}\right) P. \tag{S78}$$

Treatment-specific tumor-local proliferation adds to Eq. (S78) as defined for GVAX below.

Conventional helper cells use a separate reversible exhausted state $Z$ with $G_Z = 1 - Z/(\rho_{Z,\max}V_T + \varepsilon_c)$. Chronic antigen, TGF-$\beta$, and antigen-clearance fluxes are

$$H_{T,4} = \frac{T}{T + K_{T,4}}, \tag{S79}$$

$$J_{Z,\mathrm{Ag}} = k_{4,\mathrm{Ag}}H\frac{C}{C + K_{C,\mathrm{exh}} + \varepsilon_c}G_Z, \tag{S80}$$

$$J_{Z,T} = k_{T,4}HH_{T,4}G_Z, \tag{S81}$$

$$J_{Z,\mathrm{clear}} = k_{\mathrm{clear}}H\frac{K_{C2}}{C^2 + K_{C2}}G_Z. \tag{S82}$$

The helper balances are therefore

$$\frac{\mathrm{d}Z}{\mathrm{d}t} = J_{Z,\mathrm{Ag}} + J_{Z,T} + J_{Z,\mathrm{clear}} - k_{Z,H}Z, \tag{S83}$$

$$\frac{\mathrm{d}H}{\mathrm{d}t} = J_{H,\mathrm{in}} + J_{H,\mathrm{seed}} + J_{H,+}^{0} - J_{H,-}^{0} - J_{Th\to Treg} - J_{Z,\mathrm{Ag}} - J_{Z,T} - J_{Z,\mathrm{clear}} + k_{Z,H}Z. \tag{S84}$$

The conversion flux $J_{Th\to Treg}$ is given in Eq. (S36). This helper-reservoir formulation permits partial recovery without introducing a second anti-PD-1 reinvigoration arm.

Finally, tumor killing depends on the density of functional CD8 cells and on independent spatial and suppressive gates. Let

$$H_{T,8} = \frac{T}{T + K_{T,8}}, \qquad H_M = 1 - (1 - H_{NO})(1 - H_{\mathrm{Arg}}), \tag{S85}$$

where the myeloid NO and arginase gates are specified with the myeloid module. The effective first-order cancer-cell killing rate is

$$k_{C,8}^{\mathrm{eff}} = p_{\mathrm{kill}}v_{\mathrm{search}}\frac{E}{V_T\varepsilon_c}(1 - H_{\mathrm{pore},T})\frac{E}{E + K_{R,8}R + \varepsilon_c}(1 - H_{PD1})(1 - H_M)\left(1 - E_{\max,T}H_{T,8}\right), \tag{S86}$$

$$J_{C,-}^{8} = k_{C,8}^{\mathrm{eff}}C. \tag{S87}$$

Collagen pore exclusion therefore limits access to cancer nests rather than entry into the whole tumor region. Tregs, PD-1/PD-L1 engagement, myeloid suppression, and TGF-$\beta$ reduce function after entry; the TGF-$\beta$ term has a nonzero floor when $E_{\max,T} < 1$.

#### S1.8 Myeloid recruitment, macrophage polarization, and immune suppression

The myeloid layer retains the macrophage and myeloid-derived suppressor cell (MDSC) populations of the antecedent model (Wang et al., 2022), but revises their recruitment, polarization, mediator production, and stromal coupling for PDAC. Let $B$, $M_1$, and $M_2$ denote tumor MDSCs, M1-like macrophages, and M2-like macrophages, respectively; $L_{\mathrm{CCL2}}$ denotes the tumor CCL2 concentration. Viable cancer cells are the modeled CCL2 source, consistent with CCL2-dependent monocytic MDSC accumulation in PDAC (Huang et al., 2007; Gu et al., 2021):

$$\frac{\mathrm{d}(V_T L_{\mathrm{CCL2}})}{\mathrm{d}t} = k_{Q,C} C - k_{Q,d} V_T L_{\mathrm{CCL2}}, \tag{S88}$$

$$H_Q = \frac{L_{\mathrm{CCL2}}}{L_{\mathrm{CCL2}} + K_Q}, \qquad G_C = \frac{K_{C2}}{C^2 + K_{C2}}. \tag{S89}$$

MDSCs enter through CCL2-dependent, IL-6-amplified, vascularly accessible tumor regions. The IL-6 gate $H_{6,MDSC}$ is defined by Eq. (S33); its unit-amplitude additive form permits at most a twofold recruitment increase, consistent with the association between IL-6 and MDSC expansion in PDAC (Sharma et al., 2021). Thus,

$$J_{B,\mathrm{in}} = k_{B,\mathrm{in}} V_T H_Q (1 + H_{6,MDSC}) H_{\mathrm{vas}}, \tag{S90}$$

$$\frac{\mathrm{d}B}{\mathrm{d}t} = J_{B,\mathrm{in}} - (k_{B,d} + k_{\mathrm{clear}} G_C)\, B. \tag{S91}$$

Macrophages share the CCL2 recruitment signal but are limited by a finite intratumoral niche. New cells enter the $M_1$ state and subsequently polarize; there is no direct $M_2$ recruitment flux. Defining

$$G_M = 1 - \frac{M_1 + M_2}{\rho_{M,\mathrm{max}} V_T + \varepsilon_c}, \tag{S92}$$

$$J_{M,\mathrm{in}} = k_{M,\mathrm{in}} V_T H_Q H_{\mathrm{vas}} G_M, \tag{S93}$$

the polarization gates are

$$H_{T,M2} = \frac{T}{T + K_{T,M2}}, \qquad H_{10,M2} = \frac{L_{10}}{L_{10} + K_{10,M2}}, \tag{S94}$$

$$\Phi_{M2} = \frac{H_{T,M2} + H_{10,M2} + H_{6,M2}}{3}, \qquad J_{12} = k_{M2,\mathrm{pol}} M_1 \Phi_{M2}, \tag{S95}$$

$$H_{12} = \frac{L_{12}}{L_{12} + K_{12}}, \qquad \Phi_{M1} = 1 - (1 - H_{12}) \max(0, 1 - k_\gamma L_\gamma)\,, \tag{S96}$$

$$J_{21} = k_{M1,\mathrm{pol}} M_2 \Phi_{M1}. \tag{S97}$$

Here $L_{10}$, $L_{12}$, and $L_\gamma$ are IL-10, IL-12, and IFN-$\gamma$. The arithmetic mean in $\Phi_{M2}$ treats TGF-$\beta$, IL-10, and IL-6 as parallel M2-polarizing contexts. The linear IFN-$\gamma$ factor in $\Phi_{M1}$ approximates the fraction of macrophages lying within spatially restricted cytokine niches, rather than a conventional concentration-response curve (Centofanti et al., 2023). The macrophage balances are

$$\frac{\mathrm{d}M_1}{\mathrm{d}t} = J_{M,\mathrm{in}} - J_{12} + J_{21} - (k_{M,d} + k_{\mathrm{clear}} G_C)\, M_1, \tag{S98}$$

$$\frac{\mathrm{d}M_2}{\mathrm{d}t} = J_{12} - J_{21} - (k_{M,d} + k_{\mathrm{clear}} G_C)\, M_2. \tag{S99}$$

M1 macrophages and mature tumor cDC1s supply IL-12, whereas M2 macrophages, Tregs, and MDSCs supply IL-10 (Pan et al., 2025). Their tumor amount balances are

$$\frac{\mathrm{d}(V_T L_{12})}{\mathrm{d}t} = k_{12,D} D^*_{1,T} + k_{12,M} M_1 - k_{12,d} V_T L_{12}, \tag{S100}$$

$$\frac{\mathrm{d}(V_T L_{10})}{\mathrm{d}t} = k_{10,M} M_2 + k_{10,R} R + k_{10,B} B - k_{10,d} V_T L_{10}. \tag{S101}$$

The IL-10 concentration is shared, but each downstream mechanism has its own half-maximal scale,

$$H_{10,x} = \frac{L_{10}}{L_{10} + K_{10,x}}, \qquad x \in \{M2, DC, R, \mathrm{phag}\}, \tag{S102}$$

corresponding to macrophage polarization, cDC maturation, Treg-mediated CD8 exhaustion, and macrophage phagocytosis. M2 macrophages also add active TGF-$\beta$ and VEGF source fluxes,

$$J^{M2}_{T,+} = f_{T,\mathrm{act}} k_{T,M2} M_2, \qquad J^{M2}_{\mathrm{vas},+} = k_{\mathrm{vas},M2} M_2. \tag{S103}$$

Their effect on collagen turnover is already included in Eq. (S23).

MDSCs produce nitric oxide and, together with M2 macrophages, arginase I. Let $N$ and $A_r$ denote their respective tumor concentrations. The balances and downstream gates are

$$\frac{\mathrm{d}(V_T N)}{\mathrm{d}t} = k_{N,B} B - k_{N,d} V_T N, \tag{S104}$$

$$\frac{\mathrm{d}(V_T A_r)}{\mathrm{d}t} = k_A (B + M_2) - k_{A,d} V_T A_r, \tag{S105}$$

$$H_{NO} = \frac{N}{N + K_{NO}}, \qquad H_{\mathrm{Arg}} = \frac{A_r}{A_r + K_{\mathrm{Arg},8}}, \quad H_{\mathrm{Arg},R} = \frac{A_r}{A_r + K_{\mathrm{Arg},R}}. \tag{S106}$$

The first two gates combine through the probabilistic OR expression $H_M$ in Eq. (S85), so either mediator can suppress CD8 killing without double counting their overlap. Arginase I also amplifies the helper-to-Treg conversion in Eq. (S36) through $1 + E_{\mathrm{Arg}} H_{\mathrm{Arg},R}$. This captures arginase-associated myeloid suppression with distinct sensitivities for cytotoxic dysfunction and Treg induction (Rodriguez et al., 2009).

Finally, M1 macrophages kill cancer cells through an inherited checkpoint-regulated phagocytic synapse. The CD47–SIRP$\alpha$ and PD-L1–PD-1 binding equations are unchanged from the antecedent model and are not repeated here (Wang et al., 2022). If $H_{\mathrm{SIRP}\alpha}$ and $H_{PD1,M}$ are their fractional inhibitory occupancies, then

$$H_{\mathrm{Mac},C} = 1 - (1 - H_{\mathrm{SIRP}\alpha})(1 - H_{PD1,M}), \tag{S107}$$

$$J^{M}_{C,-} = k_{M1,\mathrm{ph}} C \frac{M_1}{M_1 + K_{M1} C + \varepsilon_c} (1 - H_{\mathrm{Mac},C})(1 - H_{10,\mathrm{phag}}). \tag{S108}$$

This cancer-death flux enters the same death accumulator used for antigen release and HMGB1-dependent cDC maturation, linking macrophage cytotoxicity to the cDC enhancement described in Section S1.5.

#### S1.9 Cross-compartment cytokine, checkpoint, and antigen-release coupling

Several cross-cutting refinements connect the otherwise modular PDAC formulation. First, the tumor TGF-$\beta$ state $T$ represents a bioactive-equivalent concentration. A single factor $f_{T,\mathrm{act}}$ therefore converts all secretion rates anchored to total TGF-$\beta$ into the modeled pool. Let $T_0$ denote the baseline total-TGF-$\beta$ set point and let $k_{T,R}$, $k_{T,F}$, and $k_{T,M2}$ denote secretion rates from Tregs, myCAFs, and M2 macrophages. Combining the cellular sources in Eqs. (S34) and (S103) gives

$$\frac{\mathrm{d}(V_T T)}{\mathrm{d}t} = k_{T,d} f_{T,\mathrm{act}} T_0 V_T + f_{T,\mathrm{act}} \left(k_{T,R} R + k_{T,F} M + k_{T,M2} M_2\right) - k_{T,d} V_T T. \tag{S109}$$

The baseline source and first-order sink are written separately so that the source is never negative. In the absence of cellular secretion, the balance relaxes to $T = f_{T,\mathrm{act}} T_0$. Context-specific half-maximal constants then allow this common bioactive pool to regulate CAF activation, collagen production, macrophage polarization, T-cell function, and helper-cell exhaustion at different sensitivities.

Second, IFN-$\gamma$ is resolved locally in tumor and tumor-draining lymph-node compartments. Let $L_{\gamma,T}$ and $L_{\gamma,LN}$ denote these concentrations, and let $E_{LN}$ and $H_{LN}$ denote mature CD8 and conventional helper cells in the lymph node. The balances are

$$\frac{\mathrm{d}(V_T L_{\gamma,T})}{\mathrm{d}t} = k_{\gamma,8} E + k_{\gamma,4} H - k_{\gamma,d} V_T L_{\gamma,T}, \tag{S110}$$

$$\frac{\mathrm{d}(V_{LN} L_{\gamma,LN})}{\mathrm{d}t} = k_{\gamma,8} E_{LN} + k_{\gamma,4} H_{LN} - k_{\gamma,d} V_{LN} L_{\gamma,LN}. \tag{S111}$$

This separation prevents tumor inflammation from directly driving checkpoint ligand expression at a lymph-node priming synapse. For a synapse in context $x \in \{C, APC\}$, the local induction gate is

$$H_{\gamma,x} = \frac{L_{\gamma,x}}{L_{\gamma,x} + K_\gamma}, \qquad L_{\gamma,C} = L_{\gamma,T}, \quad L_{\gamma,APC} = L_{\gamma,LN}. \tag{S112}$$

The mass-action PD-1, PD-L1, PD-L2, CD28, CD80, and CD86 binding reactions are inherited from the antecedent model (Wang et al., 2022). The PDAC implementation modifies the upstream ligand regulation and geometry. Let $N^0_{\ell,x}$ be the baseline number of ligand molecules per presenting cell, with $\ell \in \{1, 2\}$ denoting PD-L1 or PD-L2, and let $A_C = A_{\mathrm{cell}}$ and $A_{APC}$ be the cancer-cell and APC surface areas. The baseline density and IFN-$\gamma$-dependent ceiling are

$$\Pi^0_{\ell,x} = \frac{N^0_{\ell,x}}{A_x}, \qquad \Pi^{\max}_{\ell,x} = \Pi^0_{\ell,x} \left[1 + (r_\gamma - 1) H_{\gamma,x}\right]. \tag{S113}$$

Writing $r_{1,x} = 1$ and $r_{2,x} = N^0_{2,x}/N^0_{1,x}$, the expression and baseline-recovery fluxes added to the inherited binding balances are

$$J^x_{\ell,\mathrm{ind}} = k_{\ell,\mathrm{out}} r_{\ell,x} H_{\gamma,x} \left(1 - \frac{\Pi^{\mathrm{tot}}_{\ell,x}}{\Pi^{\max}_{\ell,x}}\right), \tag{S114}$$

$$J^x_{\ell,\mathrm{base}} = k_{\ell,\mathrm{in}} \left(\Pi^0_{\ell,x} - \Pi^{\mathrm{tot}}_{\ell,x}\right). \tag{S115}$$

Thus IFN-$\gamma$ controls both the induction rate and the attainable surface density. At zero IFN-$\gamma$, the ceiling is the baseline density; at a saturating signal it is $r_\gamma$ times baseline. APC ligand densities use $A_{APC}$ rather than the cancer-cell surface area.

Finally, all modeled cancer-death routes feed one assembly-time accumulator. For the single antigen-bearing cancer clone used here,

$$R_{\text{death}} = (k_{C,d} + k_{C,\text{therapy}})\, C + J_{C,-}^{8} + J_{C,-}^{M}, \tag{S116}$$

where the CD8 and macrophage fluxes are given by Eqs. (S87) and (S108). This same $R_{\text{death}}$ drives the HMGB1 maturation gate in Eq. (S39) and tumor-antigen release. If $P_1$ is the free tumor-antigen concentration, $p_{1,C}$ is antigen content per cancer cell, $n_8$ is the modeled CD8-reactive clone count, and $D_T$ is the total immature tumor cDC count from Eq. (S47), then

$$\frac{\mathrm{d}(V_T P_1)}{\mathrm{d}t} = n_8 p_{1,C} R_{\text{death}} - k_{P,d} V_T P_1 - k_{P,\text{up}} D_T V_T P_1. \tag{S117}$$

Using the common accumulator ensures that a macrophage-killed cancer cell releases both danger signal and antigen. Downstream endosomal processing and MHC loading retain the inherited formulation.

#### S1.10 GVAX injection-site and vaccine-amplification mechanisms

GVAX is represented as irradiated, GM-CSF-secreting allogeneic PDAC cells administered to an intradermal injection-site compartment. This treatment creates a local antigen and adjuvant depot that recruits antigen-presenting cells, promotes danger-licensed maturation, and supplies antigen-loaded cells to the tumor-draining lymph node. The formulation is motivated by clinical evidence that pancreatic GVAX induces intratumoral immune aggregates and antigen-specific T-cell responses (Lutz et al., 2014; Thomas et al., 2004).

Let $G$, $U$, $P_G$, $D_G$, and $D_G^*$ denote injection-site amounts of GVAX cells, GM-CSF, vaccine antigen, immature APCs, and mature APCs, respectively, and let $V_G$ denote the fixed injection-site volume. Vaccination is applied as an instantaneous cell-count increment,

$$G(t_i^+) = G(t_i^-) + N_G^{\text{dose}}. \tag{S118}$$

For the neoadjuvant application studied here, a single $N_G^{\text{dose}} = 5 \times 10^8$-cell dose is administered on simulation day 7, with tissue collection on day 21. Low-dose cyclophosphamide is administered one day before GVAX in both modeled treatment arms and is described separately below.

The local concentrations of GM-CSF and vaccine antigen, and their corresponding recruitment and antigen gates, are

$$u = \frac{U}{V_G}, \qquad p_G = \frac{P_G}{V_G}, \qquad H_U = \frac{u}{K_U + u}, \qquad H_G = \frac{p_G}{K_G + p_G}. \tag{S119}$$

Death of irradiated GVAX cells supplies the representative HMGB1 danger signal. The implemented maturation-licensing gate is defined on the GVAX-cell death flux,

$$H_D^G = \frac{k_{G,d} G}{k_{G,d} G + K_D^G}. \tag{S120}$$

The injection-site recruitment, maturation, and migration fluxes are

$$J_{G,\mathrm{rec}} = (k_{G,0} + k_{G,U} H_U) \frac{K_{G,APC}}{K_{G,APC} + D_G + D_G^*}, \tag{S121}$$

$$J_{G,\mathrm{mat}} = k_{G,\mathrm{mat}} H_D^G D_G H_G, \tag{S122}$$

$$J_{G,\mathrm{mig}} = k_{G,\mathrm{mig}} D_G^* \left(1 + \frac{D_{2,LN}^*}{K_{G,\mathrm{mig}}}\right)^{-1}. \tag{S123}$$

GM-CSF therefore recruits APCs but does not itself license maturation; productive maturation requires both vaccine antigen and the death-associated danger signal. The capacity factor in Eq. (S121) prevents unbounded accumulation at the depot, whereas Eq. (S123) limits delivery as the lymph-node cDC2 pool fills. The complete injection-site balances between doses are

$$\frac{\mathrm{d}G}{\mathrm{d}t} = -k_{G,d} G, \tag{S124}$$

$$\frac{\mathrm{d}U}{\mathrm{d}t} = k_{U,G} G - k_{U,d} U, \tag{S125}$$

$$\frac{\mathrm{d}P_G}{\mathrm{d}t} = y_G k_{G,d} G - k_{P,G} P_G - \sigma_G J_{G,\mathrm{mat}}, \tag{S126}$$

$$\frac{\mathrm{d}D_G}{\mathrm{d}t} = J_{G,\mathrm{rec}} - J_{G,\mathrm{mat}} - k_{D,G} D_G, \tag{S127}$$

$$\frac{\mathrm{d}D_G^*}{\mathrm{d}t} = J_{G,\mathrm{mat}} - J_{G,\mathrm{mig}} - k_{D^*,G} D_G^*. \tag{S128}$$

Here $y_G$ is antigen yield per cleared vaccine cell and $\sigma_G$ is antigen consumed per maturation event. In parallel, vaccine antigen supplies the shared endosomal tumor-antigen pool used by the inherited MHC-I processing pathway and the MHC-II gate in Eq. (S49). The corresponding effective presentation flux is

$$J_{P_e,+}^G = k_{G,\mathrm{pres}} c_0 p_G V_e, \tag{S129}$$

where $c_0 = 1$ cell is the dimensional conversion factor used in the implementation and $V_e$ is the endosomal microcompartment volume. This flux is an effective presentation source and therefore is not an additional depletion term in Eq. (S126).

Depot-derived mature APCs enter the lymph node as mature cDC2-like cells. They do not directly enter the mature cDC1 pool. Instead, antigen-bearing cDC2 cells promote antigen handoff to resident cDC1, consistent with the dependence of GM-CSF-derived DC vaccines on host cDC1 (Ferris et al., 2022). The handoff flux and the resulting additions to the baseline dendritic-cell balances are

$$J_{G,1\leftarrow 2} = k_{G,1\leftarrow 2} D_{1,LN} D_{2,LN}^*, \tag{S130}$$

$$\left.\frac{\mathrm{d}D_{2,LN}^*}{\mathrm{d}t}\right|_G = J_{G,\mathrm{mig}}, \qquad \left.\frac{\mathrm{d}D_{1,LN}}{\mathrm{d}t}\right|_G = -J_{G,1\leftarrow 2}, \qquad \left.\frac{\mathrm{d}D_{1,LN}^*}{\mathrm{d}t}\right|_G = J_{G,1\leftarrow 2}. \tag{S131}$$

The mature cDC2 acts catalytically in the handoff reaction and is not consumed. Antigen load is represented separately through the shared presentation gates; the handoff flux therefore converts the count state of resident cDC1 without transferring a second explicit antigen species.

GVAX amplifies the T-cell response through three additional routes. First, the vaccine-antigen gate $H_G$ broadens the effective recruited repertoire by the factor

$$B_G = 1 + f_{\text{spread}} H_G. \tag{S132}$$

The complete activated-cell commitment sources under vaccination are therefore

$$J^G_{a8,+} = n_8 B_G J_8, \qquad J^G_{a4,+} = n_4 B_G J_4, \tag{S133}$$

where $J_8$ and $J_4$ are the cDC1- and cDC2-mediated naive-cell commitment fluxes in Eqs. (S51) and (S52). The multiplier acts on activated-pool production, not on naive-cell depletion, and is unity when vaccine antigen is absent. A single shared $f_{\text{spread}}$ is used because the treatment evidence does not identify independent CD4 and CD8 broadening amplitudes.

Second, vaccine-expanded helper cells increase the licensing gate $H_{\text{div}}$ in Eq. (S58). This increases CD8 division destiny and mature-cell output through Eqs. (S59) and (S61); no separate vaccine-only division equation is introduced.

Third, GVAX adds an antigen-gated intratumoral proliferation source acting on the existing CD8 pool:

$$J^G_{8,T} = k^G_{8,T} N_{8,T} H_G \left(1 + \frac{N_{8,T}}{\rho_{8,\max} V_T + \varepsilon_c}\right)^{-1}. \tag{S134}$$

This final route is zero in untreated simulations and saturates as tumor CD8 density approaches its local capacity. Together, the depot, dendritic-cell handoff, repertoire-broadening, help-licensed division, and local-proliferation mechanisms connect a GVAX dose to both systemic priming and the observed tumor immune response.

#### S1.11 Low-dose cyclophosphamide pharmacodynamics

Low-dose cyclophosphamide is represented as an immunomodulatory pretreatment rather than as a tumor-directed cytotoxic therapy. Its modeled target is the tumor regulatory-T-cell (Treg) pool, consistent with its use before pancreatic GVAX to reduce immune regulation (Lutz et al., 2014). Let $Y$ denote the amount of parent cyclophosphamide in the central compartment and let $E_Y$ denote a durable, drug-induced effect state. For the neoadjuvant simulations, a single $D_Y = 380$-mg dose (200 mg/$m^2$ for a 1.9-$m^2$ body-surface area) is given on day 6, one day before GVAX. Dosing is implemented as

$$Y(t_Y^+) = Y(t_Y^-) + D_Y. \tag{S135}$$

The parent-drug exposure gate and the between-dose parent-drug balance are

$$H_Y = \frac{Y}{K_Y + Y}, \qquad \frac{\mathrm{d}Y}{\mathrm{d}t} = -k_{Y,\text{cl}} Y, \tag{S136}$$

where $K_Y$ is the amount producing half-maximal Treg depletion and effect-state formation. Because parent cyclophosphamide clears much earlier than the day-21 tumor collection, a slowly decaying indirect-response state carries the pharmacodynamic memory of the dose:

$$\frac{\mathrm{d}E_Y}{\mathrm{d}t} = k_{Y,\text{on}} H_Y - k_{Y,E} E_Y. \tag{S137}$$

Thus $E_Y$ accumulates only while parent drug is present and subsequently decays with first-order rate $k_{Y,E}$. The model separates two consequences of this exposure. First, parent drug acutely depletes tumor Tregs. If $R$ is the tumor Treg count, the depletion flux is

$$J_{R,-}^{Y} = k_{Y,R} R H_Y. \tag{S138}$$

Second, the durable effect state suppresses tumor-local Treg reconstitution through the multiplicative gate

$$g_Y(E_Y) = 1 - E_{\max,Y} \frac{E_Y}{K_{E,Y} + E_Y}, \tag{S139}$$

where $0 \leq E_{\max,Y} \leq 1$ is the maximum fractional inhibition. In the absence of treatment, $Y = E_Y = 0$ and $g_Y = 1$. The current PDAC model uses a saturating tumor-Treg renewal flux, rather than a logistic source with a hard carrying capacity. Under cyclophosphamide the untreated source in Eq. (S69) becomes

$$J_{R,+}^{Y} = J_{R,+}^{0} g_Y(E_Y), \tag{S140}$$

In Eq. (S69), $\rho_{R,50} V_T$ is the half-saturation scale for local renewal and $\varepsilon_c$ is the one-cell regularizer. The implementation retains the legacy parameter name `rho_Treg_max` for $\rho_{R,50}$, although the quantity is a half-saturation density rather than a hard maximum. This formulation remains a nonnegative source at all Treg densities; tumor-Treg homeostasis is bounded by the existing constitutive death term rather than by allowing the renewal reaction to become negative. If $\mathcal{F}_R^{\text{other}}$ denotes all inherited Treg trafficking, differentiation, clearance, and death terms, the complete cyclophosphamide-modified tumor-Treg balance is

$$\frac{\mathrm{d}R}{\mathrm{d}t} = \mathcal{F}_R^{\text{other}} + J_{R,+}^{Y} - J_{R,-}^{Y}. \tag{S141}$$

The acute sink therefore captures depletion of cycling Tregs during the short parent-drug exposure, whereas the indirect-response gate prevents immediate reconstitution after the drug has cleared. The latter mechanism permits a single day-6 dose to influence the tumor immune composition measured at resection on day 21 without assigning cyclophosphamide a direct cancer-cell killing effect.

#### S1.12 Nivolumab dosing and inherited checkpoint pharmacology

The combination-treatment scenario represents the neoadjuvant GVAX plus nivolumab arm used for the paired tumor-immune measurements (Li et al., 2022). The platform protocol administered cyclophosphamide and nivolumab together, followed by GVAX one day later. Nivolumab was initially given at 3 mg/kg and later changed to a 480-mg flat dose; most Arm B participants received the weight-based regimen (Heumann et al., 2023). Accordingly, for a standardized 70-kg virtual patient, the modeled regimen uses a single $D_N = 3.0$-mg/kg nivolumab dose on simulation day 6, equivalent to 210 mg, concomitant with cyclophosphamide and one day before GVAX. If $A_C$ denotes central nivolumab amount and $MW_N$ its molecular weight, dosing is the instantaneous increment

$$A_C(t_N^+) = A_C(t_N^-) + \frac{70 D_N}{MW_N}. \tag{S142}$$

The four-compartment antibody-distribution and bivalent PD-1-binding structure follows the inherited QSP framework (Wang et al., 2022). Related spatial HCC applications modeled nivolumab with cabozantinib (Zhang et al., 2024, 2026). The current nivolumab parameter implementation attributes central clearance, central-to-peripheral exchange, and central and peripheral volume fractions to Bajaj et al. (2017). It uses fixed parameter values rather than that study's full covariate and time-varying-clearance model. PD-1 blockade modulates CD8 killing (Eq. (S86)), entry into exhaustion (Eqs. (S71) and (S73)), progenitor-exhausted reinvigoration (Eq. (S76)), and inherited macrophage phagocytosis (Eq. (S107)). The reduced model does not assign nivolumab a separate priming-side costimulation multiplier or a direct effect on GVAX-cell clearance, dendritic-cell recruitment, or tumor growth.

#### S1.13 Whole-model calibration dataset and model-observable mapping

The preceding sections define the model dynamics. We next describe how the simulated states are mapped to clinical measurements, followed by the construction of parameter priors and population calibration.

The whole-model calibration dataset was restricted to quantitative summaries from human PDAC cohorts that could be assigned to a defined simulation scenario, cohort size, observation time, and model readout. Evidence from perturbation experiments or proxy systems that constrained an individual mechanism but did not describe a clinical PDAC population was used only to construct parameter priors as described in Section S1.14. Records awaiting review, records without a resolvable cohort, and explicitly excluded records were not available to the whole-model likelihood. No target-level sensitivity exclusion was applied in the primary dataset.

Each retained target is a machine-readable extraction record containing the source and location of the reported values, units, cohort identifier, experimental context, assumptions and limitations, the reported summary statistics or executable derivation of them, and an executable definition of the corresponding model observable. The active dataset contains 37 targets and 93 reported statistics from 21 contributing cohorts in 17 source studies. The main-text scenario table gives the counts by scenario. The 37 targets comprise 22 fractions, 8 densities, 3 concentrations, three ratios, and one signed tumor-growth rate.

##### S1.13.1 Mapping model states to measured quantities

Let $\boldsymbol{y}^{(a)}(t; \boldsymbol{\theta}_n)$ denote the simulated state of virtual patient $n$ under scenario $a$. Target $q$ defines a deterministic readout $g_q$ from the required states and constants to the measurement's natural units:

$$x_{nq} = g_q\left[\boldsymbol{y}^{(a_q)}(t_q; \boldsymbol{\theta}_n), \boldsymbol{c}_q\right]. \tag{S143}$$

The readout definitions make experimental denominators explicit. For example, immune-cell fractions measured by multiplex immunohistochemistry are computed relative to the modeled nucleated-cell total, lineage fractions are computed from the corresponding modeled parent population, and cell densities use the modeled tumor volume. Cytokine concentrations, collagen content, and cellular ratios are likewise constructed in the units printed by their sources. This prevents a reported percentage, concentration, or density from being matched directly to a state variable with a different denominator or unit convention. The source code for every active $g_q$, together with its required species, constants, units, and time point, is generated and checked against the QSP model before simulation.

Twenty-three baseline targets are evaluated at the diagnosis state. Thirteen treatment targets are evaluated at day 21 under the protocol assigned to their trial arm. The clinical-progression target is a precomposed signed annualized diameter-growth rate: tumor volume is converted to the equivalent spherical diameter, and the first and last available simulated observations through day

90 are used to match the serial-imaging definition. Thus negative growth remains representable rather than being converted to a singular reciprocal doubling time.

##### S1.13.2 Reported statistics, comparison scales, and cohort dependence

The calibration does not impose one parametric distribution on every measured quantity. If row $r$ records statistic $S_r$ for target $q(r)$ in a cohort of size $n_r$, the observed and model quantities are

$$\widehat{T}_r = S_r(\text{reported cohort}), \qquad T_r(\boldsymbol{\mu}, \boldsymbol{\omega}) = S_r\Big(x_{1q(r)}, \ldots, x_{n_r q(r)}\Big), \tag{S144}$$

where the same estimator is applied to a virtual cohort drawn from the candidate population. The observation vector contains 71 quantiles, 10 means, 6 standard errors, 4 standard deviations, and 2 interquartile ranges. Standard errors remain standard-error functionals rather than being converted to standard deviations by assuming an unreported estimator. None of the source papers stated its sample-quantile convention; type-7 interpolation was therefore used consistently for all 71 quantile rows.

Residuals are evaluated on a scale determined by the biological support of the quantity rather than chosen separately for each row. Define

$$\phi_r(x) = \begin{cases} \operatorname{logit}(x), & \text{location statistic of a fraction,} \\ \operatorname{asinh}(x), & \text{location statistic of a positive or signed nonfraction quantity,} \\ \log x, & \text{SD, SE, or IQR.} \end{cases} \tag{S145}$$

The logit respects the upper and lower bounds of a fraction, while the inverse hyperbolic sine is defined at zero and for the negative tail of tumor growth but is approximately logarithmic at larger magnitudes. Spread statistics are positive and are compared on the log scale. This gives 54 logit-scale, 27 inverse-hyperbolic-sine-scale, 12 log-scale, and 0 identity-scale rows in the active dataset.

Rows from the same cohort are not treated as independent merely because a paper reported several cell types or several summaries of one target. One set of virtual-patient indices is shared by all rows in a cohort, and repeated resampling of that cohort estimates the joint sampling covariance of its row statistics. The cohort registry additionally records two counted patient-sharing blocks: the overlapping terminal and progenitor-like CD8 measurements of Freed-Pastor et al., and the baseline and two randomized treatment-arm cohorts of Li et al. (Li et al., 2022). Shared patients are drawn once within these blocks and each cohort's statistics are evaluated on its declared members. This preserves identifiable within-study dependence without requiring unavailable patient identities. Cohorts with no declared sharing are treated as independent sampling blocks. Source, assay modality, specimen material, preservation, and measurement context remain attached to every target for auditing and sensitivity analyses.

#### S1.14 Literature-informed construction of parameter priors

Parameter values were constrained before whole-model virtual-population fitting using a library of evidence-specific Bayesian submodels. This step is distinct from fitting the full PDAC model to population-level baseline and treatment targets. Its purpose is to translate heterogeneous experimental and clinical measurements into biologically supported prior distributions for individual QSP parameters and small, jointly identifiable parameter groups.

##### S1.14.1 Evidence extraction and review

Literature evidence was identified and codified using MAPLE (Model-Aware Parameterization from Literature Evidence) (Eliason and Popel, 2026b). Its model-aware, LLM-assisted workflow supported literature search, paper assessment, and structured extraction into machine-readable submodel-target records. Extracted values were linked to source locations or text excerpts and were subjected to automated checks of record structure, units, source information, and calculation code. Investigators then reviewed the source fidelity, mechanistic mapping, assumptions, and uncertainty model. MAPLE was used to construct and validate the evidence records; Bayesian parameter inference and posterior aggregation were performed subsequently with `qsp-submodel` (Eliason, 2026) as described below.

The retained library contains 134 submodel targets from 121 primary-source records. Together, these targets define 374 observation terms and directly constrain 147 QSP parameters; additional members of defined biological families are constrained by partial pooling. Each machine-readable target records the experimental context, source location and extracted values, derived-unit conversions, modeling assumptions, study limitations, parameters to be estimated, a mathematical model relating parameters to observations, and executable code for reconstructing the observation and its uncertainty. The forward models range from direct algebraic inversions and dose-response relationships to accumulation models and small ODE systems. Excluded and retired targets are retained separately so that changes in evidence use are auditable rather than silently removed.

##### S1.14.2 Observation uncertainty and likelihoods

Let $\boldsymbol{x}_j$ denote the extracted inputs for observation $j$, and let $g_j$ denote its recorded derivation. Bootstrap replication of the reported sample size, summary statistics, digitized points, or stated uncertainty produces

$$y_j^{(b)} = g_j\left(\boldsymbol{x}_j^{(b)}\right), \qquad b = 1, \ldots, B. \tag{S146}$$

Candidate normal, lognormal, gamma, and inverse-gamma distributions are fitted to the bootstrap sample when their support is appropriate, and the family with the lowest Akaike information criterion supplies the observation median and sampling width. Let $f_j(\boldsymbol{\theta}_{c[j]})$ be the prediction of the target-specific forward model for the parameters in inference component $c[j]$. Positive observations use the likelihood

$$y_j \mid \boldsymbol{\theta}_{c[j]} \sim \text{LogNormal}\left(\log f_j(\boldsymbol{\theta}_{c[j]}), \sqrt{\sigma_{j,\text{data}}^2 + \sigma_{j,\text{tr}}^2}\right), \tag{S147}$$

whereas observations that can take nonpositive values use

$$y_j \mid \boldsymbol{\theta}_{c[j]} \sim \mathcal{N}\left(f_j(\boldsymbol{\theta}_{c[j]}), \sigma_{j,\text{data}}^2 + (|y_j|\sigma_{j,\text{tr}})^2\right). \tag{S148}$$

Here the second argument of $\mathcal{N}$ is the variance. Gamma and inverse-gamma bootstrap fits are represented in Eq. (S147) by the log-space width matching their coefficient of variation.

The translation term prevents a precise measurement in a mismatched system from becoming an unrealistically precise human-PDAC parameter constraint. For each source $s$ used by observation $j$, eight recorded relevance attributes contribute log-scale penalties $d_{sa}$ for indication, species, source quality, perturbation, tumor-microenvironment compatibility, measurement directness, temporal resolution, and experimental system. The source-level and observation-level translation widths are

$$\sigma_{s,\mathrm{tr}} = \max\left[0.15, \left(\sum_a d_{sa}^2\right)^{1/2}\right], \tag{S149}$$

$$\sigma_{j,\mathrm{tr}} = \left(\sum_{s\in\mathcal{S}_j} \sigma_{s,\mathrm{tr}}^2\right)^{1/2}. \tag{S150}$$

Repeated inputs from the same publication are deduplicated in $\mathcal{S}_j$. The 0.15 floor represents irreducible uncertainty in mapping a reduced submodel to the corresponding full-model parameter. The individual penalties and their justifications remain attached to the target records.

##### S1.14.3 Joint inference and partial pooling

Broad starting distributions $p_0(\boldsymbol{\theta})$ were specified before conditioning on the submodel evidence. Parameters shared by two targets are sampled once. In addition, six biological families were partially pooled: CAF death rates, immune TGF-$\beta$ half-maximal concentrations, myeloid IL-6 half-maximal concentrations, naive-T-cell death rates, CXCL12 secretion rates, and IL-10 secretion rates. For member $i$ of family $g$, the noncentered hierarchical construction is

$$k_g \sim \mathrm{LogNormal}(\mu_g, \sigma_g), \tag{S151}$$

$$z_i \sim \mathcal{N}(0, 1), \qquad k_i = k_g \exp(\delta_i), \tag{S152}$$

$$\delta_i = \tau_g z_i \quad \text{or} \quad \delta_i = m_i + s_i z_i, \tag{S153}$$

where the second form is used only when an independently justified directional offset is available. The family scale $\tau_g$ is fixed to its assigned value when at most two members are informed and otherwise receives a half-normal prior. This permits an evidence-supported member to inform an unmeasured but related process without imposing equality.

The target–parameter graph was decomposed into 109 connected inference components. Defined cascade cuts stop a parameter that appears in a well-identified upstream experiment from joining a larger, weakly identified downstream component; the upstream posterior is instead passed forward as the parameter prior. Components containing only algebraic or analytically solved forward models were sampled using the No-U-Turn sampler with two chains, 2,000 warm-up iterations, and 4,000 retained iterations per chain. Components containing custom numerical ODEs used neural posterior estimation trained on 10,000 prior-predictive simulations, followed by 4,000 conditional posterior draws. NUTS components were checked using divergences, split $\widehat{R}$, effective sample size, and posterior predictive coverage. Neural posterior components additionally used held-out simulation-based calibration and prior and posterior predictive checks.

##### S1.14.4 Posterior aggregation and transfer to population priors

The component posteriors were aggregated without forcing them into a single parametric family. For parameter $i$, 199 interior quantiles of $\log\theta_i$ were stored against standard-normal scores:

$$q_{i\ell} = Q_{\log\theta_i}\left[\Phi(z_\ell)\right], \qquad \ell = 1, \ldots, 199. \tag{S154}$$

Monotone interpolation defines the empirical log-marginal between grid points, with linear continuation in normal-score space to provide Gaussian tails. For parameters inferred jointly within one component, dependence was estimated from posterior ranks,

$$u_{mi} = \frac{\mathrm{rank}(\theta_{mi})}{M+1}, \qquad z_{mi} = \Phi^{-1}(u_{mi}), \tag{S155}$$

$$R_{ik}^{(c)} = \mathrm{Corr}_m(z_{mi}, z_{mk}), \qquad i, k \in c. \tag{S156}$$

Correlations with magnitude below 0.05 were set to zero. Parameters from different inference components were assigned zero correlation because their posterior sample rows are not paired draws. The resulting Gaussian copula is therefore block diagonal by evidence-connected component. The current aggregate contains empirical marginals for 152 parameters, of which 56 participate in 23 retained within-component copula blocks (Supplementary Table S2).

One parameter without a direct quantitative target was encoded as a structural child rather than assigned an invented observation. In general, a derived parameter $\theta_d$ may be represented as

$$\theta_d = c \prod_{p \in \mathcal{P}_d} \theta_p^{a_p}, \qquad \log c \sim \mathcal{N}(\mu_c, \sigma_c^2), \tag{S157}$$

which preserves the mechanistic correlation with its data-anchored parents. In the present model, the vaccine-dependent intratumoral CD8 proliferation increment is a noisy fraction of the constitutive intratumoral CD8 proliferation rate.

These submodel results describe uncertainty about parameter values. To use them in population inference, we first construct the prior for the population center. The next section then introduces variation among patients. For virtual-population inference, the empirical submodel marginals are reduced to their log-space median vector $\boldsymbol{\mu}_0$ and log-space standard deviations, and their copula supplies the epistemic correlation of the uncertain population center. Thus,

$$\boldsymbol{\mu} \sim \mathcal{N}\left(\boldsymbol{\mu}_0, \boldsymbol{L}_\mu \boldsymbol{L}_\mu^{\mathsf{T}}\right), \tag{S158}$$

where $\boldsymbol{L}_\mu$ combines the marginal log widths with the submodel copula. This final Gaussian reduction discards higher-order skew in the empirical marginals; that approximation is made explicitly at the population-center layer, not during submodel aggregation. Crucially, the submodel copula represents parameters jointly constrained by the same evidence and is therefore epistemic. It is not used as the correlation of parameters across virtual patients. Between-patient widths and correlations are specified separately in the population prior described below.

Component records retain hashes of targets, priors, configuration, reference values, and software versions. These records were used to check that the aggregate matched the evidence and settings used for inference.

#### S1.15 Construction of the virtual-population prior

The population prior is a consequential part of the PDAC analysis rather than a diffuse initialization for whole-model fitting. The retained calibration dataset contains 37 empirical targets contributing 93 reported statistics from 21 contributing cohorts, whereas the population model contains 219 varying parameters. Several statistics also arise from the same cohorts or describe related quantities and therefore do not constitute independent information about 219 parameter directions. We consequently use the source-backed parameter priors to regularize directions that the whole-model dataset cannot identify and interpret the calibrated population as a posterior conditional on these biological assumptions. Parameters or parameter combinations that do not move away from their prior are not described as having been learned from the whole-model calibration data.

Let $h_j$ denote the population coordinate for parameter $j$:

$$h_j(\theta) = \begin{cases} \log \theta, & \theta > 0, \\ \operatorname{logit}(\theta), & 0 < \theta < 1 \text{ and the parameter is intrinsically bounded.} \end{cases} \tag{S159}$$

For virtual patient $n$, the complete parameter vector is generated by

$$\boldsymbol{z}_n \sim \mathcal{N}(\boldsymbol{0}, \boldsymbol{I}), \tag{S160}$$

$$\boldsymbol{\eta}_n = \boldsymbol{\mu} + \operatorname{diag}(\boldsymbol{\omega}) \boldsymbol{L}_R \boldsymbol{z}_n, \qquad \boldsymbol{R}_{\mathrm{BP}} = \boldsymbol{L}_R \boldsymbol{L}_R^{\mathsf{T}}, \tag{S161}$$

$$\theta_{nj} = h_j^{-1}(\eta_{nj}). \tag{S162}$$

Here $\boldsymbol{\mu}$ is the vector of population medians in transformed coordinates, $\omega_j$ is the between-patient standard deviation on that coordinate, and $\boldsymbol{R}_{\mathrm{BP}}$ is the between-patient correlation matrix. Equation (S162) gives a lognormal patient distribution for ordinary positive parameters and a logit-normal distribution for bounded fractions. The same transformation and correlation factor are used to construct the QSP simulation pool and the patient cloud evaluated during calibration.

The population-center prior in Eq. (S158) can equivalently be written

$$\boldsymbol{\mu} = \boldsymbol{\mu}_0 + \boldsymbol{L}_\mu \boldsymbol{\xi}, \qquad \boldsymbol{\xi} \sim \mathcal{N}(\boldsymbol{0}, \boldsymbol{I}). \tag{S163}$$

The 219-dimensional center is assembled in the fixed parameter order of the QSP model. The empirical submodel aggregate supplies 152 marginals. Parameters without a retained submodel posterior receive their independently elicited CSV marginal, and the structural child in Eq. (S157) replaces its otherwise independent CSV entry. The submodel copula supplies the nonzero blocks of the epistemic correlation used in $\boldsymbol{L}_\mu$; all other center correlations are zero unless induced by the structural child. Thus a relationship inferred because the same experiment constrained two parameters is retained as uncertainty about the population center but is not mistaken for biological covariation across patients.

For the three intrinsically bounded parameters in the current prior, the center and uncertainty are moved from log coordinates to logit coordinates. If $m_j$ is the elicited median and $s_j$ its log-space standard deviation, the first-order conversion is

$$\mu_{0j} = \operatorname{logit}(m_j), \qquad s_{j,\mathrm{logit}} \simeq \frac{s_j}{1 - m_j}. \tag{S164}$$

This preserves the median while ensuring that every population-center and patient draw respects the unit-interval support. One additional parameter, initial tumor diameter, is treated as an asserted presentation variable rather than a learned biological mechanism: its median is 3.2 cm, center uncertainty is 0.31 on the log scale, and between-patient width is 0.40. Because the model integrates each patient until this diameter is reached, allowing the same calibration data to freely estimate its center or width would confound biological heterogeneity with diagnosis-time ascertainment.

##### S1.15.1 Prior widths for between-patient variability

Between-patient widths are not copied from the marginal uncertainty of the submodel posterior. The latter describes how uncertain the population center is, whereas $\omega_j$ describes how much patients differ around one fixed center. In particular, a tightly measured rate may vary substantially across patients, and a poorly known material constant need not. Each parameter is therefore assigned a biological role that determines its initial width $\omega_{0j}$. Table S5 gives the current rubric. For an ordinary lognormal margin, the corresponding coefficient of variation is $\sqrt{\exp(\omega_{0j}^2) - 1}$; the six role widths correspond to coefficients of variation of approximately 0.80, 0.53, 0.36, 0.15, 0.10, and 0.05, respectively.

For a logit-normal margin, $\omega_0$ is instead a log-odds standard deviation and the coefficient-of-variation interpretation does not apply. The full role table records a rationale for every nondefault assignment. In the current prior, no retained submodel population-scale estimate with a resolvable biological sample size was used to replace these widths. This is deliberate: sampling uncertainty in a reported mean, proxy-system variation, and between-patient PDAC variation are not interchangeable evidence.

Where a future target supplies an across-patient log-scale width $\widehat{\omega}_j$ from $n_j$ biological units, the implemented rule shrinks that estimate toward its role prior rather than substituting a small-sample standard deviation directly:

$$\log \omega_{0j}^{*} = \frac{2(n_j - 1)\log \widehat{\omega}_j + \tau_{\mathrm{role}}^{-2} \log \omega_{\mathrm{role},j}}{2(n_j - 1) + \tau_{\mathrm{role}}^{-2}}, \qquad \tau_{\mathrm{role}} = 0.5. \tag{S165}$$

This layer is part of the prior construction but does not alter any width in the present analysis.

##### S1.15.2 Between-patient correlation

Pairwise elicitation of a 219-by-219 correlation matrix is neither practical nor guaranteed to produce a positive-definite matrix. We instead elicited eight latent patient axes: myCAF desmoplasia, iCAF chemokine exclusion, suppressive myeloid biology, Treg/apCAF tolerance, effector-T-cell inflammation, growth/angiogenesis, antigenicity/priming, and exhaustion/checkpoint biology. For patient $n$, the standardized deviation of parameter $j$ is represented as

$$r_{nj} = \sum_{k=1}^{8} \lambda_{jk} f_{nk} + \psi_j \epsilon_{nj}, \qquad f_{nk}, \epsilon_{nj} \overset{\mathrm{iid}}{\sim} \mathcal{N}(0, 1), \tag{S166}$$

$$\psi_j^2 = 1 - \sum_{k=1}^{8} \lambda_{jk}^2, \tag{S167}$$

$$\boldsymbol{R}_{\mathrm{BP}} = \boldsymbol{\Lambda}\boldsymbol{\Lambda}^{\mathsf{T}} + \mathrm{diag}(\boldsymbol{\psi}^2). \tag{S168}$$

Loadings were recorded as signed primary, secondary, or weak relationships, mapped to magnitudes 0.8, 0.5, and 0.3. A parameter's total communality was capped at 0.81, leaving at least 19% idiosyncratic variance and ensuring a strictly positive-definite correlation matrix. Five domain-specific elicitor perspectives proposed and reviewed the axes and individual loadings; their votes and rationales are retained with the input files. The final map contains 88 loading assignments across 83 parameters. The other 136 parameters remain independent across patients, which is the default when no biological correlation was justified.

Finally, whole-model calibration can update the overall magnitude and relative pattern of the role-based widths while shrinking weakly informed directions toward the prior. Before sensitivity-based dimension reduction, this layer is

$$s \sim \mathcal{N}(0, \tau_s^2), \qquad u_j \sim \mathcal{N}(0, \tau_u^2), \qquad \tau_s = \tau_u = 0.30, \tag{S169}$$

$$\omega_j = \omega_{0j} \exp(s + u_j - \overline{u}). \tag{S170}$$

Centering $u_j$ makes $s$ the unique global width level, while $u_j$ changes the relative width profile. The presentation-size parameter is excluded from both updates. The subsequent sensitivity reduction restricts the estimated center and width changes to directions that the 93-statistic dataset can meaningfully constrain; that calibration parameterization is described in the following subsection.

#### S1.16 Virtual-population calibration with Bayes-VPop

We used Bayes-VPop as the inference engine for the PDAC application. A training design was sampled from the population prior in Section S1.15 and evaluated with the QSP model under four scenarios: untreated baseline, untreated clinical progression, neoadjuvant GVAX, and neoadjuvant GVAX plus nivolumab. Scenario-specific neural-network emulators mapped the 219 patient parameters to the model readouts required by the calibration dataset. A separately held-out portion of the simulation design was used to quantify prediction error before whole-model fitting, with an additional held-out sample drawn from a broader parameter region used to assess performance away from the fitting region.

##### S1.16.1 Reduced coordinates and eligibility

The fit estimated changes in the population center and between-patient widths relative to their priors. These changes were represented in sensitivity-based reduced coordinates so that the calibration did not attempt to identify arbitrary directions in the 219-parameter space from 93 reported statistics. Separate reductions retained 20 center coordinates and 12 log-width coordinates. For each proposal, a fixed cloud of $N = 2{,}000$ correlated standard-normal residuals generated candidate patients. Let $p_\chi(D = 1 \mid \boldsymbol{\eta}_n)$ be the probability assigned by the fixed diagnosis classifier that candidate $n$ reaches the defined diagnosis state. Before whole-model calibration, the classifier was trained on QSP simulations labeled by whether the sampled diagnosis diameter fell within the trajectory's admissible diagnosis interval; simulations with numerical failures were excluded from these biological eligibility labels. Cohort members were sampled with probabilities

$$\Pr(I = n \mid D = 1, \boldsymbol{\mu}, \boldsymbol{\omega}) = \frac{p_\chi(D = 1 \mid \boldsymbol{\eta}_n)}{\sum_{m=1}^{N} p_\chi(D = 1 \mid \boldsymbol{\eta}_m)}. \tag{S171}$$

The candidate residuals and uniform variates used for weighted resampling were fixed across proposals as common random numbers. Eligibility therefore entered as proportional sampling rather than a hard patient-level threshold, likelihood gate, or post-fit reweighting. The classifier was evaluated against independent QSP simulations from both the fitting region and a deliberately broader parameter region.

##### S1.16.2 Cohort likelihood

The selected candidates were propagated through the emulators and reduced to the same cohort-level summary statistics as the empirical dataset. For each cohort, 1,000 fixed bootstrap replicates estimated the mean and covariance of its transformed finite-cohort statistics. The likelihood propagated that finite-cohort covariance and the linearized covariance from omitted parameter directions. Emulator and classifier approximation errors were evaluated on held-out simulations rather than added as separate discrepancy parameters.

##### S1.16.3 Posterior sampling and diagnostics

Posterior sampling used the gradient-free differential-evolution affine-invariant ensemble sampler (AIES) implemented in NumPyro. We initialized four independent sampler runs with distinct random seeds. Each contained 64 interacting walkers, 4,000 warm-up iterations, and 100,000 retained iterations per walker. Each run started from its corresponding preliminary run's final saved walker positions, with fresh random seeds and a new warm-up; earlier draws were not appended. All retained iterations were saved. Mean acceptance was 0.099. The maximum rank $\widehat{R}$ for ensemble mean, median, and SD series of the sampled coordinates across the independent runs was 1.027. The largest between-run mean range was 0.04 pooled posterior standard deviations, and the maximum estimated mean Monte Carlo standard error was 0.012 posterior standard deviations. Autocorrelation-time estimates were not fully stable: the worst estimated time was 4,559 iterations, and the weakest coordinate had approximately 122 effective ensemble-mean iterations across the four runs in total.

Because the manuscript reports biological outputs rather than individual reduced parameter coordinates, we separately evaluated the 10th, 50th, and 90th patient percentiles of eight baseline and seven treatment outputs using the calibration emulators and 800 time-ordered posterior draws per independent run. Across these output summaries, the maximum rank $\widehat{R}$ was 1.002, the maximum mean range was 0.15 posterior standard deviations, the maximum mean Monte Carlo standard error was 0.019 posterior standard deviations, and the minimum pairwise overlap of run-specific 90% intervals was 0.961. These emulator-derived summaries agreed across runs even though some weak parameter directions mixed slowly. Posterior draws were converted to fresh virtual populations for posterior predictive checks and paired comparisons among treatment scenarios.

Algorithm derivation, emulator and classifier architecture and training, held-out predictive accuracy and probability-calibration diagnostics, benchmark validation, and general convergence assessment of Bayes-VPop are reported separately (Eliason and Popel, 2026a). Here we report only the application-specific design, retained dimensions, sampling settings, fit diagnostics, and posterior predictive adequacy needed to interpret the PDAC results.

#### S1.17 Paired treatment simulations with the full QSP model

Treatment results were generated with the full QSP ordinary differential equations, not with the neural-network emulators used inside the population likelihood. We selected 25 retained posterior draws from each of the 4 independent sampler runs, for 100 posterior populations in total. Omitted center and width coordinates were reconstructed under the same conditional linear model used for posterior summaries. For posterior draw $p$, the reconstructed center and widths transformed one fixed set of 2,000 correlated residual vectors into candidate patients. Candidate $n$ was assigned selection weight $p_\chi(D = 1 \mid \boldsymbol{\eta}_n)$, and 500 patients were drawn by systematic resampling according to Equation (S171).

Systematic resampling can select one candidate more than once. We therefore simulated every distinct parameter vector once and retained a lossless mapping from each of the 50,000 patient rows to its full-QSP simulation. The selected patient order was deterministically shuffled within each population. We then recomputed the treatment contrasts and response-category fractions using the first 125, 250, and 500 patients as nested subsets to assess sensitivity to virtual-patient sample size. For each distinct parameter vector, the fused C++ simulator performed model initialization and evolution to the diagnosis state once, then branched that state into untreated clinical progression ($U$), GVAX plus low-dose cyclophosphamide ($G$), and GVAX plus low-dose cyclophosphamide plus nivolumab ($N$). Each branch was integrated independently to day 21 using the protocol in the main text. The shared pre-branch evolution improves efficiency without altering the paired counterfactual design: all three arms use exactly the same patient parameters and diagnosis state.

We calculated tumor CD8, Treg, and exhausted-CD8 fractions, CD8/Treg balance, tumor volume, exhausted-CD8 composition, M1/M2 ratio, cDC abundance and maturation, collagen volume fraction, and iCAF fraction at day 21. A patient contributed to a paired contrast only if the simulator returned a successful status and finite endpoints in all three arms. Summaries were first calculated within each posterior population and then aggregated across the 100 posterior draws. No patient rows were pooled across posterior populations. We compared the resulting 125-, 250-, and 500-patient estimates before retaining the 500-patient analysis. Of the 50,000 mapped patient rows, 21,434 were rejected because the full-QSP diagnosis trajectory reached the target outside the defined admissibility-time window, 2,394 encountered an integration failure in at least one arm, and 4 additional rows lacked one or more finite endpoints. The resulting set contained 26,168 patient rows with successful simulations and finite endpoints in all three arms. Complete counts and key conclusions across sample sizes are reported in Supplementary Table S9. Detailed immune quantiles and response categories are retained in Supplementary Figure S2. The accompanying simulation records preserve seeds, posterior draw locations, code revisions, patient mappings, and input and output hashes.

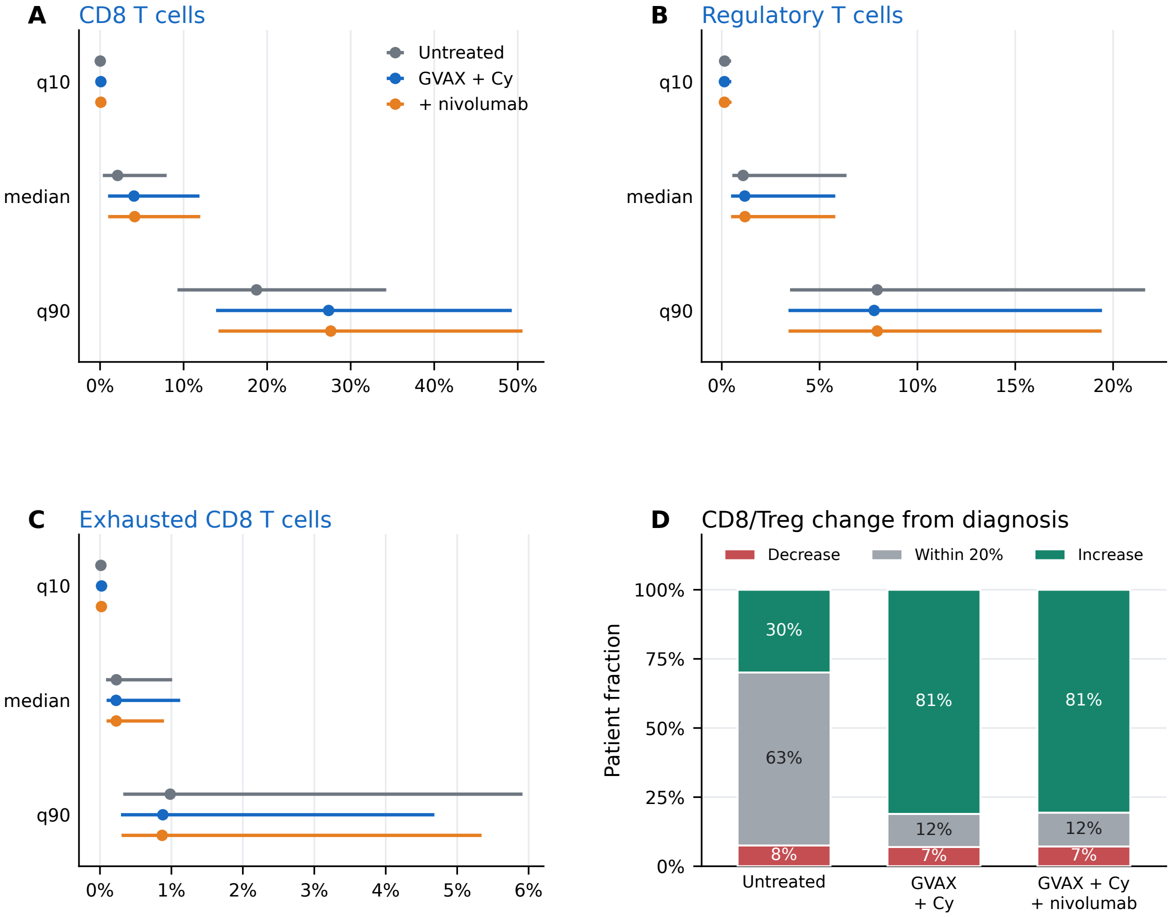


Figure S2: Detailed day-21 immune composition and CD8/Treg changes. (A–C) Patient 10th percentile, median and 90th percentile for tumor CD8, Treg and exhausted-CD8 fractions under untreated progression, Cy+GVAX and added nivolumab. All three fractions use the modeled total number of cells in tumor tissue as the denominator, approximating the measured total of nucleated cells. Points and bars show posterior medians and 90% intervals across fitted populations. (D) Posterior-mean fractions of patients whose CD8/Treg ratio decreased by more than 20%, remained within ±20%, or increased by more than 20% from diagnosis to day 21. These are the original 500-patient-target immune summaries retained alongside the condensed main-text treatment figure. Cy, cyclophosphamide.

##### S1.17.1 Longitudinal display and cyclophosphamide-only sensitivity

For the longitudinal display, we selected the posterior population whose median $\Delta_G$ and $\Delta_N$ were closest, after standardization, to the corresponding posterior medians. We then selected 60 unique virtual patients with successful simulations and finite endpoints in all three arms, using fixed-seed simple random sampling, and reran their matched untreated and treatment scenarios with a maximum output interval of 12 hours. The upper and lower thirds of diagnosis-time progenitor-exhausted CD8 fraction were displayed; this stratification was used for visualization and did not replace the continuous posterior-wide association analysis.

To distinguish the two components of the GVAX plus cyclophosphamide regimen, we also simulated an exploratory cyclophosphamide-only counterfactual in the same 60 patients. This scenario retained the 380-mg cyclophosphamide dose on day 6 and omitted GVAX and nivolumab. It was not a calibrated clinical arm. At day 7, the median CD8/Treg change was 0.142 $\log_2$ units for cyclophosphamide versus untreated and 0.0006 $\log_2$ units for the incremental addition of GVAX, identifying the initial rise as the modeled cyclophosphamide effect. At day 21, the corresponding medians were 0.170 and 0.821 $\log_2$ units. The incremental GVAX contrast was 0.271 $\log_2$ units in the lower baseline-progenitor-exhaustion third and 1.823 $\log_2$ units in the upper third. Its continuous association with baseline progenitor-exhausted CD8 was $\rho = 0.62$ and was driven primarily by the CD8-fraction change ($\rho = 0.70$). Thus, in this representative population, cyclophosphamide generated the early CD8/Treg increase, whereas most later biomarker-dependent separation emerged after adding GVAX.

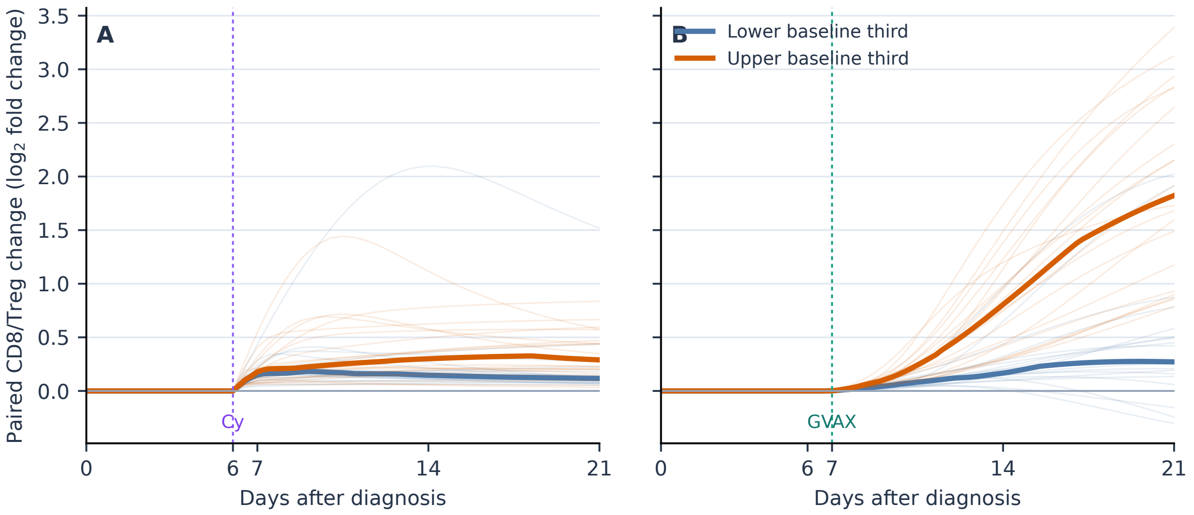


Figure S3: Cyclophosphamide-only sensitivity analysis in the representative posterior population used for the longitudinal display. (A) Paired CD8/Treg change under cyclophosphamide alone relative to untreated progression. (B) Incremental change after adding GVAX to cyclophosphamide. Thin curves show individual virtual patients and bold curves show medians for the upper and lower thirds of baseline progenitor-exhausted CD8 fraction ($n = 20$ each). The cyclophosphamide-only arm is an exploratory model counterfactual and was not calibrated to a clinical cohort.

##### S1.17.2 Baseline abundance and post-diagnosis mechanism checks

We examined whether baseline progenitor-exhausted CD8 fraction marked differences in baseline CD8 abundance. In each posterior population, we ranked that fraction and $\Delta_G$, regressed both ranks on an intercept and ranked baseline total CD8 fraction, and correlated the residuals. A second model added ranked baseline Treg fraction. We summarized the partial rank correlations across posterior draws and repeated the analysis after removing repeated patient parameter vectors within each population. We also compared baseline progenitor-exhausted fraction with the $\log_2$ ratio and the absolute difference of day-21 CD8 fractions under GVAX plus cyclophosphamide versus untreated progression (Figure S8).

We also examined which cell populations contributed to the baseline-response association. Baseline progenitor-exhausted CD8 fraction was associated with fold changes in total CD8 fraction ($\rho = 0.60$) and exhausted-CD8 fraction ($\rho = 0.73$) under GVAX plus cyclophosphamide relative to untreated progression. These coefficients are median within-population Spearman correlations across posterior draws. No tested baseline phenotype consistently predicted the Treg-fraction change.

In the existing 60-patient trajectory subset, we calculated absolute functional, progenitor-exhausted, and terminally exhausted CD8 counts, the available progenitor-niche fraction in Eq. (S70), and the local CD8 renewal gate in Eq. (S66). For the counterfactual simulations, each patient was evolved to diagnosis once with their original parameters. Every subsequent branch began from that same complete state. We changed one density parameter at a time and applied the change in all three arms: untreated progression, cyclophosphamide alone, and GVAX plus cyclophosphamide. The local CD8 renewal scale $\rho_{8,50}$ was halved or doubled.

To vary the progenitor niche without making its initial inflow gate negative, we halved or doubled unused niche space rather than the total density scale. With baseline progenitor count $P$, tumor volume $V_T$, and original density $\rho_{P,\max}$, unused space is $h = \rho_{P,\max} V_T + \varepsilon_c - P$. For factor $a \in \{1/2, 2\}$, the perturbed density was $\rho'_{P,\max} = (P + ah - \varepsilon_c)/V_T$. The four perturbations and original setting were each simulated in all three arms through day 21. We verified identical diagnosis-state species values across branches and nonnegative progenitor-niche gates at all recorded times.

For each patient and setting, we calculated the paired $\log_2$ CD8/Treg contrast and absolute CD8-count difference between GVAX plus cyclophosphamide and untreated progression. The intervention effect was the perturbed contrast minus the same patient's original contrast. We reported medians and central 80% patient ranges, separately from uncertainty across posterior populations. The original branches reproduced the saved cell-count endpoints to numerical precision. We also verified that the interventions changed the intended controls. Halving or doubling unused progenitor space changed the median initial inflow gate to approximately 0.52 or 1.85 times its original value, respectively. Figure S9 shows the paired intervention effects.

##### S1.17.3 Sensitivity to vaccine-driven tumor CD8 proliferation

We tested the vaccine-specific tumor CD8 proliferation rate $k_{8,T}^{G}$ in Eq. (S134) in the same 60 patients. Original, half-rate, and double-rate settings each began from the patient's original complete diagnosis state and were simulated under cyclophosphamide alone and GVAX plus cyclophosphamide through day 21. All other parameters and dosing schedules were unchanged. The vaccine effect was the paired $\log_2$ CD8/Treg ratio between these two arms, or their absolute CD8-count difference. We subtracted each patient's original vaccine effect from their perturbed effect before summarizing medians and central 80% patient ranges. These ranges describe patient variation within one representative posterior population. We also examined functional, progenitor-exhausted, terminally exhausted

CD8, and Treg counts. All 360 branches completed successfully with identical starting species values. Original endpoints reproduced the previous simulations to numerical precision, and changing the vaccine-specific rate left cyclophosphamide-only endpoints unchanged. Figure S11 shows the paired changes.

#### S1.18 Baseline CD8 abundance and relative immune remodeling

These analyses use the original day-21 paired treatment cohort described above. The later nivolumab mechanism comparisons use the separate confirmation cohort described in Section S1.19.

GVAX plus cyclophosphamide increased CD8/Treg balance in most virtual patients, but the size of the increase varied. We therefore asked whether differences already present at diagnosis could help explain why some patients showed greater remodeling than others. We examined seven baseline immune and stromal features, spanning T-cell composition, macrophage balance, dendritic cells, and fibrosis. Associations were calculated separately within each posterior population so that patient assignments from distinct posterior populations were not treated as independent observations. The seven baseline phenotype associations are shown together in Supplementary Figure S10. The clearest correlate of the GVAX plus low-dose cyclophosphamide contrast was the baseline progenitor-exhausted fraction of CD8 cells. Its median within-population Spearman correlation with $\Delta_G$ was 0.48 (90% posterior interval across posterior draws, 0.23–0.64), and the association was positive in all 100 posterior populations. Larger $\Delta_G$ also occurred in patients with lower baseline CD8/Treg balance ($\rho = -0.45$, $-0.64$ to $-0.19$), a larger terminally exhausted fraction ($\rho = 0.40$, 0.12–0.56), and a lower M1/M2 ratio ($\rho = -0.26$, $-0.41$ to $-0.09$). In contrast, baseline mature-cDC fraction, collagen fraction, and iCAF composition had weak, directionally inconsistent associations. Larger proportional treatment responses therefore tended to occur in tumors with lower baseline CD8/Treg balance and greater enrichment of exhausted CD8 cells.

Because these baseline features vary together, we asked whether the progenitor-exhausted fraction remained associated with treatment response after accounting for the other features. We fitted a regression using ranked values of treatment response and all 7 baseline phenotypes together. The progenitor-exhausted fraction retained the most stable association with $\Delta_G$: the median standardized coefficient was 0.31 (0.08–0.56) and was positive in 97% of posterior populations. The intervals for the adjusted terminal-exhaustion, M1/M2, cDC, collagen, and iCAF coefficients included zero. The association persisted after adjustment for the other six baseline phenotypes.

The regression accounted for baseline CD8/Treg balance but not total CD8 abundance. We therefore asked whether the progenitor-exhausted fraction marked differences in how many CD8 cells were present before treatment. Higher progenitor-exhausted fractions marked tumors with fewer CD8 cells at baseline. Accounting for baseline CD8 abundance weakened the association with CD8/Treg fold change, with similar results after also accounting for Tregs. These tumors showed larger CD8 fold changes but smaller absolute increases in CD8 fraction (Supplementary Figure S8). The larger fold changes primarily reflected lower starting CD8 abundance, rather than larger absolute CD8 gains.

We next asked when the responses of patients with high and low baseline progenitor-exhausted fractions began to diverge, and whether this occurred before or after vaccination. We followed treatment trajectories in 60 virtual patients from a representative posterior population (Figure S4). The median day-21 $\Delta_G$ was 0.51 $\log_2$ units in the lower baseline-progenitor-exhaustion third and 2.09 $\log_2$ units in the upper third. Cyclophosphamide was given on day 6 and GVAX on day 7. Simulating the same patients with cyclophosphamide alone separated the early Treg-directed cyclophosphamide effect from the later CD8-centered increment after adding GVAX (Supplementary Figure S3). Both groups showed an early increase after cyclophosphamide, while the difference between groups developed mainly after GVAX.

One possible explanation for the larger proportional responses was that tumors with fewer CD8 cells faced weaker limits on expansion. In the same representative population, we held each patient's starting state fixed and halved or doubled either the density scale governing how strongly CD8 crowding slows proliferation or the remaining capacity for progenitor-exhausted cells, changing one setting at a time. Changing these limits had little effect on the median CD8/Treg fold change, although the CD8 crowding setting altered absolute CD8 gains (Supplementary Figure S9).

We then asked how strongly vaccine-driven proliferation of tumor CD8 cells contributed to immune remodeling. We halved the proliferation rate in the same 60 virtual patients. This reduced the GVAX-associated $\log_2$ CD8/Treg contrast by a median 0.107 and reduced vaccine-added CD8 accumulation by 14.2 million cells. We also doubled the rate, which increased these measures by 0.223 and 31.3 million cells, respectively. We used cyclophosphamide alone as the control and preserved each patient's starting state. Treg counts remained nearly unchanged (Supplementary Figure S11). Changing vaccine-driven proliferation altered both CD8/Treg remodeling and absolute CD8 gains, primarily through functional CD8 cells.

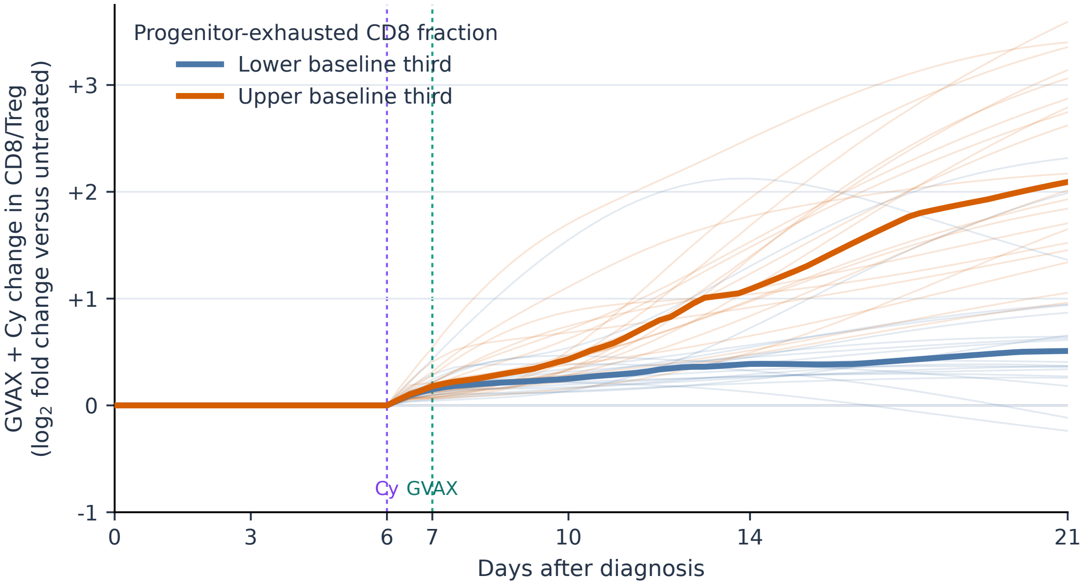


Figure S4: Longitudinal immune remodeling under GVAX plus low-dose cyclophosphamide, stratified by baseline progenitor-exhausted CD8 fraction. Thin curves show paired $\log_2$ CD8/Treg changes relative to untreated progression for individual virtual patients from one representative posterior population. Bold curves show group medians. The upper and lower baseline thirds are displayed ($n = 20$ each), with the middle third omitted for clarity. Cyclophosphamide was administered on day 6 and GVAX on day 7. The trajectories show how the association develops over time. We examined how this association varied using separate within-population analyses across all 100 posterior populations.

Although nivolumab had little effect on day-21 CD8/Treg balance in most patients, we asked whether baseline progenitor-exhausted fraction could identify patients with a larger incremental response. Baseline progenitor exhaustion was associated with the small incremental nivolumab contrast. Its adjusted coefficient for $\Delta_N$ was 0.34 (0.07–0.64), positive in 98% of posterior populations. Nevertheless, the posterior-median fraction of patients with a greater-than-20% incremental increase in CD8/Treg balance was 0%, and the 90% posterior interval extended only to 3.1%. The association tracked small changes and did not reveal a subgroup with a substantial additional CD8/Treg response to nivolumab.

#### S1.19 Matched nivolumab mechanism comparisons

The final confirmation used the same 100 fitted posterior populations, balanced across the four fitting runs, with a target of 250 selected patient slots per population. The original 60 slots were retained in their original order, and 190 additional patient vectors were sampled independently from the same population parameters with eligibility weighting and exact diagnosis screening. Numerical failures occupied slots and were not replaced. Each treatment branch began from the same complete diagnosis state for that patient. The mechanism comparisons excluded patients with a failure in any requested branch or a failed numerical control. This common mechanism cohort can therefore differ from the larger cohort passing the treatment-only comparisons.

We isolated the direct effect of PD-1 inhibition on cancer killing by using the matched Cy+GVAX PD-1 inhibitory factor only in the CD8-mediated cancer-killing rate. Other PD-1-dependent processes and all other state variables remained dynamic. In a separate test, we used the matched Cy+GVAX available-space factor in all four routes from functional to progenitor-exhausted CD8 cells. This prevented changes in pool occupancy from altering that component of entry. The other factors controlling entry remained dynamic. Both settings were simulated under Cy+GVAX and added nivolumab, with Cy+GVAX self-replays as numerical controls. Neither test changed the fitted parameters or the patient's starting state.

Time-averaged functional CD8 counts and killing rates were calculated by integrating each quantity from diagnosis to day 90 and dividing by 90 days. The killing-rate readout was CD8-mediated cancer death per live cancer cell. We calculated percentage effects within matched patients, took the median within each fitted population, and summarized those medians across populations. Exhausted-CD8 counts combined progenitor-exhausted and terminally exhausted model states. These states do not distinguish PD-1/EOMES marker combinations. Cancer-cell percentage effects were undefined when the control contained fewer than one live cancer cell. Supplementary Table S11 uses the same passing mechanism cohort for the reference and held-factor comparisons.

##### S1.19.1 Replacement helps maintain the exhausted CD8 pool

Nivolumab also acts on CD8 exhaustion in the model by returning progenitor-exhausted cells to a functional state. We therefore asked why this action produced only a small reduction in exhausted-cell numbers. One possibility was that other CD8 cells entered the exhausted pool and replaced those leaving it. Moving cells out of the progenitor-exhausted pool opens space for other functional CD8 cells to become progenitor-exhausted. We prevented this increase in available space from speeding up replacement, while keeping nivolumab's other effects active. The typical day-90 reduction in exhausted-CD8 counts increased from 4.0% to 9.7%, while the cancer benefit remained nearly unchanged (Supplementary Table S11). The replacement feedback therefore helped maintain the exhausted pool, while the killing route drove most of the cancer benefit.

#### S1.20 Collagen, immune access and cancer growth

The stromal comparisons used the same posterior selection, 250-slot target and paired diagnosis states described in Section S1.19. Each question retained patients passing its requested branches and numerical controls. We halved collagen production under Cy alone and Cy+GVAX, retaining the original doses and timing through day 90. To isolate collagen's direct growth restraint, we held only its multiplier of cancer-growth capacity at the trajectory from the same patient's original simulation under the same drug arm. Collagen mass, immune-access and stiffness effects, and all other contributors to growth capacity remained dynamic. Original-trajectory self-replays provided numerical controls. We compared tumor volume and live cancer cells separately, and calculated the added-GVAX cancer effect within each collagen setting.

To distinguish physical matrix effects from CXCL12-mediated exclusion, we also reduced production from both modeled CXCL12 sources by 90%, alone and with halved collagen production, under both drug arms. These production changes specify mechanism tests rather than equivalent drug doses. Effects were calculated within matched patients, summarized by the median within each population, and then summarized across the 100 fitted populations. Cancer-cell percentage changes were undefined when the control contained fewer than one live cancer cell. Full day-90 contrasts are reported in Supplementary Table S12.

We asked whether reducing CXCL12 production added cancer control beyond collagen reduction. Under Cy+GVAX, CXCL12 reduction alone produced a typical 0.09% decrease in cancer cells at day 90. Adding it to halved collagen production produced a further 0.10% decrease relative to collagen reduction alone. Relieving CXCL12-mediated exclusion therefore provided a small additional benefit in these simulations.

#### S1.21 Fibroblast-state and growth-support tests

Equation (S28) represents CAF support as an additive, subtype-weighted contribution to cancer-growth capacity, followed by collagen-dependent attenuation. The overall support scale is informed by the stellate-cell co-injection submodel evidence. The relative subtype weights instead have priors based on their structural, inflammatory and antigen-presenting roles. Those roles motivate an allocation of support among states, but do not directly measure subtype-specific effects on cancer growth capacity. The coefficients vary during inference. The state-shift and held-support comparisons examine the consequences of this model representation.

The CAF comparisons used the same posterior selection, 250-slot target, paired diagnosis states and numerical screening described in Section S1.19, retaining a common passing cohort for question 4. To shift toward iCAFs, we doubled the myCAF-to-iCAF transition rate and halved the iCAF-to-myCAF rate. The reverse shift used the reciprocal multipliers. A separate intervention quadrupled the death coefficients for all three activated CAF states. These settings were mechanism perturbations, not matched drug doses, and were tested under Cy alone and Cy+GVAX with the original doses and timing through day 90.

To test whether altered growth support contributed to the iCAF-directed effect, we held only the additive CAF contribution to cancer-growth capacity at its trajectory from the same patient's original simulation in the same drug arm. CAF states, collagen's growth-capacity multiplier, vascular effects and immune processes remained dynamic. Original and self-replay branches provided numerical controls. We calculated paired patient percentage effects and summarized patient medians across the 100 fitted populations. Cancer percentages were undefined when the control contained fewer than one live cancer cell. Supplementary Table S13 reports the day-90 cancer effects and changes in collagen, CXCL12 and CAF growth support. The growth-support readout in the free state shifts is the CAF component of cancer-growth capacity, rather than total capacity or cancer proliferation rate.

##### S1.22 Macrophage recruitment and state tests

The macrophage comparisons used the same posterior selection, 250-slot target, paired diagnosis states and numerical screening described in Section S1.19, retaining a common passing cohort for question 5. We reduced the macrophage recruitment coefficient to 10% of its original value or multiplied the M2-to-M1 transition coefficient by four. Both interventions were tested under Cy alone and Cy+GVAX with the original doses and timing through day 90. Their strengths were not matched to a common achieved cell count or drug exposure.

As described in Section S1.8, recruitment supplies the M1 state, with subsequent transitions between M1 and M2. The model assigns direct cancer-cell phagocytosis to M1 macrophages and suppressive mediator production to M2 macrophages. These features explain why recruitment and state interventions need not have the same cancer effect. The interventions left these equations unchanged and allowed collagen turnover, cytokines and other immune processes to evolve. We calculated paired patient percentage changes, summarized patient medians within each population, and then summarized those medians across the 100 fitted populations. Cancer-cell percentages were undefined when the control contained fewer than one live cancer cell. Supplementary Table S14 reports cancer effects and changes in M1, M2 and collagen. These joint changes were not separate pathway interventions and do not establish how much of the cancer effect comes from direct killing, suppression or matrix turnover.

##### S1.23 Interventions and the added benefit of vaccination

The collagen, CXCL12, CAF and macrophage experiments each crossed mechanism changes with Cy alone and Cy+GVAX. We compared an intervention with the original model within each drug arm, then compared Cy+GVAX with Cy alone within each mechanism setting. The first comparison measures the effect of changing the mechanism under a fixed drug regimen. The second measures the additional effect of GVAX with that mechanism setting in place. Cy alone includes cyclophosphamide and is not an untreated condition. All comparisons used the same diagnosis states and each question's common passing cohort.

For each comparison, cancer-cell percentage effects were calculated within patients, then summarized by their median within each fitted population and across the 100 populations. Supplementary Table S15 places the day-90 intervention effects and added-GVAX effects together. These estimates describe the treatment benefit within each condition. A difference between the reported posterior medians is not a median patient-level interaction. Relative cancer effects also use the Cy-arm burden in the corresponding mechanism setting as their denominator, which changes when that intervention alters cancer growth.

We defined the interaction as a change in the size of the vaccine effect: does a mechanism intervention make the percentage reduction from adding GVAX larger or smaller? We calculated this change within each patient. For each mechanism setting, the vaccine benefit was the percentage reduction in cancer cells under Cy+GVAX relative to Cy alone. We subtracted that patient's original-setting benefit from the benefit with the intervention, then summarized these paired differences within each population and across populations. Both Cy controls had to contain at least one live cancer cell for the paired percentage change to be defined. Positive values indicate an increased percentage reduction from vaccination. This relative-effect interaction uses the Cy burden in each setting as its denominator. An absolute cancer-cell difference-in-differences was calculated separately, retaining the distinction between relative and additive effects.

##### S1.24 Posterior reconstruction and parameter-learning summaries

To relate the reduced calibration coordinates back to individual biological parameters, we reconstructed full population centers and widths before calculating the learning summaries below.

The posterior archives retain the 20 center and 12 log-width coordinates in the sensitivity bases. For each reported posterior draw, omitted coordinates were sampled and conditioned on the observed summary vector under the same linear approximation used to propagate omitted-direction uncertainty in the likelihood. Let $\boldsymbol{B}_\mu$ and $\boldsymbol{B}_\omega$ denote the two retained bases, $\boldsymbol{P}_\mu = \boldsymbol{I} - \boldsymbol{B}_\mu \boldsymbol{B}_\mu^{\mathsf{T}}$ and $\boldsymbol{P}_\omega$ the corresponding orthogonal projector, and $\boldsymbol{J}$ the standardized Jacobian of the 93 calibration statistics. An independent standard-normal omitted draw was projected through $\mathrm{blockdiag}(\boldsymbol{P}_\mu, \boldsymbol{P}_\omega)$ and updated by the linear-Gaussian conditional using the finite-cohort covariance. This reconstruction propagates uncertainty outside the retained sensitivity subspace rather than setting every omitted coordinate to its prior mean.

For each nonasserted parameter $j$, center and log-width coordinates were standardized by their marginal priors,

$$d_{\mu j} = \frac{\mu_j - \mu_{0j}}{\sqrt{\Sigma_{\mu,jj}}}, \qquad d_{\omega j} = \frac{\log \omega_j - \log \omega_{0j}}{\sqrt{\Sigma_{\omega,jj}}}, \tag{S172}$$

$$C_{\mu j} = 1 - \mathrm{Var}_{\mathrm{post}}(d_{\mu j}), \qquad C_{\omega j} = 1 - \mathrm{Var}_{\mathrm{post}}(d_{\omega j}). \tag{S173}$$

Because each standardized marginal prior variance is one, $C$ is the fractional variance contraction; $C < 0$ denotes posterior expansion. The more directly interpretable width factor is

$$F_{\omega j} = \frac{\omega_j}{\omega_{0j}} = \exp(\log \omega_j - \log \omega_{0j}). \tag{S174}$$

The analysis used 25 deterministically spaced posterior draws from each of the four independent sampler runs and one reproducibly seeded omitted-coordinate reconstruction per draw. We ranked center and width coordinates separately by $|\operatorname{E}_{\mathrm{post}} d| + \max(C, 0)$. The main-text figure shows six of each, and Figure S5 shows ten of each. Supplementary Table S4 reports all 218 estimated parameters; asserted initial tumor diameter is omitted because neither its center nor width was fitted.

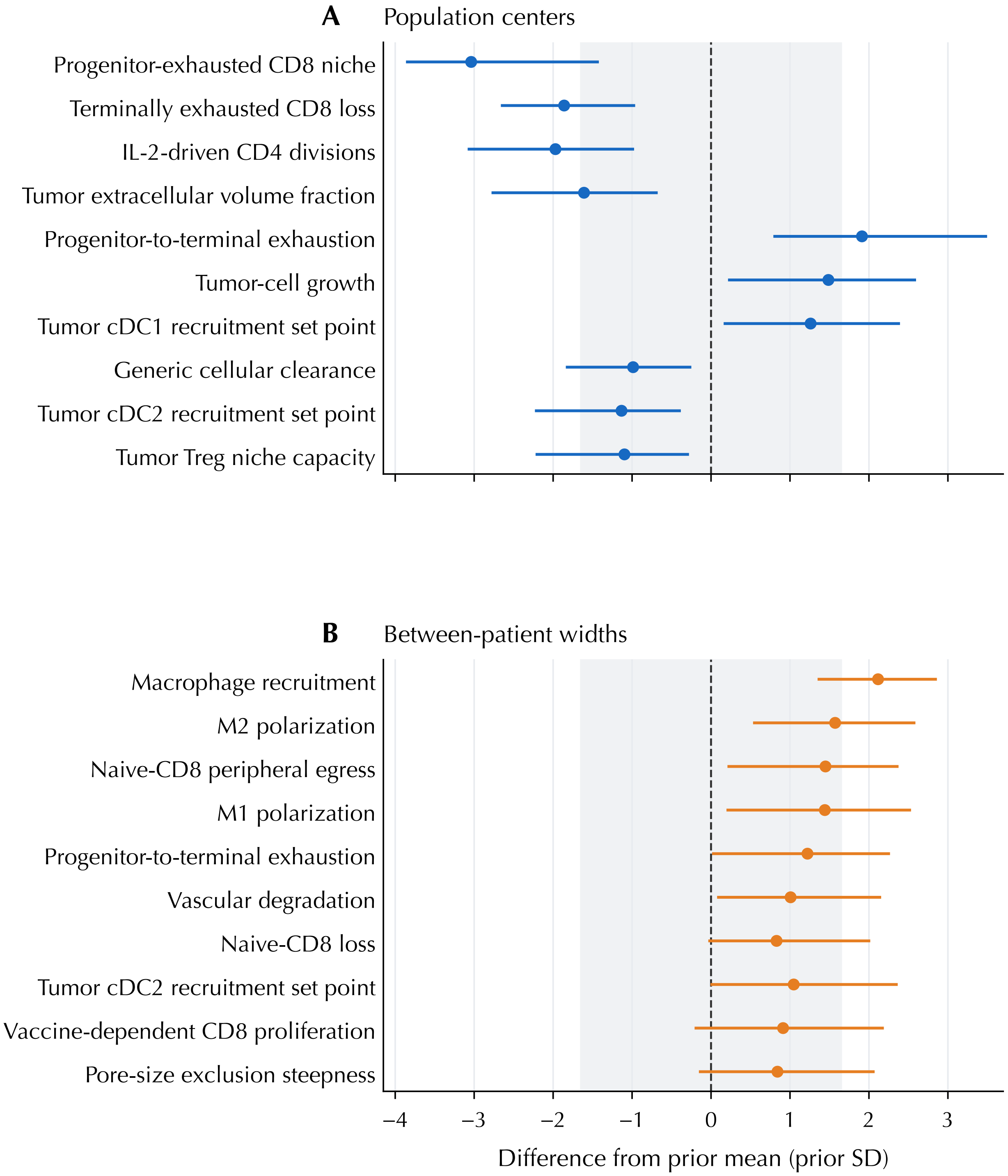



Figure S5: Extended prior-to-posterior parameter-learning display. The ten highest-ranked coordinates are shown for (A) population centers and (B) between-patient log widths. Ranking uses the absolute posterior mean shift plus nonnegative variance contraction. Coordinates are centered and scaled by their marginal prior standard deviations. Points and bars show posterior medians and 90% intervals. The gray band is the marginal prior 90% interval, and the dashed line is the prior mean.

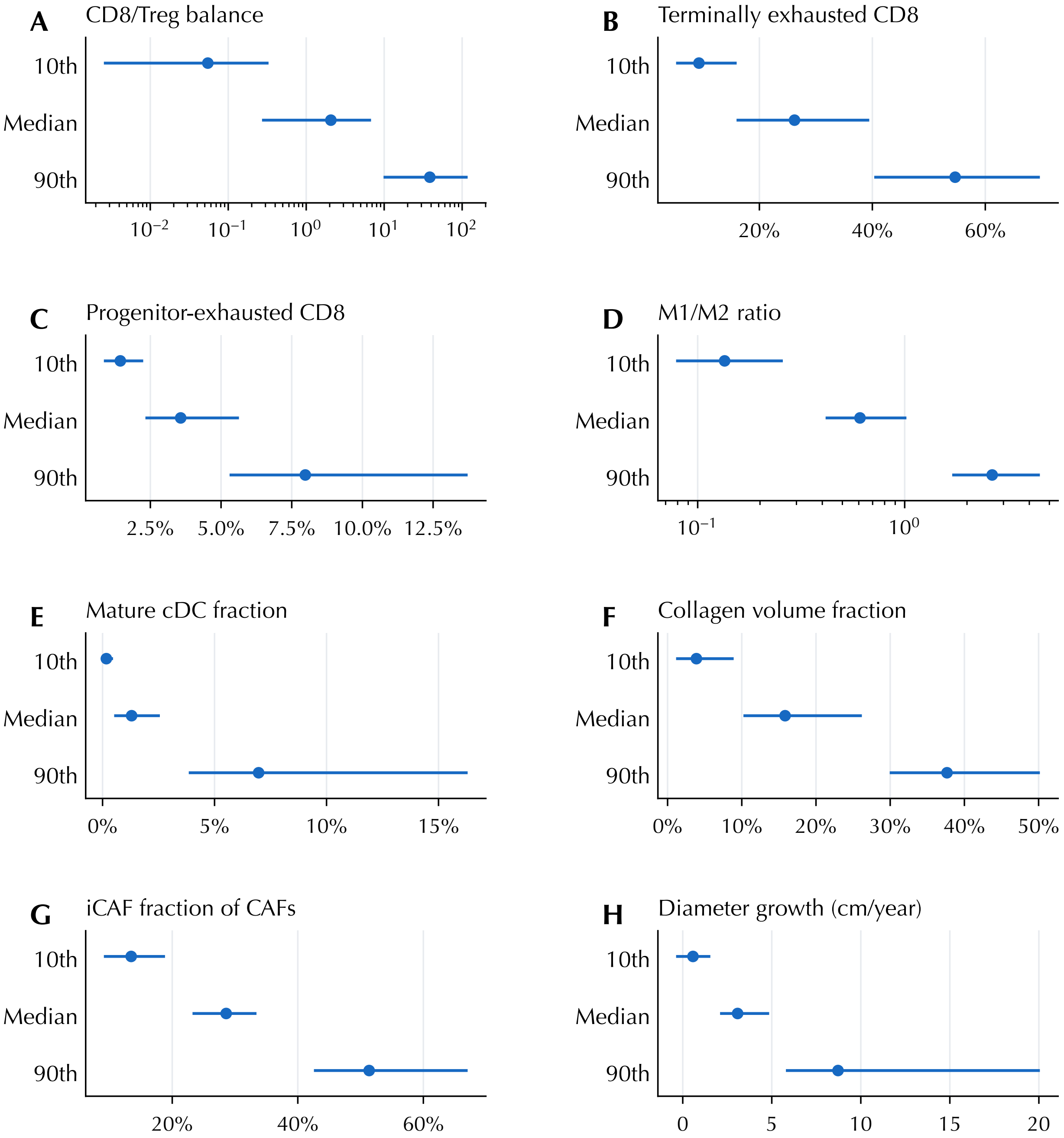


Figure S6: Extended baseline biological heterogeneity display. Immune, myeloid, and stromal features are evaluated at untreated diagnosis (day 0), and diameter growth is calculated through day 90 without treatment. Each row is a patient-level quantile within a posterior population. Points and bars show the posterior median and 90% posterior interval of that quantile. Patients are summarized separately within each posterior population. CAF, cancer-associated fibroblast; cDC, conventional dendritic cell.

Table S1: Calibration statistics outside their 90% posterior-predictive intervals. The index matches the calibration-statistic axis in the main-text fit assessment. All nine belong to diagnosis-time cohorts. The observed percentile locates the reported statistic in its predictive distribution, rather than describing a patient-level quantile. Values below 5% indicate model overprediction and values above 95% indicate model underprediction. SE, standard error; SD, standard deviation; IQR, interquartile range.

| Index | Study | Measurement | Statistic | Observed percentile (%) |
|---:|---|---|---|---:|
| 6 | Delitto 2015 | VEGF concentration | SE | 96.64 |
| 10 | Freed-Pastor 2021 | Progenitor-exhausted CD8 fraction | 25th percentile | 0.36 |
| 11 | Freed-Pastor 2021 | Progenitor-exhausted CD8 fraction | Median | 4.26 |
| 14 | Ghassemzadeh 2017 | IL-6 concentration | IQR | 0.61 |
| 15 | Ghassemzadeh 2017 | CCL2 concentration | Median | 4.03 |
| 17 | Golesworthy 2022 | CD8/Treg ratio | Mean | 3.20 |
| 20 | Jansen 2021 | CD8 density | SE | 2.16 |
| 25 | Li 2022 | CD8 fraction | 75th percentile | 1.27 |
| 52 | Xu 2017 | Collagen fraction | SD | 0.38 |

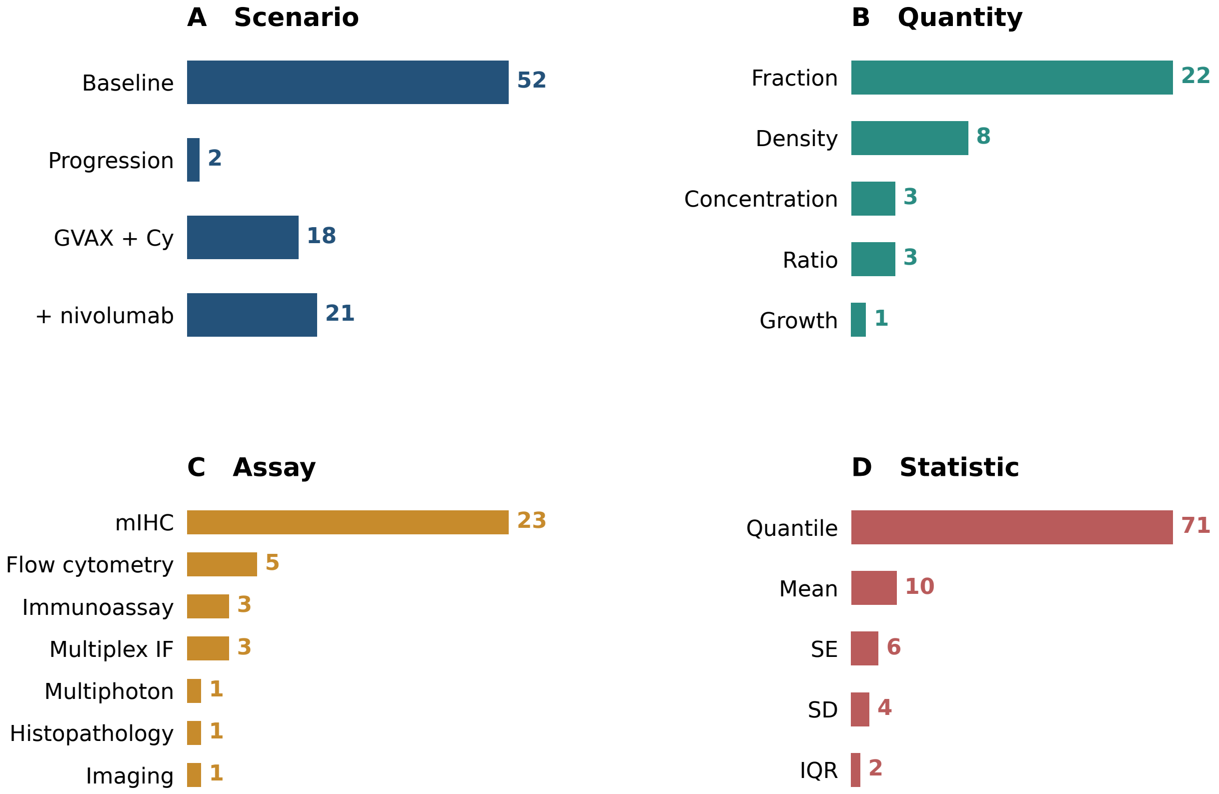


Figure S7: Composition of the whole-model calibration dataset. (A) Statistic rows by scenario. Targets by (B) quantity and (C) assay. (D) Reported summary types. Counts summarize the calibration dataset. Cy, cyclophosphamide; mIHC, multiplex immunohistochemistry; IQR, interquartile range; SD, standard deviation; SE, standard error.

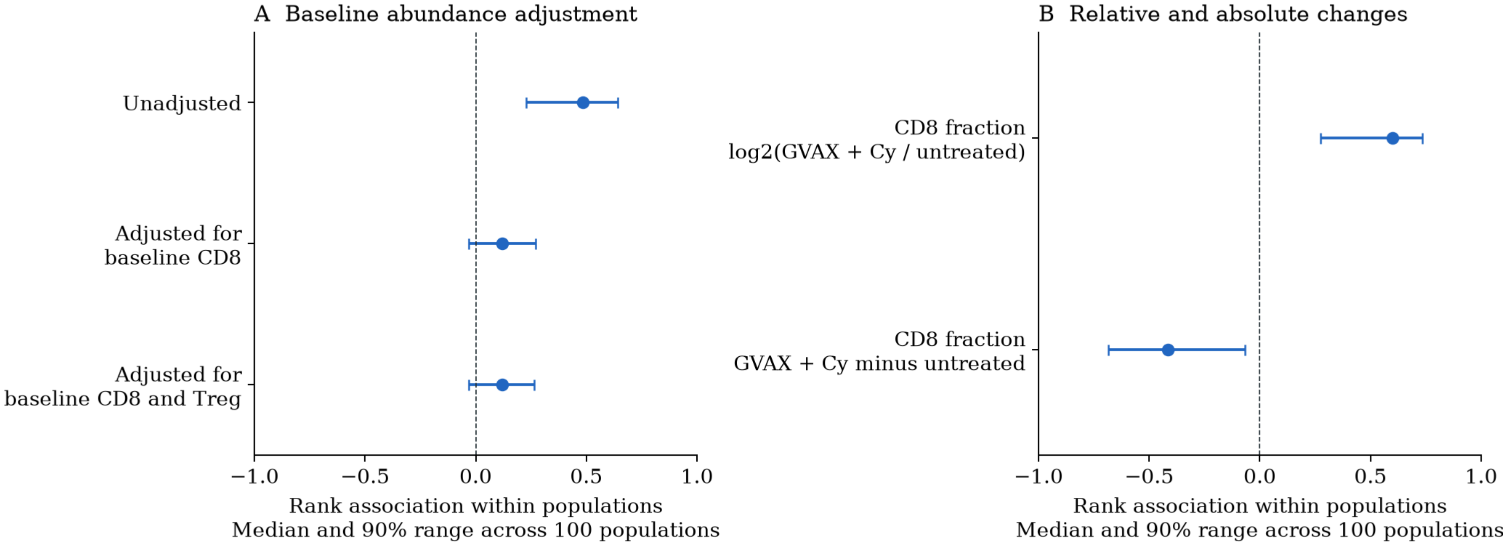


Figure S8: Baseline abundance and the scale of immune remodeling. (A) Association of diagnosis-time progenitor-exhausted CD8 fraction with $\Delta_G$ before and after adjustment for baseline CD8 and Treg fractions. Points and bars show the median and central 90% range of within-population rank correlations across 100 posterior populations. Adjusted estimates are partial rank correlations. (B) Association of the same baseline phenotype with relative and absolute changes in CD8 fraction under GVAX plus cyclophosphamide versus untreated progression.

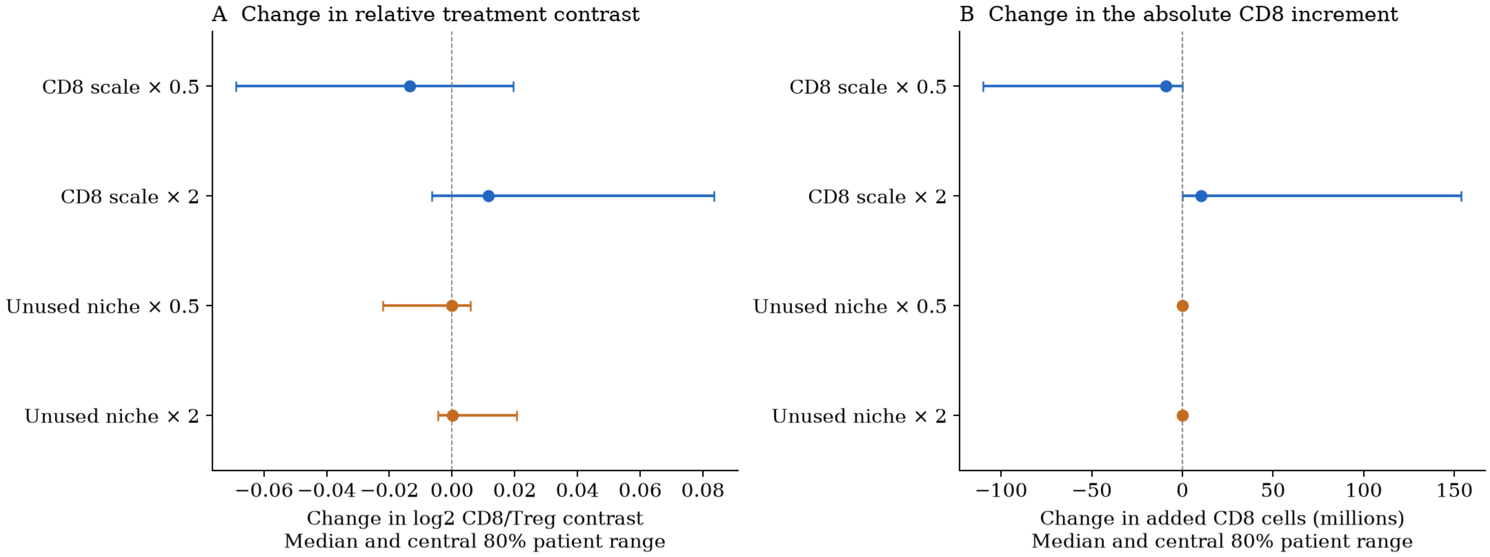


Figure S9: Post-diagnosis perturbations in 60 patients from one representative population. Each simulation begins from the same diagnosis state. We halve or double either the CD8 density at which local proliferation slows or the remaining capacity for progenitor-exhausted cells. (A) Perturbed minus original $\log_2$ CD8/Treg contrast. (B) Corresponding change in the absolute CD8-count increment. Both compare GVAX plus cyclophosphamide with untreated progression. Points and bars show medians and central 80% patient ranges.

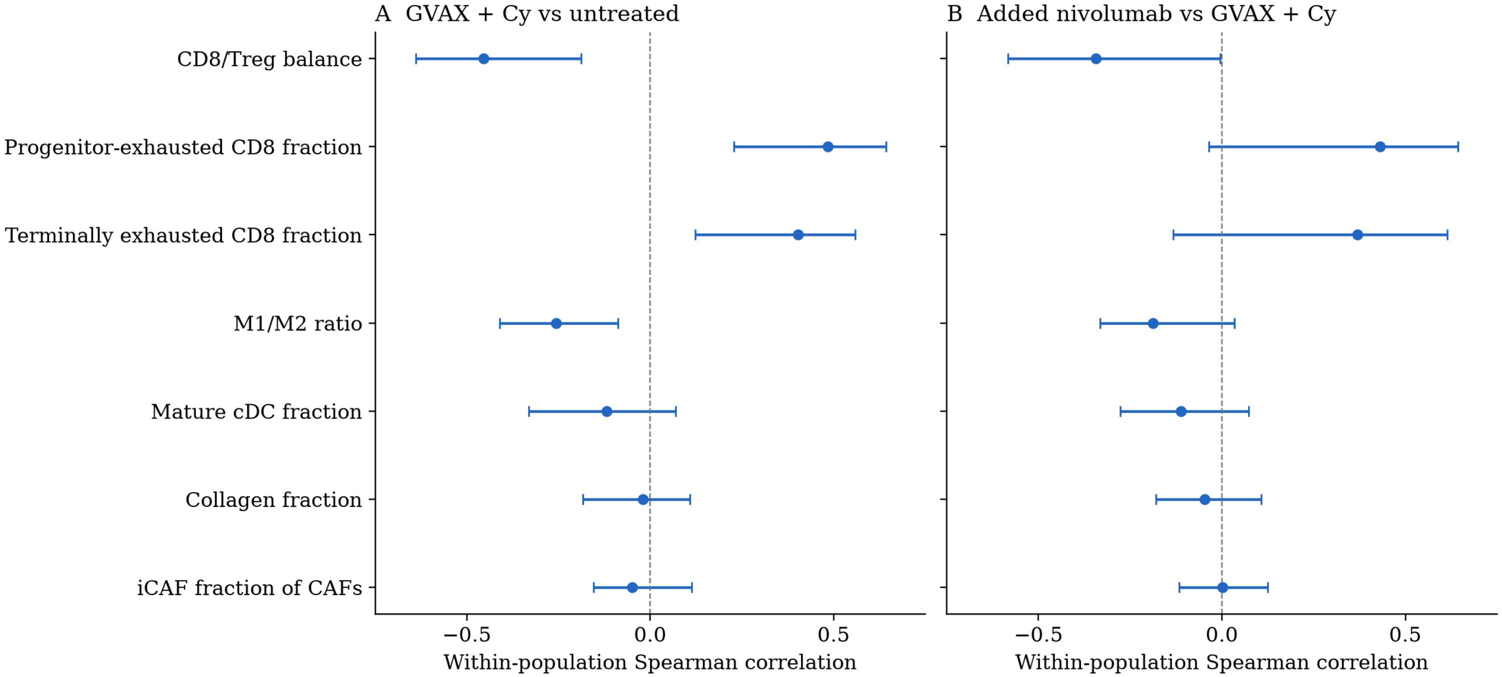


Figure S10: Baseline immune and stromal phenotypes associated with paired day-21 CD8/Treg remodeling. (A) GVAX plus cyclophosphamide versus untreated progression. (B) Added nivolumab versus GVAX plus cyclophosphamide. Points and bars show the median and central 90% range of within-population Spearman correlations across 100 posterior populations. Positive values indicate a larger paired $\log_2$ CD8/Treg contrast at higher baseline values of the indicated phenotype. These are unadjusted associations. Supplementary Figure S8 examines the contribution of baseline CD8 abundance to the progenitor-exhausted fraction association.

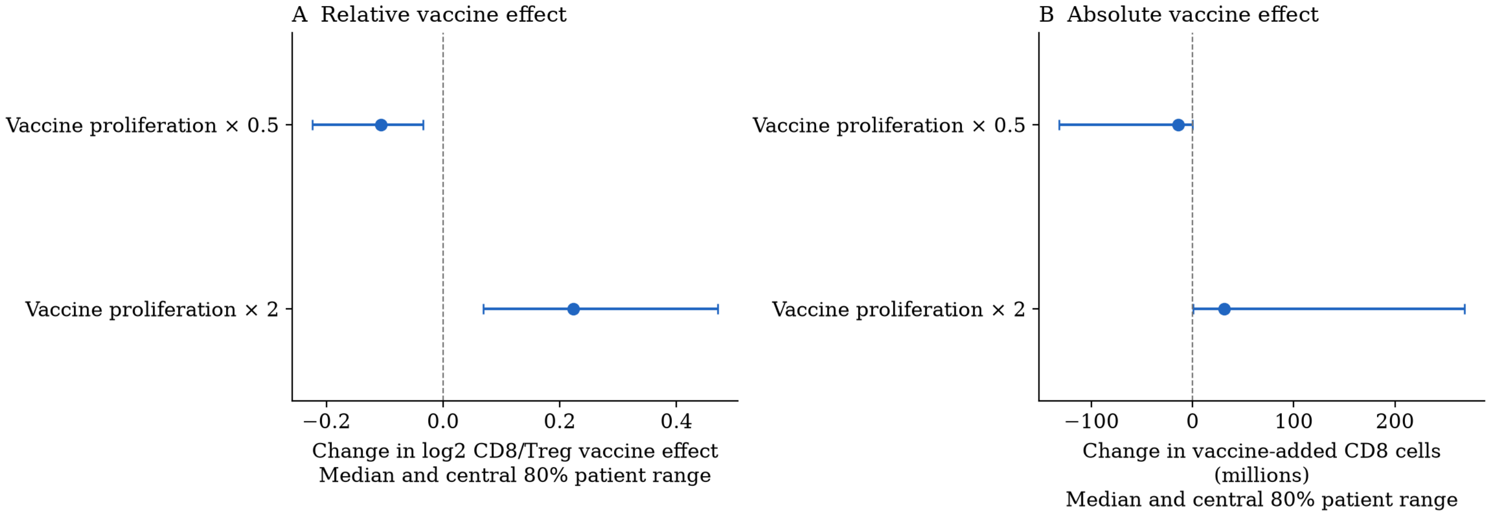


Figure S11: Sensitivity of the vaccine effect to tumor CD8 proliferation in 60 patients from one representative posterior population. The vaccine-specific proliferation rate is halved or doubled while starting cell counts and all other parameters remain fixed. The vaccine effect compares GVAX plus cyclophosphamide with cyclophosphamide alone at day 21. (A) Perturbed minus original $\log_2$ CD8/Treg vaccine effect. (B) Corresponding change in the vaccine-added total CD8 count. Points and bars show medians and central 80% patient ranges.

Table S2: Complete whole-model calibration evidence. Each row is one source-reported statistic used in calibration; target and cohort identifiers match the machine-readable dataset. Values are shown in each target's natural calibration units. $n$, cohort sample size; Q, quantile; B, untreated baseline; P, untreated progression; G, GVAX plus cyclophosphamide; G+N, GVAX plus cyclophosphamide and nivolumab.

| # | Scenario | Target | Cohort | $n$ | Statistic | Value | Units | Source |
|---|---|---|---|---|---|---|---|---|
| 1 | B | apc_maturation_ratio | liudahl2021 | 113 | $Q_{0.5}$ | 0.0142857 | – | Liudahl et al. (2021) |
| 2 | B | cd8_density_baseline_jansen2021_dog1neg | jansen2021_dog1_neg | 368 | Mean | 227.7 | cells/$mm^2$ | Jansen et al. (2021) |
| 3 | B | cd8_density_baseline_jansen2021_dog1neg | jansen2021_dog1_neg | 368 | SE | 15 | cells/$mm^2$ | Jansen et al. (2021) |
| 4 | B | cd8_density_baseline_jansen2021_dog1pos | jansen2021_dog1_pos | 76 | Mean | 220.1 | cells/$mm^2$ | Jansen et al. (2021) |
| 5 | B | cd8_density_baseline_jansen2021_dog1pos | jansen2021_dog1_pos | 76 | SE | 33 | cells/$mm^2$ | Jansen et al. (2021) |
| 6 | B | cd8_exhausted_fraction_shen2017 | shen2017_pd1 | 94 | Mean | 0.3062 | – | Shen et al. (2017) |
| 7 | B | cd8_exhausted_fraction_shen2017 | shen2017_pd1 | 94 | SD | 0.168 | – | Shen et al. (2017) |
| 8 | B | cd8_pct_baseline_li2022 | li2022_baseline | 16 | $Q_{0.25}$ | 0.008935 | – | Li et al. (2022) |
| 9 | B | cd8_pct_baseline_li2022 | li2022_baseline | 16 | $Q_{0.5}$ | 0.017095 | – | Li et al. (2022) |
| 10 | B | cd8_pct_baseline_li2022 | li2022_baseline | 16 | $Q_{0.75}$ | 0.028945 | – | Li et al. (2022) |
| 11 | B | cd8_terminal_exhausted_fraction_freedpastor2021 | freed_pastor2021_cd8_terminal | 8 | $Q_{0.25}$ | 0.1966 | – | Freed-Pastor et al. (2021) |
| 12 | B | cd8_terminal_exhausted_fraction_freedpastor2021 | freed_pastor2021_cd8_terminal | 8 | $Q_{0.5}$ | 0.2337 | – | Freed-Pastor et al. (2021) |
| 13 | B | cd8_terminal_exhausted_fraction_freedpastor2021 | freed_pastor2021_cd8_terminal | 8 | $Q_{0.75}$ | 0.3776 | – | Freed-Pastor et al. (2021) |
| 14 | B | cd8_tpex_fraction_freedpastor2021 | freed_pastor2021_cd8_tpex | 9 | $Q_{0.25}$ | 0.01 | – | Freed-Pastor et al. (2021) |
| 15 | B | cd8_tpex_fraction_freedpastor2021 | freed_pastor2021_cd8_tpex | 9 | $Q_{0.5}$ | 0.02 | – | Freed-Pastor et al. (2021) |
| 16 | B | cd8_tpex_fraction_freedpastor2021 | freed_pastor2021_cd8_tpex | 9 | $Q_{0.75}$ | 0.05 | – | Freed-Pastor et al. (2021) |
| 17 | B | cd8_treg_ratio_golesworthy2022 | golesworthy2022_hrd | 166 | Mean | 9.8 | – | Golesworthy et al. (2022) |
| 18 | B | cd8_treg_ratio_golesworthy2022 | golesworthy2022_hrd | 166 | SD | 23.8 | – | Golesworthy et al. (2022) |
| 19 | B | cdc1_density_baseline | plesca2022_dc | 40 | Mean | 9.84 | cells/$mm^2$ | Plesca et al. (2022) |
| 20 | B | cdc1_density_baseline | plesca2022_dc | 40 | SE | 1.16 | cells/$mm^2$ | Plesca et al. (2022) |
| 21 | B | cdc2_density_baseline | plesca2022_dc | 40 | Mean | 2.98 | cells/$mm^2$ | Plesca et al. (2022) |
| 22 | B | cdc2_density_baseline | plesca2022_dc | 40 | SE | 0.597 | cells/$mm^2$ | Plesca et al. (2022) |
| 23 | B | collagen1_protein_level | xu2017_mpm | 8 | Mean | 0.2085 | – | Xu et al. (2017) |
| 24 | B | collagen1_protein_level | xu2017_mpm | 8 | SD | 0.045 | – | Xu et al. (2017) |
| 25 | B | icaf_fraction_of_caf | ogawa2021_stroma | 215 | $Q_{0.5}$ | 0.283372 | – | Ogawa et al. (2021) |
| 26 | B | m1_m2_ratio | costa2022_neoadjuvant | 30 | $Q_{0.025}$ | 0.0712913 | – | Dias Costa et al. (2022) |

Continued on next page

Table S2: Complete whole-model calibration evidence (continued).

| # | Scenario | Target | Cohort | $n$ | Statistic | Value | Units | Source |
|---|---|---|---|---|---|---|---|---|
| 27 | B | m1_m2_ratio | costa2022_neoadjuvant | 30 | $Q_{0.5}$ | 0.518045 | – | Dias Costa et al. (2022) |
| 28 | B | m1_m2_ratio | costa2022_neoadjuvant | 30 | $Q_{0.975}$ | 3.72191 | – | Dias Costa et al. (2022) |
| 29 | B | pdac_peripheral_blood_total_cd8_preoperative_sierzega2016_pooled | sierzega2016_pooled | 54 | $Q_{0.25}$ | 247.741 | cells/$\mu$L | Sierzega et al. (2016) |
| 30 | B | pdac_peripheral_blood_total_cd8_preoperative_sierzega2016_pooled | sierzega2016_pooled | 54 | $Q_{0.5}$ | 357.055 | cells/$\mu$L | Sierzega et al. (2016) |
| 31 | B | pdac_peripheral_blood_total_cd8_preoperative_sierzega2016_pooled | sierzega2016_pooled | 54 | $Q_{0.75}$ | 582.213 | cells/$\mu$L | Sierzega et al. (2016) |
| 32 | B | pdac_tumor_ccl2_mcp1_concentration_ghassemzadeh2017 | ghassemzadeh2017 | 12 | $Q_{0.5}$ | 1.22485 | nM | Ghassem-Zadeh et al. (2017) |
| 33 | B | pdac_tumor_ccl2_mcp1_concentration_ghassemzadeh2017 | ghassemzadeh2017 | 12 | IQR | 2.50151 | nM | Ghassem-Zadeh et al. (2017) |
| 34 | B | PDAC_VT_IL6_tumor_tissue_diagnosis_GhassemZadeh2017 | ghassemzadeh2017 | 12 | $Q_{0.5}$ | 0.117115 | nM | Ghassem-Zadeh et al. (2017) |
| 35 | B | PDAC_VT_IL6_tumor_tissue_diagnosis_GhassemZadeh2017 | ghassemzadeh2017 | 12 | IQR | 0.211788 | nM | Ghassem-Zadeh et al. (2017) |
| 36 | B | stromal_fraction | bengtsson2026_tsp | 142 | $Q_{0.5}$ | 0.661 | – | Bengtsson et al. (2026) |
| 37 | B | tam_density | liudahl2021 | 113 | $Q_{0.25}$ | 46 | cells/mm$^2$ | Liudahl et al. (2021) |
| 38 | B | tam_density | liudahl2021 | 113 | $Q_{0.5}$ | 100 | cells/mm$^2$ | Liudahl et al. (2021) |
| 39 | B | tam_density | liudahl2021 | 113 | $Q_{0.75}$ | 186 | cells/mm$^2$ | Liudahl et al. (2021) |
| 40 | B | th0_density_baseline | liudahl2021 | 113 | $Q_{0.25}$ | 34 | cells/mm$^2$ | Liudahl et al. (2021) |
| 41 | B | th0_density_baseline | liudahl2021 | 113 | $Q_{0.5}$ | 77 | cells/mm$^2$ | Liudahl et al. (2021) |
| 42 | B | th0_density_baseline | liudahl2021 | 113 | $Q_{0.75}$ | 134 | cells/mm$^2$ | Liudahl et al. (2021) |
| 43 | B | th_exhausted_fraction | shibuya2014 | 11 | Mean | 0.75 | – | Shibuya et al. (2014) |
| 44 | B | th_exhausted_fraction | shibuya2014 | 11 | SE | 0.05 | – | Shibuya et al. (2014) |
| 45 | B | treg_density_baseline | liudahl2021 | 113 | $Q_{0.25}$ | 5 | cells/mm$^2$ | Liudahl et al. (2021) |
| 46 | B | treg_density_baseline | liudahl2021 | 113 | $Q_{0.5}$ | 14 | cells/mm$^2$ | Liudahl et al. (2021) |
| 47 | B | treg_density_baseline | liudahl2021 | 113 | $Q_{0.75}$ | 26 | cells/mm$^2$ | Liudahl et al. (2021) |
| 48 | B | treg_fraction_cd4_pearce2023 | pearce2023_cytof | 10 | $Q_{0.25}$ | 0.101 | – | Pearce et al. (2023) |
| 49 | B | treg_fraction_cd4_pearce2023 | pearce2023_cytof | 10 | $Q_{0.5}$ | 0.166 | – | Pearce et al. (2023) |
| 50 | B | treg_fraction_cd4_pearce2023 | pearce2023_cytof | 10 | $Q_{0.75}$ | 0.198 | – | Pearce et al. (2023) |
| 51 | B | vegf_tissue_concentration | delitto2015_milieu | 36 | Mean | 252 | pg/mg | Delitto et al. (2015) |
| 52 | B | vegf_tissue_concentration | delitto2015_milieu | 36 | SE | 59 | pg/mg | Delitto et al. (2015) |
| 53 | P | tumor_diameter_growth | ahn2017_tvdt | 100 | Mean | 4.2 | cm/year | Ahn et al. (2016) |
| 54 | P | tumor_diameter_growth | ahn2017_tvdt | 100 | SD | 3.8 | cm/year | Ahn et al. (2016) |
| 55 | G | cd4_pct_nonLA_gvax_d21 | li2022_arm_a | 9 | $Q_{0.25}$ | 0.0432 | – | Li et al. (2022) |
| 56 | G | cd4_pct_nonLA_gvax_d21 | li2022_arm_a | 9 | $Q_{0.5}$ | 0.0549 | – | Li et al. (2022) |
| 57 | G | cd4_pct_nonLA_gvax_d21 | li2022_arm_a | 9 | $Q_{0.75}$ | 0.0609 | – | Li et al. (2022) |
| 58 | G | cd8_pct_nonLA_gvax_d21 | li2022_arm_a | 9 | $Q_{0.25}$ | 0.0232 | – | Li et al. (2022) |
| 59 | G | cd8_pct_nonLA_gvax_d21 | li2022_arm_a | 9 | $Q_{0.5}$ | 0.0804 | – | Li et al. (2022) |
| 60 | G | cd8_pct_nonLA_gvax_d21 | li2022_arm_a | 9 | $Q_{0.75}$ | 0.1022 | – | Li et al. (2022) |
| 61 | G | cd8exh_pct_nonLA_gvax_d21 | li2022_arm_a | 9 | $Q_{0.25}$ | 0.0041 | – | Li et al. (2022) |

Continued on next page

Table S2: Complete whole-model calibration evidence (continued).

| # | Scenario | Target | Cohort | $n$ | Statistic | Value | Units | Source |
|---|---|---|---|---|---|---|---|---|
| 62 | G | cd8exh_pct_nonLA_gvax_d21 | li2022_arm_a | 9 | $Q_{0.5}$ | 0.0057 | – | Li et al. (2022) |
| 63 | G | cd8exh_pct_nonLA_gvax_d21 | li2022_arm_a | 9 | $Q_{0.75}$ | 0.0091 | – | Li et al. (2022) |
| 64 | G | m1tam_pct_nonLA_gvax_d21 | li2022_arm_a | 9 | $Q_{0.25}$ | 0.0014 | – | Li et al. (2022) |
| 65 | G | m1tam_pct_nonLA_gvax_d21 | li2022_arm_a | 9 | $Q_{0.5}$ | 0.0053 | – | Li et al. (2022) |
| 66 | G | m1tam_pct_nonLA_gvax_d21 | li2022_arm_a | 9 | $Q_{0.75}$ | 0.0097 | – | Li et al. (2022) |
| 67 | G | m2tam_pct_nonLA_gvax_d21 | li2022_arm_a | 9 | $Q_{0.25}$ | 0.0048 | – | Li et al. (2022) |
| 68 | G | m2tam_pct_nonLA_gvax_d21 | li2022_arm_a | 9 | $Q_{0.5}$ | 0.0074 | – | Li et al. (2022) |
| 69 | G | m2tam_pct_nonLA_gvax_d21 | li2022_arm_a | 9 | $Q_{0.75}$ | 0.0111 | – | Li et al. (2022) |
| 70 | G | treg_pct_nonLA_gvax_d21 | li2022_arm_a | 9 | $Q_{0.25}$ | 0.0034 | – | Li et al. (2022) |
| 71 | G | treg_pct_nonLA_gvax_d21 | li2022_arm_a | 9 | $Q_{0.5}$ | 0.0059 | – | Li et al. (2022) |
| 72 | G | treg_pct_nonLA_gvax_d21 | li2022_arm_a | 9 | $Q_{0.75}$ | 0.0114 | – | Li et al. (2022) |
| 73 | G+N | cd4_pct_nonLA_gvax_nivo_d21 | li2022_arm_b | 10 | $Q_{0.25}$ | 0.048175 | – | Li et al. (2022) |
| 74 | G+N | cd4_pct_nonLA_gvax_nivo_d21 | li2022_arm_b | 10 | $Q_{0.5}$ | 0.07845 | – | Li et al. (2022) |
| 75 | G+N | cd4_pct_nonLA_gvax_nivo_d21 | li2022_arm_b | 10 | $Q_{0.75}$ | 0.089825 | – | Li et al. (2022) |
| 76 | G+N | cd8_pct_nonLA_gvax_nivo_d21 | li2022_arm_b | 10 | $Q_{0.25}$ | 0.0544 | – | Li et al. (2022) |
| 77 | G+N | cd8_pct_nonLA_gvax_nivo_d21 | li2022_arm_b | 10 | $Q_{0.5}$ | 0.08185 | – | Li et al. (2022) |
| 78 | G+N | cd8_pct_nonLA_gvax_nivo_d21 | li2022_arm_b | 10 | $Q_{0.75}$ | 0.130575 | – | Li et al. (2022) |
| 79 | G+N | cd8exh_pct_nonLA_gvax_nivo_d21 | li2022_arm_b | 10 | $Q_{0.25}$ | 0.0055 | – | Li et al. (2022) |
| 80 | G+N | cd8exh_pct_nonLA_gvax_nivo_d21 | li2022_arm_b | 10 | $Q_{0.5}$ | 0.01095 | – | Li et al. (2022) |
| 81 | G+N | cd8exh_pct_nonLA_gvax_nivo_d21 | li2022_arm_b | 10 | $Q_{0.75}$ | 0.01575 | – | Li et al. (2022) |
| 82 | G+N | m1_m2_ratio_gvax_nivo_d21 | li2022_arm_b | 10 | $Q_{0.25}$ | 0.2 | – | Li et al. (2022) |
| 83 | G+N | m1_m2_ratio_gvax_nivo_d21 | li2022_arm_b | 10 | $Q_{0.5}$ | 0.3 | – | Li et al. (2022) |
| 84 | G+N | m1_m2_ratio_gvax_nivo_d21 | li2022_arm_b | 10 | $Q_{0.75}$ | 1.575 | – | Li et al. (2022) |
| 85 | G+N | m1tam_pct_nonLA_gvax_nivo_d21 | li2022_arm_b | 10 | $Q_{0.25}$ | 0.002525 | – | Li et al. (2022) |
| 86 | G+N | m1tam_pct_nonLA_gvax_nivo_d21 | li2022_arm_b | 10 | $Q_{0.5}$ | 0.0053 | – | Li et al. (2022) |
| 87 | G+N | m1tam_pct_nonLA_gvax_nivo_d21 | li2022_arm_b | 10 | $Q_{0.75}$ | 0.01035 | – | Li et al. (2022) |
| 88 | G+N | m2tam_pct_nonLA_gvax_nivo_d21 | li2022_arm_b | 10 | $Q_{0.25}$ | 0.002625 | – | Li et al. (2022) |
| 89 | G+N | m2tam_pct_nonLA_gvax_nivo_d21 | li2022_arm_b | 10 | $Q_{0.5}$ | 0.00555 | – | Li et al. (2022) |
| 90 | G+N | m2tam_pct_nonLA_gvax_nivo_d21 | li2022_arm_b | 10 | $Q_{0.75}$ | 0.016175 | – | Li et al. (2022) |
| 91 | G+N | treg_pct_nonLA_gvax_nivo_d21 | li2022_arm_b | 10 | $Q_{0.25}$ | 0.0059 | – | Li et al. (2022) |
| 92 | G+N | treg_pct_nonLA_gvax_nivo_d21 | li2022_arm_b | 10 | $Q_{0.5}$ | 0.01555 | – | Li et al. (2022) |
| 93 | G+N | treg_pct_nonLA_gvax_nivo_d21 | li2022_arm_b | 10 | $Q_{0.75}$ | 0.021125 | – | Li et al. (2022) |

Table S3: Inventory of evidence-derived parameter priors. Each row is one of the 152 empirical log-marginals passed from the evidence-specific mechanistic analyses to whole-model calibration. The interval is the 2.5th–97.5th percentile range interpolated from the stored quantile grid; CV is the marginal coefficient of variation. Evidence targets identify the quantitative records informing the parameter; *pool only* denotes a family member informed through partial pooling without a direct quantitative target. Direct denotes separate marginal inference, joint denotes inference in an evidence-connected component, and partially pooled denotes hierarchical family inference. C01–C23 identify retained nonzero Gaussian-copula blocks and give their sizes; ind. denotes independence in the aggregate. Equation symbols link parameter identifiers to the displayed equations, with subtype indices expanded. A dash indicates that no separate symbol is assigned in those equations.

| # | Parameter | Equation symbol | Units | Median | 95% interval | CV | Evidence target(s) | Structure; dependence |
|---|---|---|---|---|---|---|---|---|
| **Tumor growth, antigen, and vasculature** ($n = 8$) | | | | | | | | |
| 1 | `k_C1_death` | $k_{C,d}$ | $\text{day}^{-1}$ | 0.00516 | 0.00171–0.0148 | 0.591 | `k_C1_death` | direct; ind. |
| 2 | `k_C1_growth` | – | $\text{day}^{-1}$ | 0.00713 | 0.0026–0.0211 | 0.584 | `k_C1_growth_pdac_tumor_doubling_jang2015` | direct; ind. |
| 3 | `k_cell_clear` | $k_{\text{clr}}$ $k_{\text{clear}}$ | $\text{day}^{-1}$ | 0.103 | 0.0128–0.758 | 1.4 | `k_cell_clear` | direct; ind. |
| 4 | `k_vas_Csec` | – | $\text{pg cell}^{-1}\ \text{day}^{-1}$ | 0.00211 | $8.96 \times 10^{-4}$–0.00491 | 0.45 | `k_vas_Csec` | direct; ind. |
| 5 | `k_vas_decay` | – | $\text{day}^{-1}$ | $9.29 \times 10^{-5}$ | $1.3 \times 10^{-5}$–$5.02 \times 10^{-4}$ | 0.974 | `k_vas_decay` | direct; ind. |
| 6 | `k_vas_growth` | – | $\text{day}^{-1}$ | 0.129 | 0.0202–0.511 | 0.791 | `k_vas_growth` | direct; ind. |
| 7 | `VEGF_50` | – | $\text{pg mL}^{-1}$ | $2.02 \times 10^{3}$ | 619–$4.79 \times 10^{3}$ | 0.494 | `VEGF_50` | direct; ind. |
| 8 | `y_Ag_per_cell` | $p_{1,C}$ $y_G$ | $\text{nmol cell}^{-1}$ | $5.04 \times 10^{-10}$ | $2.21 \times 10^{-10}$–$1.13 \times 10^{-9}$ | 0.434 | `y_Ag_per_cell` | direct; ind. |
| **CAF, ECM, and mechanics** ($n = 33$) | | | | | | | | |
| 9 | `d_crit_T` | $d_T$ | $\mu\text{m}$ | 4.51 | 3.01–7.23 | 0.228 | `d_crit_T_n_pore_PDAC_deriv001` | joint; C01 ($n = 3$) |
| 10 | `d_pore_ref` | $d_{\text{ref}}$ | $\mu\text{m}$ | 6.12 | 3.21–11.5 | 0.331 | `d_pore_ref_phi_col_ref_PDAC_deriv001` | joint; C02 ($n = 5$) |
| 11 | `E_50_fib` | $E_{50,F}$ | – | 4.75 | 1.38–16.4 | 0.685 | `E_50_fib_YAP_chang2025` | joint; C03 ($n = 2$) |
| 12 | `E_ref` | $E_{\text{ref}}$ | – | 0.686 | 0.429–1.07 | 0.233 | `E_ref_normal_pancreas_rubiano2018`, `stiffness_collagen_power_law_rubiano2018` | joint; C02 ($n = 5$) |
| 13 | `f_col_basal` | $f_{L,0}$ | – | 0.25 | 0.121–0.519 | 0.393 | `f_col_basal_tgfb_fold_illsley2000`, `k_col_myCAF_sec_illsley2000` | joint; C06 ($n = 2$) |
| 14 | `f_stroma_max` | $f_{F,\text{max}}$ | – | 1.37 | 0.391–6.17 | 0.884 | `f_stroma_max_ogawa2021_PDAC_deriv001` | direct; ind. |
| 15 | `k_apCAF_death` | $k_{d,A}$ | $\text{day}^{-1}$ | 0.0238 | 0.00324–0.166 | 1.99 | *pool only* | partially pooled (CAF death rates); C10 ($n = 4$) |
| 16 | `k_apCAF_prolif` | $k_{\text{pro},A}$ | $\text{day}^{-1}$ | 0.0485 | 0.00453–0.496 | 1.75 | `k_apCAF_prolif` | direct; ind. |
| 17 | `k_CAF_const` | $\rho_{Q,0}$ | $\text{cells mL}^{-1}$ | $2.74 \times 10^{5}$ | $1.12 \times 10^{5}$–$6.67 \times 10^{5}$ | 0.471 | `k_CAF_encounter` | direct; ind. |

Continued on next page

Table S3: Inventory of evidence-derived parameter priors (continued).

| # | Parameter | Equation symbol | Units | Median | 95% interval | CV | Evidence target(s) | Structure; dependence |
|---|---|---|---|---|---|---|---|---|
| 18 | `k_CAF_encounter` | $k_{\text{enc}}$ | cells $\text{mL}^{-1}$ $\text{day}^{-1}$ | $9.95 \times 10^5$ | $1.39 \times 10^5$–$7.5 \times 10^6$ | 1.39 | `k_CAF_encounter` | direct; ind. |
| 19 | `k_col_deg` | $k_{L,0}$ | $\text{day}^{-1}$ | 0.00416 | 0.0015–0.0104 | 0.499 | `k_MMP_M2`, `k_col_deg_hepatic_fsr_decaris2015` | direct; ind. |
| 20 | `k_col_myCAF_sec` | $k_{L,M}$ | mg $\text{cell}^{-1}$ $\text{day}^{-1}$ | $4.04 \times 10^{-8}$ | $1.2 \times 10^{-8}$–$1.29 \times 10^{-7}$ | 0.668 | `k_col_myCAF_sec_illsley2000` | joint; C06 ($n = 2$) |
| 21 | `k_iCAF_death` | $k_{d,I}$ | $\text{day}^{-1}$ | 0.0238 | 0.00333–0.172 | 2.18 | *pool only* | partially pooled (CAF death rates); C10 ($n = 4$) |
| 22 | `k_iCAF_prolif` | $k_{\text{pro},I}$ | $\text{day}^{-1}$ | 0.242 | 0.048–0.479 | 0.463 | `caf_interconversion_biffi2019`, `caf_prolif_rates_biffi2019` | direct; ind. |
| 23 | `k_iCAF_to_myCAF` | $k_{IM}$ | $\text{day}^{-1}$ | 0.0993 | 0.0144–0.726 | 1.28 | `caf_interconversion_biffi2019`, `k_myCAF_to_iCAF` | direct; ind. |
| 24 | `k_myCAF_death` | $k_{d,M}$ | $\text{day}^{-1}$ | 0.0272 | 0.00498–0.125 | 0.946 | `k_myCAF_death_kisseleva2012` | partially pooled (CAF death rates); C10 ($n = 4$) |
| 25 | `k_myCAF_prolif` | $k_{\text{pro},M}$ | $\text{day}^{-1}$ | 0.77 | 0.523–1.21 | 0.238 | `caf_interconversion_biffi2019`, `caf_prolif_rates_biffi2019`, `k_myCAF_prolif_bachem1992`, `k_psc_activation_myCAF_bachem1993`, `psc_activation_myCAF_biffi2019` | direct; ind. |
| 26 | `k_myCAF_to_iCAF` | $k_{MI}$ | $\text{day}^{-1}$ | 0.049 | 0.0139–0.175 | 0.72 | `caf_interconversion_biffi2019`, `k_myCAF_to_iCAF` | direct; ind. |
| 27 | `k_PSC_to_apCAF` | $k_{QA}$ | $\text{day}^{-1}$ | 0.161 | 0.0915–0.298 | 0.308 | `k_PSC_to_apCAF` | joint; C19 ($n = 3$) |
| 28 | `k_PSC_to_iCAF` | $k_{QI}$ | $\text{day}^{-1}$ | 0.132 | 0.0807–0.23 | 0.271 | `k_PSC_to_apCAF` | joint; C19 ($n = 3$) |
| 29 | `k_PSC_to_myCAF` | $k_{QM}$ | $\text{day}^{-1}$ | 0.188 | 0.142–0.283 | 0.188 | `TGFb_50_CAF_act_bachem1992`, `k_PSC_to_apCAF`, `k_psc_activation_myCAF_bachem1993`, `psc_activation_myCAF_biffi2019` | joint; C19 ($n = 3$) |
| 30 | `k_qpsc_death` | $k_{d,Q}$ | $\text{day}^{-1}$ | 0.0143 | 0.00294–0.066 | 0.952 | *pool only* | partially pooled (CAF death rates); C10 ($n = 4$) |
| 31 | `k_stiff_CD8_exh` | $k_{S,8}$ | $\text{day}^{-1}$ | 0.0548 | 0.0233–0.133 | 0.483 | `k_stiff_CD8_exh` | joint; C04 ($n = 3$) |
| 32 | `k_stroma_support` | $k_S$ | – | 1.05 | 0.262–4.17 | 0.784 | `k_stroma_support`, `k_stroma_support_hwang2008_PDAC_deriv001` | direct; ind. |
| 33 | `k_vas_myCAF_sec` | $k_{\text{vas},F}$ | pg $\text{cell}^{-1}$ $\text{day}^{-1}$ | 0.0051 | 0.00198–0.0135 | 0.526 | `k_vas_myCAF_sec_erkan2009` | direct; ind. |
| 34 | `n_fib` | $n_{E,F}$ | – | 0.831 | 0.345–2.04 | 0.49 | `E_50_fib_YAP_chang2025` | joint; C03 ($n = 2$) |
| 35 | `n_pore` | $n_{\text{pore}}$ | – | 3.6 | 2.39–5.2 | 0.201 | `d_crit_APC`, `d_crit_T_n_pore_PDAC_deriv001` | joint; C01 ($n = 3$) |
| 36 | `n_stiff` | $n_E$ | – | 0.605 | 0.314–1.11 | 0.327 | `stiffness_collagen_power_law_rubiano2018` | joint; C02 ($n = 5$) |
| 37 | `phi_col_50_Kmax` | $\phi_{L,50}^{C}$ | – | 1.56 | 0.555–3.16 | 0.415 | `phi_col_50_Kmax` | direct; ind. |
| 38 | `phi_col_max` | $\phi_{L,\text{max}}$ | – | 0.738 | 0.41–1.31 | 0.299 | `phi_col_max_erstad2020` | direct; ind. |

Continued on next page

Table S3: Inventory of evidence-derived parameter priors (continued).

| # | Parameter | Equation symbol | Units | Median | 95% interval | CV | Evidence target(s) | Structure; dependence |
|---|---|---|---|---|---|---|---|---|
| 39 | `phi_col_ref` | $\phi_{\text{ref}}$ | – | 0.035 | 0.0229–0.0544 | 0.224 | `d_pore_ref_phi_col_ref_PDAC_deriv001`, `phi_col_ref_grizzi2019_PDAC_deriv001`, `rho_collagen_valderrama1991_PDAC_deriv001`, `stiffness_collagen_power_law_rubiano2018` | joint; C02 ($n = 5$) |
| 40 | `rho_collagen` | $\rho_L$ | g $\text{mL}^{-1}$ | 0.213 | 0.0868–0.524 | 0.488 | `rho_collagen_valderrama1991_PDAC_deriv001` | joint; C02 ($n = 5$) |
| 41 | `Ve_T` | $f_{\text{cell}}$ | – | 0.363 | 0.173–0.618 | 0.306 | `Ve_T_PDAC_wang2023_deriv001` | direct; ind. |
| **Soluble mediators** ($n = 39$) | | | | | | | | |
| 42 | `CCL2_50` | $K_Q$ | nM | 0.239 | 0.0744–0.757 | 0.642 | `CCL2_50_paavola1998` | direct; ind. |
| 43 | `CXCL12_50_Texcl` | $K_{S,T}$ | nM | 9.18 | 2.61–30.9 | 0.691 | `CXCL12_50_Texcl_PDAC_deriv001` | direct; ind. |
| 44 | `f_IL6_iCAF` | $f_{6,I}$ | – | 1.6 | 0.501–4.69 | 0.599 | `f_IL6_iCAF` | direct; ind. |
| 45 | `IFNg_50_ind` | $K_\gamma$ | pM | 257 | 40–$1.63 \times 10^{3}$ | 1.17 | `IFNg_50_ind_lin2020` | direct; ind. |
| 46 | `IL10_50_M2` | $K_{10,M2}$ | pM | 7.24 | 2.45–21.1 | 0.583 | `IL10_50_M2` | direct; ind. |
| 47 | `IL12_50` | $K_{12}$ | pM | 14.6 | 3.92–55.1 | 0.768 | `IL12_50` | direct; ind. |
| 48 | `IL1_50` | $K_1$ | nM | 0.00767 | 0.00186–0.033 | 0.849 | `IL1_50_CXCL8_ciminieri2023`, `IL1_50_IL6_ciminieri2023`, `IL1_50`, `caf_interconversion_biffi2019` | direct; ind. |
| 49 | `IL2_50` | $K_{I2}$ | nM | 0.317 | 0.173–0.575 | 0.316 | `il2_50_dejong1998`, `k_IL2_cons` | joint; C07 ($n = 2$) |
| 50 | `IL6_50_iCAF` | $K_{6,I}$ | nM | 0.0328 | $5.8 \times 10^{-4}$–1.17 | 3.79 | `IL6_50_iCAF_donahue2024` | direct; ind. |
| 51 | `IL6_50_M2` | $K_{6,M2}$ | nM | 0.0176 | 0.00387–0.0777 | 0.862 | `IL6_50_M2_fernando2014` | partially pooled (myeloid IL-6 EC50s); C08 ($n = 2$) |
| 52 | `IL6_50_MDSC` | $K_{6,MDSC}$ | nM | 0.0169 | 0.00373–0.0747 | 0.921 | `IL6_50_MDSC` | partially pooled (myeloid IL-6 EC50s); C08 ($n = 2$) |
| 53 | `k_CCL2_sec` | $k_{Q,C}$ | nmol $\text{cell}^{-1}$ $\text{day}^{-1}$ | $1.47 \times 10^{-10}$ | $5.23 \times 10^{-11}$–$4.11 \times 10^{-10}$ | 0.569 | `k_CCL2_sec` | direct; ind. |
| 54 | `k_CXCL12_deg` | $k_{d,S}$ | $\text{day}^{-1}$ | 1.71 | 0.637–4.26 | 0.505 | `k_CXCL12_sec_cancer`, `k_CXCL12_sec_iCAF_PDAC_deriv001`, `k_CXCL12_sec_iCAF_PDAC_deriv002` | joint; C11 ($n = 3$) |
| 55 | `k_CXCL12_sec_cancer` | $k_{S,C}$ | nM L $\text{cell}^{-1}$ $\text{day}^{-1}$ | $8.59 \times 10^{-11}$ | $2.94 \times 10^{-11}$–$2.6 \times 10^{-10}$ | 0.617 | `k_CXCL12_sec_cancer` | partially pooled (CXCL12 secretion rates); C11 ($n = 3$) |
| 56 | `k_CXCL12_sec_iCAF` | $k_{S,I}$ | nM L $\text{cell}^{-1}$ $\text{day}^{-1}$ | $2.54 \times 10^{-10}$ | $8.6 \times 10^{-11}$–$8.02 \times 10^{-10}$ | 0.628 | `k_CXCL12_sec_iCAF_PDAC_deriv001`, `k_CXCL12_sec_iCAF_PDAC_deriv002` | partially pooled (CXCL12 secretion rates); C11 ($n = 3$) |
| 57 | `k_IFNg_Tsec` | $k_{\gamma,8}$ $k_{\gamma,4}$ | nmol $\text{cell}^{-1}$ $\text{day}^{-1}$ | $1.53 \times 10^{-12}$ | $6.64 \times 10^{-13}$–$3.42 \times 10^{-12}$ | 0.428 | `k_ifng_tsec_biller2001` | direct; ind. |
| 58 | `k_IL10_deg` | $k_{10,d}$ | $\text{day}^{-1}$ | 2.59 | 0.642–10.9 | 0.821 | `k_IL10_deg_evlp_tissue_yeung2025` | direct; ind. |
| 59 | `k_IL10_sec` | $k_{10,M}$ | nmol $\text{cell}^{-1}$ $\text{day}^{-1}$ | $7.18 \times 10^{-12}$ | $1.43 \times 10^{-12}$–$3.49 \times 10^{-11}$ | 0.955 | `k_IL10_sec_m2_secretion_oishi2016` | partially pooled (IL-10 secretion rates); C12 ($n = 3$) |

Continued on next page

Table S3: Inventory of evidence-derived parameter priors (continued).

| # | Parameter | Equation symbol | Units | Median | 95% interval | CV | Evidence target(s) | Structure; dependence |
|---|---|---|---|---|---|---|---|---|
| 60 | `k_IL10_sec_MDSC` | $k_{10,B}$ | nmol $cell^{-1}$ $day^{-1}$ | $6.65 \times 10^{-12}$ | $7.98 \times 10^{-13}$–$4.51 \times 10^{-11}$ | 1.77 | *pool only* | partially pooled (IL-10 secretion rates); C12 ($n = 3$) |
| 61 | `k_IL12_sec` | $k_{12,D}$ | nmol $cell^{-1}$ $day^{-1}$ | $7.37 \times 10^{-11}$ | $2.92 \times 10^{-11}$–$1.93 \times 10^{-10}$ | 0.503 | `k_IL12_sec` | direct; ind. |
| 62 | `k_IL1_deg` | $k_{d,1}$ | $day^{-1}$ | 5.04 | 1.92–12.8 | 0.506 | `k_IL1_sec_PDAC_deriv001` | joint; C13 ($n = 2$) |
| 63 | `k_IL1_sec` | $k_{1,C}$ | nmol $cell^{-1}$ $day^{-1}$ | $1.33 \times 10^{-10}$ | $3.76 \times 10^{-11}$–$4.44 \times 10^{-10}$ | 0.691 | `k_IL1_sec_PDAC_deriv001` | joint; C13 ($n = 2$) |
| 64 | `k_IL2_cons` | $k_{2,\text{cons}}$ | nmol $cell^{-1}$ $h^{-1}$ | $2.88 \times 10^{-11}$ | $4.22 \times 10^{-12}$–$8.82 \times 10^{-11}$ | 0.66 | `k_IL2_cons` | joint; C07 ($n = 2$) |
| 65 | `k_IL2_deg` | $k_{2,\text{deg}}$ | $min^{-1}$ | 0.0912 | 0.0278–0.296 | 0.653 | `k_IL2_deg_human_pk_lotze1985` | direct; ind. |
| 66 | `k_IL2_sec` | $k_{2,\text{sec}}$ | nmol $cell^{-1}$ $h^{-1}$ | $2.25 \times 10^{-11}$ | $6.09 \times 10^{-12}$–$8.28 \times 10^{-11}$ | 0.756 | `k_IL2_sec` | direct; ind. |
| 67 | `k_IL6_deg` | $k_{d,6}$ | $day^{-1}$ | 9.87 | 4.18–23.3 | 0.451 | `k_IL6_sec_iCAF_saga2018` | joint; C14 ($n = 2$) |
| 68 | `k_IL6_sec_iCAF` | $k_{6,I}$ | nM L $cell^{-1}$ $day^{-1}$ | $1.45 \times 10^{-9}$ | $4.84 \times 10^{-10}$–$4.34 \times 10^{-9}$ | 0.606 | `k_IL6_sec_iCAF_saga2018` | joint; C14 ($n = 2$) |
| 69 | `k_TGFb_sec_myCAF` | $k_{T,F}$ | nM L $cell^{-1}$ $day^{-1}$ | $2.32 \times 10^{-8}$ | $3.62 \times 10^{-9}$–$1.42 \times 10^{-7}$ | 1.17 | `k_TGFb_sec_myCAF_bachem1992` | direct; ind. |
| 70 | `k_TGFb_Th_exh` | $k_{T,4}$ | $day^{-1}$ | 0.139 | 0.032–0.675 | 1.04 | `k_TGFb_Th_exh+TGFb_50_Th_exh` | joint; C20 ($n = 2$) |
| 71 | `k_TGFb_Tsec` | $k_{T,R}$ | nmol $cell^{-1}$ $day^{-1}$ | $2.71 \times 10^{-12}$ | $8.58 \times 10^{-13}$–$8.63 \times 10^{-12}$ | 0.65 | `k_TGFb_Tsec` | direct; ind. |
| 72 | `n_IL1` | $n_1$ | – | 1.09 | 0.56–2.06 | 0.342 | `IL1_50_CXCL8_ciminieri2023`, `IL1_50_IL6_ciminieri2023` | direct; ind. |
| 73 | `N_IL2_CD4` | $N_{IL2,4}$ | – | 8.12 | 3.27–17.6 | 0.428 | `division_destiny_summation` | direct; ind. |
| 74 | `N_IL2_CD8` | $N_{IL2,8}$ | – | 5.92 | 4.16–7.82 | 0.159 | `N_IL2_CD8_Castro2012_IL2IC_OT1_fold` | direct; ind. |
| 75 | `TGFb_50_CAF_act` | $K_{T,\text{CAF}}$ | nM | 0.0232 | 0.00688–0.0773 | 0.688 | `TGFb_50_CAF_act_bachem1992`, `caf_interconversion_biffi2019`, `k_psc_activation_myCAF_bachem1993`, `psc_activation_myCAF_biffi2019` | direct; ind. |
| 76 | `TGFb_50_col_sec` | $K_{T,L}$ | nM | 0.0704 | 0.0177–0.28 | 0.801 | `TGFb_50_col_sec` | direct; ind. |
| 77 | `TGFb_50_IL1R1` | $K_{T,1R}$ | nM | 0.0603 | 0.0131–0.298 | 1 | `caf_interconversion_biffi2019` | direct; ind. |
| 78 | `TGFb_50_M2pol` | $K_{T,M2}$ | nM | 0.0758 | 0.0191–0.29 | 0.768 | `TGFb_50_M2pol_Cheng2020_CD163_dose_response` | direct; ind. |
| 79 | `TGFb_50_Teff` | $K_{T,8}$ | nM | 0.066 | 0.0159–0.262 | 0.807 | `TGFb_50_Teff` | partially pooled (immune TGF-$\beta$ EC50s); C23 ($n = 2$) |
| 80 | `TGFb_50_Th_exh` | $K_{T,4}$ | nM | 0.158 | 0.0258–1.04 | 1.23 | `k_TGFb_Th_exh+TGFb_50_Th_exh` | joint; C20 ($n = 2$) |
| **Dendritic cells, antigen presentation, and GVAX** ($n = 22$) | | | | | | | | |
| 81 | `d_crit_APC` | $d_{APC}$ | $\mu$m | 2.22 | 1.55–4.06 | 0.278 | `d_crit_APC` | joint; C01 ($n = 3$) |
| 82 | `EC50_GMCSF` | $K_U$ | nM | 0.003 | $9.12 \times 10^{-4}$–0.00912 | 0.631 | `EC50_GMCSF_guthridge2006` | direct; ind. |
| 83 | `f_help_indep` | $f_{\text{ind}}$ | – | 0.206 | 0.0919–0.452 | 0.421 | `f_help_indep_lei2023` | direct; ind. |
| 84 | `IL10_50_APC` | $K_{10}^{DC}$ | pM | 311 | 127–$1.14 \times 10^{3}$ | 0.923 | `IL10_50_APC_dcmaturation` | direct; ind. |

Continued on next page

Table S3: Inventory of evidence-derived parameter priors (continued).

| # | Parameter | Equation symbol | Units | Median | 95% interval | CV | Evidence target(s) | Structure; dependence |
|---|---|---|---|---|---|---|---|---|
| 85 | `k_APC_death` | $k_D$ | $\text{day}^{-1}$ | 0.162 | 0.092–0.278 | 0.281 | `k_APC_death` | direct; ind. |
| 86 | `k_APC_mat_cDC1` | $k_{\text{mat},1}$ | $\text{day}^{-1}$ | 3.25 | 1.17–8.64 | 0.535 | `k_APC_mat_cDC1` | direct; ind. |
| 87 | `k_APC_mature_ID` | $k_{G,\text{mat}}$ | $\text{day}^{-1}$ | 2.79 | 0.747–11.2 | 0.82 | `k_APC_mature_ID_dc_maturation_kinetics` | direct; ind. |
| 88 | `K_APC_mig` | $K_{G,\text{mig}}$ | cells | $6.37 \times 10^4$ | $2.29 \times 10^3$–$9.97 \times 10^5$ | 1.8 | `k_APC_mig_ID_LN` | joint; C09 ($n = 2$) |
| 89 | `k_APC_mig` | $k_{\text{mig}}$ | $\text{day}^{-1}$ | 2.21 | 0.715–6.89 | 0.642 | `k_APC_mig` | direct; ind. |
| 90 | `k_APC_mig_ID_LN` | $k_{G,\text{mig}}$ | $\text{day}^{-1}$ | 3.12 | 1.64–34.6 | 1.27 | `k_APC_mig_ID_LN` | joint; C09 ($n = 2$) |
| 91 | `k_APC_recruit0` | $k_{G,0}$ | cells $\text{day}^{-1}$ | 88.6 | 27–279 | 0.647 | `k_APC_recruit0_Tomura2014_skin_dLN_flux_scaled` | direct; ind. |
| 92 | `k_APC_recruit_ID` | $k_{G,U}$ | cells $\text{day}^{-1}$ | $1.42 \times 10^5$ | $1.58 \times 10^4$–$1.17 \times 10^6$ | 1.25 | `k_APC_recruit_ID` | direct; ind. |
| 93 | `k_cDC1_Ag_transfer` | $k_{G,1\leftarrow 2}$ | $\text{cell}^{-1}$ $\text{day}^{-1}$ | $4.74 \times 10^{-7}$ | $8.8 \times 10^{-8}$–$2.54 \times 10^{-6}$ | 1.03 | `k_cDC1_Ag_transfer` | direct; ind. |
| 94 | `k_GMCSF_deg` | $k_{U,d}$ | $\text{day}^{-1}$ | 5.32 | 2.58–11 | 0.384 | `k_GMCSF_deg` | direct; ind. |
| 95 | `k_GMCSF_prod` | $k_{U,G}$ | nM $\text{cell}^{-1}$ $\text{day}^{-1}$ | $1.05 \times 10^{-8}$ | $3.19 \times 10^{-9}$–$3.36 \times 10^{-8}$ | 0.644 | `k_GMCSF_prod` | direct; ind. |
| 96 | `k_GVAX_clearance` | $k_{G,d}$ | $\text{day}^{-1}$ | 0.306 | 0.22–0.393 | 0.145 | `k_GVAX_clearance` | direct; ind. |
| 97 | `k_GVAX_present` | $k_{G,\text{pres}}$ | $\text{cell}^{-1}$ $\text{day}^{-1}$ | 7.74 | 1.25–47.3 | 1.12 | `k_GVAX_present_ma2018_ova_mp_pmhc` | direct; ind. |
| 98 | `k_mAPC_death` | $k_{D^*}$ | $\text{day}^{-1}$ | 0.647 | 0.336–1.25 | 0.344 | `k_APC_mig`, `k_cDC1_Ag_transfer`, `k_mAPC_death` | direct; ind. |
| 99 | `k_P1_deg` | $k_{P,d}$ | $\text{day}^{-1}$ | 17.3 | 6.61–46.4 | 0.529 | `k_GVAX_present_ma2018_ova_mp_pmhc` | direct; ind. |
| 100 | `k_P1_deg_ID` | $k_{P,G}$ | $\text{day}^{-1}$ | 11.1 | 2.96–39.3 | 0.713 | `k_P1_deg_ID` | direct; ind. |
| 101 | `k_T_activation_per_APC` | $k_{T,D}$ | $\text{cell}^{-1}$ $\text{day}^{-1}$ | $3.17 \times 10^{-4}$ | $6.97 \times 10^{-5}$–0.00146 | 0.9 | `k_T_activation_per_APC` | direct; ind. |
| 102 | `TGFb_50_APC` | $K_T^{DC}$ | nM | 0.0251 | 0.00554–0.111 | 0.869 | `TGFb_50_APC_PDAC_deriv001` | partially pooled (immune TGF-$\beta$ EC50s); C23 ($n = 2$) |
| **T-cell priming, homeostasis, and trafficking** ($n = 16$) | | | | | | | | |
| 103 | `CD28_CD8X_50` | – | molecules $\mu\text{m}^{-2}$ | 161 | 42.1–639 | 0.796 | `CD28_CD8X_50` | direct; ind. |
| 104 | `k_CD8_death` | $k_{8,d}$ | $\text{day}^{-1}$ | 0.0206 | 0.00806–0.0521 | 0.497 | `k_CD8_basal_exh`, `k_CD8_death` | direct; ind. |
| 105 | `k_CD8_pro` | $k_{8,\text{pro}}$ | $\text{day}^{-1}$ | 1.13 | 0.559–2.67 | 0.439 | `k_CD8_pro_Butz1998` | direct; ind. |
| 106 | `k_CD8_T_pro` | $k_{8,T}$ | $\text{day}^{-1}$ | 0.12 | 0.0416–0.338 | 0.577 | `k_CD8_T_pro` | direct; ind. |
| 107 | `k_nCD8_death` | – | $\text{day}^{-1}$ | 0.00108 | $2.78 \times 10^{-4}$–0.004 | 0.748 | `k_nCD8_death` | partially pooled (naive-T-cell death rates); C18 ($n = 2$) |
| 108 | `k_Th_pro_tumor` | $k_{4,T}$ | $\text{day}^{-1}$ | 0.171 | 0.0587–0.507 | 0.606 | `k_Th_pro_tumor` | direct; ind. |
| 109 | `n_CD4_clones` | $n_4$ | – | 76.1 | 19.1–303 | 0.798 | `n_CD4_clones` | direct; ind. |
| 110 | `n_CD8_clones` | $n_8$ | – | 11 | 6.6–18.5 | 0.267 | `n_CD8_clones_Meng2023_PDAC` | direct; ind. |
| 111 | `N_div_base` | $N_{\text{base}}$ | – | 1.9 | 0.861–3.38 | 0.335 | `division_destiny_summation` | joint; C21 ($n = 2$) |
| 112 | `N_div_costim` | $N_{\text{costim}}$ | – | 1.59 | 0.592–3.97 | 0.499 | `division_destiny_summation` | joint; C21 ($n = 2$) |
| 113 | `q_CD8_P_in` | – | $\text{min}^{-1}$ | 0.277 | 0.124–0.607 | 0.419 | `q_CD8_P_in` | direct; ind. |

Continued on next page

Table S3: Inventory of evidence-derived parameter priors (continued).

| # | Parameter | Equation symbol | Units | Median | 95% interval | CV | Evidence target(s) | Structure; dependence |
|---|---|---|---|---|---|---|---|---|
| 114 | `q_nCD8_LN_in` | – | $\text{day}^{-1}$ | 0.073 | 0.0288–0.186 | 0.497 | `q_nCD8_LN_in` | direct; ind. |
| 115 | `q_nCD8_P_out` | – | $\text{day}^{-1}$ | 7.35 | 4.17–15.4 | 0.368 | `q_nCD8_P_out` | direct; ind. |
| 116 | `rho_CD8_max` | $\rho_{8,50}$ | $\text{cells mL}^{-1}$ | $1.47 \times 10^7$ | $5.44 \times 10^6$–$3.89 \times 10^7$ | 0.542 | `rho_CD8_max` | direct; ind. |
| 117 | `rho_Th_max` | $\rho_{4,50}$ | $\text{cells mL}^{-1}$ | $8.5 \times 10^6$ | $1.64 \times 10^6$–$2.85 \times 10^7$ | 0.693 | `rho_Th_max_ihc_karakhanova2015` | direct; ind. |
| 118 | `V_niche` | $V_2$ | mL | $4.13 \times 10^{-6}$ | $1.02 \times 10^{-6}$–$1.56 \times 10^{-5}$ | 0.766 | `V_niche_oyleryaniv2017` | direct; ind. |
| **T-cell dysfunction and checkpoint control** ($n = 10$) | | | | | | | | |
| 119 | `E_50_Texh` | $E_{50,T}$ | – | 4.98 | 1.51–15.8 | 0.654 | `E_50_Texh_IFNg_saitakis2017`, `E_50_Texh_TNFa_saitakis2017`, `k_stiff_CD8_exh` | joint; C04 ($n = 3$) |
| 120 | `k_C_CD8_exh` | $k_{C,8}$ | $\text{day}^{-1}$ | 0.0275 | 0.00816–0.0572 | 0.445 | `k_C_CD8_exh` | direct; ind. |
| 121 | `k_CD8_basal_exh` | $k_{8,\text{Ag}}$ | $\text{day}^{-1}$ | 0.0499 | 0.00709–0.347 | 1.28 | `k_CD8_basal_exh` | direct; ind. |
| 122 | `k_CD8_exh_death` | $k_{X,d}$ | $\text{day}^{-1}$ | 0.163 | 0.0222–1.22 | 1.32 | `k_CD8_exh_death` | direct; ind. |
| 123 | `k_pex_diff` | $k_{P,X}$ | $\text{day}^{-1}$ | 0.0976 | 0.032–0.299 | 0.622 | `k_pex_diff` | direct; ind. |
| 124 | `k_reinvig` | $k_{\text{reinv}}$ | $\text{day}^{-1}$ | 0.0643 | 0.0212–0.181 | 0.57 | `k_reinvig` | direct; ind. |
| 125 | `k_Th_basal_exh` | $k_{4,\text{Ag}}$ | $\text{day}^{-1}$ | 0.449 | 0.337–0.563 | 0.129 | `k_Th_basal_exh` | direct; ind. |
| 126 | `n_PD1` | – | – | 1.38 | 0.434–4.47 | 0.645 | `PD1_50_takehara2021` | joint; C22 ($n = 2$) |
| 127 | `n_Texh` | $n_{E,T}$ | – | 0.858 | 0.436–1.55 | 0.325 | `E_50_Texh_IFNg_saitakis2017`, `E_50_Texh_TNFa_saitakis2017`, `k_stiff_CD8_exh` | joint; C04 ($n = 3$) |
| 128 | `PD1_50` | – | molecules $\mu\text{m}^{-2}$ | 20.2 | 2.33–86.4 | 2.71 | `PD1_50_takehara2021` | joint; C22 ($n = 2$) |
| **Treg biology and cyclophosphamide** ($n = 15$) | | | | | | | | |
| 129 | `ArgI_50_Treg` | $K_{\text{Arg},R}$ | nM | 0.367 | 0.0535–2.52 | 1.22 | `ArgI_50_Treg` | direct; ind. |
| 130 | `Emax_ArgI_Treg` | $E_{\text{Arg}}$ | – | 0.715 | 0.114–3.47 | 0.953 | `emax_argI_treg_vandevelde2021` | direct; ind. |
| 131 | `Emax_Cy_Treg` | $E_{\text{max},Y}$ | – | 0.787 | 0.482–0.963 | 0.168 | `cy_treg_recovery` | joint; C05 ($n = 2$) |
| 132 | `IL10_50_Treg` | $K_{10,R}$ | pM | 257 | 57.9–$1.08 \times 10^3$ | 0.852 | `IL10_50_Treg_gorby2020` | direct; ind. |
| 133 | `k_Cy_clear` | $k_{Y,\text{cl}}$ | $\text{day}^{-1}$ | 2.07 | 0.984–4.36 | 0.396 | `k_Cy_clear` | direct; ind. |
| 134 | `k_Cy_eff_decay` | $k_{Y,E}$ | $\text{day}^{-1}$ | 0.0637 | 0.0159–0.183 | 0.6 | `cy_treg_recovery` | joint; C05 ($n = 2$) |
| 135 | `k_IL10_sec_Treg` | $k_{10,R}$ | $\text{nmol cell}^{-1}\ \text{day}^{-1}$ | $6.62 \times 10^{-12}$ | $8.01 \times 10^{-13}$–$4.87 \times 10^{-11}$ | 1.72 | *pool only* | partially pooled (IL-10 secretion rates); C12 ($n = 3$) |
| 136 | `k_nTreg_death` | – | $\text{day}^{-1}$ | 0.00118 | $3.08 \times 10^{-4}$–0.00448 | 0.757 | `k_nTreg_death` | partially pooled (naive-T-cell death rates); C18 ($n = 2$) |
| 137 | `k_Th_to_Treg` | $k_{Th,Treg}$ | $\text{day}^{-1}$ | 0.0254 | 0.0059–0.108 | 0.838 | `k_Th_to_Treg` | direct; ind. |
| 138 | `k_Treg_CD8_exh` | $k_{R,8}$ | $\text{day}^{-1}$ | 0.0883 | 0.0152–0.656 | 1.3 | `k_Treg_CD8_exh` | direct; ind. |
| 139 | `k_Treg_death` | $k_{R,d}$ | $\text{day}^{-1}$ | 0.0743 | 0.0353–0.13 | 0.323 | `k_Treg_death`, `k_nCD8_death` | direct; ind. |
| 140 | `k_Treg_pro_tumor` | $k_{R,T}$ | $\text{day}^{-1}$ | 0.135 | 0.0462–0.345 | 0.526 | `k_Treg_pro_tumor` | direct; ind. |
| 141 | `q_Treg_P_in` | – | $\text{min}^{-1}$ | 0.276 | 0.12–0.615 | 0.425 | `q_Treg_P_in` | direct; ind. |
| 142 | `q_Treg_T_in` | $q_{4,T}$ $q_{R,T}$ | $\text{cm}^{-3}\ \text{min}^{-1}$ | $8.52 \times 10^{-5}$ | $2.92 \times 10^{-5}$–$2.42 \times 10^{-4}$ | 0.579 | `q_Treg_T_in` | direct; ind. |

Continued on next page

Table S3: Inventory of evidence-derived parameter priors (continued).

| # | Parameter | Equation symbol | Units | Median | 95% interval | CV | Evidence target(s) | Structure; dependence |
|---|---|---|---|---|---|---|---|---|
| 143 | `TGFb_50_Th2Treg` | – | nM | 0.101 | 0.0221–0.462 | 0.886 | `TGFb_50_Th2Treg` | direct; ind. |
| **Macrophage and MDSC biology** ($n = 9$) | | | | | | | | |
| 144 | `K_M1_phago` | $K_{M1}$ | – | 1.6 | 0.291–7.05 | 0.858 | `K_M1_phago` | joint; C15 ($n = 2$) |
| 145 | `k_M1_phago` | $k_{M1,\mathrm{ph}}$ | $\mathrm{day}^{-1}$ | 0.474 | 0.213–1.19 | 0.494 | `K_M1_phago` | joint; C15 ($n = 2$) |
| 146 | `k_M1_pol` | $k_{M1,\mathrm{pol}}$ | $\mathrm{day}^{-1}$ | 1.48 | 0.3–4.41 | 0.634 | `k_M1_pol_liu2020`, `k_Mac_rec_Chen2015_CD68_PDAC_IHC` | direct; ind. |
| 147 | `k_M2_pol` | $k_{M2,\mathrm{pol}}$ | $\mathrm{day}^{-1}$ | 0.499 | 0.308–0.891 | 0.288 | `k_M2_pol`, `k_Mac_rec_Chen2015_CD68_PDAC_IHC` | direct; ind. |
| 148 | `k_Mac_death` | $k_{M,d}$ | $\mathrm{day}^{-1}$ | 0.053 | 0.0271–0.105 | 0.358 | `k_Mac_death`, `k_Mac_rec_Chen2015_CD68_PDAC_IHC` | joint; C16 ($n = 2$) |
| 149 | `k_Mac_rec` | $k_{M,\mathrm{in}}$ | cells $\mathrm{mL}^{-1}$ $\mathrm{day}^{-1}$ | $8.52 \times 10^5$ | $3.32 \times 10^5$–$2.18 \times 10^6$ | 0.534 | `k_Mac_rec_Chen2015_CD68_PDAC_IHC` | joint; C16 ($n = 2$) |
| 150 | `k_MDSC_death` | $k_{B,d}$ | $\mathrm{day}^{-1}$ | 0.0245 | 0.00736–0.0846 | 0.68 | `k_MDSC_rec_Hong2015_B16_MDSC_fraction` | joint; C17 ($n = 2$) |
| 151 | `k_MDSC_rec` | $k_{B,\mathrm{in}}$ | cells $\mathrm{mL}^{-1}$ $\mathrm{day}^{-1}$ | $9.86 \times 10^4$ | $2.96 \times 10^4$–$3.3 \times 10^5$ | 0.665 | `k_MDSC_rec_Hong2015_B16_MDSC_fraction` | joint; C17 ($n = 2$) |
| 152 | `k_MMP_M2` | $k_{L,M2}$ | mL $\mathrm{cell}^{-1}$ $\mathrm{day}^{-1}$ | $1.09 \times 10^{-8}$ | $1.02 \times 10^{-9}$–$1.04 \times 10^{-7}$ | 1.4 | `k_MMP_M2` | direct; ind. |

*Structural prior outside this inventory:* `k_CD8_T_vac_pro` is applied downstream as a noisy, mechanistically linked child of the constitutive intratumoral CD8 proliferation rate; it is not one of the 152 empirical submodel marginals.

Table S4: Complete prior-to-posterior population-parameter learning inventory. Center shifts and 90% intervals are in marginal prior standard-deviation units on the modeled log or logit coordinate. Variance contraction is $1 - \mathrm{Var}_{\mathrm{post}} / \mathrm{Var}_{\mathrm{prior}}$; negative values indicate expansion. Width factors are posterior-to-prior ratios of the between-patient standard deviation $\omega_j$. The asserted initial tumor diameter is not estimated and is omitted. Equation symbols link parameter identifiers to the displayed equations, with subtype indices expanded. A dash indicates that no separate symbol is assigned in those equations.

| # | Parameter | Equation symbol | Population center | | | Between-patient width | | |
|---|---|---|---|---|---|---|---|---|
| | | | Shift | 90% interval | Var. contr. | Factor | 90% interval | Var. contr. |
| 1 | `APC0_cDC1_LN` | $\bar{d}_{1,LN}$ | +0.11 | -1.41–+1.61 | +0.01 | 1.42 | 0.91–2.25 | +0.48 |
| 2 | `APC0_cDC2_LN` | $\bar{d}_{2,LN}$ | +0.27 | -1.22–+1.73 | -0.04 | 1.40 | 0.72–2.12 | +0.36 |
| 3 | `APC_PDL1_base` | $N^0_{1,APC}$ | -0.03 | -1.69–+1.81 | +0.05 | 1.36 | 0.85–2.28 | +0.47 |
| 4 | `ArgI_50_Teff` | $K_{\mathrm{Arg},8}$ | -0.12 | -1.62–+1.30 | +0.15 | 1.40 | 0.84–2.33 | +0.41 |
| 5 | `ArgI_50_Treg` | $K_{\mathrm{Arg},R}$ | -0.08 | -1.47–+1.63 | +0.05 | 1.38 | 0.87–2.27 | +0.44 |
| 6 | `CCL2_50` | $K_Q$ | +0.03 | -1.28–+1.49 | +0.34 | 1.33 | 0.86–2.28 | +0.55 |
| 7 | `CD28_CD8X_50` | – | -0.01 | -1.59–+1.73 | +0.05 | 1.38 | 0.80–2.53 | +0.41 |
| 8 | `cDC1_recruit_target_T` | $\bar{d}_{1,T}$ | +1.27 | +0.16–+2.39 | +0.55 | 1.14 | 0.69–1.98 | +0.35 |
| 9 | `cDC2_recruit_target_T` | $\bar{d}_{2,T}$ | -1.19 | -2.23–-0.38 | +0.61 | 1.56 | 1.00–2.72 | +0.45 |
| 10 | `CXCL12_50_Texcl` | $K_{S,T}$ | +0.46 | -0.93–+1.87 | +0.14 | 1.39 | 0.89–2.14 | +0.54 |
| 11 | `Cy_50_Treg` | $K_Y$ | +0.02 | -1.68–+1.87 | -0.27 | 1.43 | 0.85–2.11 | +0.51 |
| 12 | `d_crit_APC` | $d_{APC}$ | -0.62 | -2.01–+0.91 | +0.27 | 1.43 | 0.91–2.24 | +0.52 |
| 13 | `d_crit_T` | $d_T$ | +0.41 | -1.28–+1.79 | +0.17 | 1.31 | 0.83–2.24 | +0.40 |
| 14 | `d_pore_ref` | $d_{\mathrm{ref}}$ | +0.55 | -0.79–+1.77 | +0.29 | 1.29 | 0.78–2.19 | +0.47 |
| 15 | `E_50_fib` | $E_{50,F}$ | +0.03 | -1.32–+1.72 | +0.10 | 1.37 | 0.77–2.33 | +0.44 |
| 16 | `E_50_Texh` | $E_{50,T}$ | -0.21 | -1.53–+1.40 | +0.10 | 1.43 | 0.90–2.32 | +0.49 |
| 17 | `E_ref` | $E_{\mathrm{ref}}$ | +0.26 | -1.13–+1.43 | +0.32 | 1.35 | 0.87–2.23 | +0.56 |
| 18 | `EC50_GMCSF` | $K_U$ | -0.06 | -1.84–+1.41 | +0.06 | 1.39 | 0.86–2.33 | +0.45 |
| 19 | `EC50_P1_mature` | $K_G$ | -0.10 | -1.88–+1.08 | +0.11 | 1.40 | 0.87–2.37 | +0.40 |
| 20 | `Emax_ArgI_Treg` | $E_{\mathrm{Arg}}$ | +0.21 | -1.30–+1.84 | -0.00 | 1.36 | 0.83–2.25 | +0.48 |
| 21 | `Emax_Cy_Treg` | $E_{\max,Y}$ | -0.11 | -1.33–+1.39 | +0.07 | 1.42 | 0.82–2.32 | +0.43 |
| 22 | `Emax_IL1R1` | $E_{1R}$ | +0.12 | -1.48–+1.70 | +0.05 | 1.37 | 0.81–2.16 | +0.53 |
| 23 | `f_active_TGFb` | $f_{T,\mathrm{act}}$ | -0.34 | -1.91–+1.26 | +0.15 | 1.39 | 0.87–2.14 | +0.52 |
| 24 | `f_apCAF_of_total` | $f_A$ | +0.22 | -1.43–+1.84 | -0.17 | 1.30 | 0.75–2.22 | +0.30 |
| 25 | `f_col_basal` | $f_{L,0}$ | +0.34 | -1.41–+1.54 | +0.18 | 1.37 | 0.73–2.12 | +0.49 |
| 26 | `f_epitope_spread` | $f_{\mathrm{spread}}$ | -0.05 | -1.63–+1.62 | +0.14 | 1.27 | 0.75–1.96 | +0.50 |
| 27 | `f_help_indep` | $f_{\mathrm{ind}}$ | +0.02 | -1.63–+1.49 | +0.05 | 1.31 | 0.82–2.26 | +0.49 |
| 28 | `f_iCAF_of_non_apCAF` | $f_I$ | +0.19 | -0.76–+1.30 | +0.54 | 1.38 | 0.84–2.17 | +0.41 |
| 29 | `f_IL6_iCAF` | $f_{6,I}$ | -0.07 | -1.45–+1.48 | +0.13 | 1.37 | 0.80–2.23 | +0.43 |
| 30 | `f_nTreg` | $f_{nTreg}$ | -0.09 | -1.92–+1.53 | -0.23 | 1.41 | 0.90–2.52 | +0.45 |
| 31 | `f_stroma_max` | $f_{F,\max}$ | -0.26 | -1.16–+0.54 | +0.69 | 1.32 | 0.79–2.32 | +0.42 |

Continued on next page

Table S4 (continued)

| # | Parameter | Equation symbol | Population center | | | Between-patient width | | |
|---|---|---|---|---|---|---|---|---|
| | | | Shift | 90% interval | Var. contr. | Factor | 90% interval | Var. contr. |
| 32 | `HMGB1_50` | $K_D$ | -0.32 | -2.58–+1.31 | -0.21 | 1.41 | 0.76–2.16 | +0.42 |
| 33 | `HMGB1_50_ID` | $K_D^G$ | +0.27 | -1.24–+1.70 | +0.08 | 1.46 | 0.84–2.39 | +0.44 |
| 34 | `IFNg_50_ind` | $K_\gamma$ | -0.48 | -2.11–+1.40 | -0.14 | 1.44 | 0.92–2.38 | +0.47 |
| 35 | `IL10_50_APC` | $K_{10}^{DC}$ | -0.11 | -1.78–+1.14 | +0.09 | 1.41 | 0.77–2.01 | +0.41 |
| 36 | `IL10_50_M2` | $K_{10,M2}$ | +0.02 | -1.64–+1.78 | -0.05 | 1.27 | 0.76–2.25 | +0.38 |
| 37 | `IL10_50_Treg` | $K_{10,R}$ | +0.17 | -1.17–+1.69 | +0.14 | 1.40 | 0.85–2.35 | +0.43 |
| 38 | `IL12_50` | $K_{12}$ | +0.37 | -0.78–+1.48 | +0.39 | 1.37 | 0.89–2.19 | +0.57 |
| 39 | `IL1_50` | $K_1$ | -0.19 | -1.75–+1.37 | +0.04 | 1.30 | 0.84–2.33 | +0.39 |
| 40 | `IL2_50` | $K_{I2}$ | -0.14 | -1.87–+1.63 | -0.05 | 1.44 | 0.83–2.59 | +0.27 |
| 41 | `IL6_50_iCAF` | $K_{6,I}$ | -0.39 | -2.00–+1.03 | +0.17 | 1.40 | 0.86–2.34 | +0.38 |
| 42 | `IL6_50_M2` | $K_{6,M2}$ | -0.54 | -2.46–+0.83 | -0.07 | 1.38 | 0.88–2.33 | +0.52 |
| 43 | `IL6_50_MDSC` | $K_{6,MDSC}$ | -0.64 | -2.32–+1.12 | -0.04 | 1.37 | 0.96–2.14 | +0.61 |
| 44 | `k_APC_death` | $k_D$ | +0.27 | -1.41–+1.98 | -0.21 | 1.39 | 0.89–2.52 | +0.43 |
| 45 | `k_APC_mat_cDC1` | $k_{\text{mat},1}$ | -0.11 | -1.62–+1.28 | +0.15 | 1.39 | 0.89–2.27 | +0.49 |
| 46 | `k_APC_mat_cDC2` | $k_{\text{mat},2}$ | +0.33 | -1.13–+1.83 | +0.20 | 1.26 | 0.76–2.23 | +0.42 |
| 47 | `k_APC_mature_ID` | $k_{G,\text{mat}}$ | +0.28 | -1.08–+1.68 | +0.22 | 1.35 | 0.79–2.15 | +0.46 |
| 48 | `k_APC_mig` | $k_{\text{mig}}$ | +0.60 | -0.79–+2.18 | +0.15 | 1.46 | 0.83–2.38 | +0.38 |
| 49 | `K_APC_mig` | $K_{G,\text{mig}}$ | -0.21 | -1.70–+1.49 | +0.12 | 1.33 | 0.83–2.45 | +0.37 |
| 50 | `k_APC_mig_ID_LN` | $k_{G,\text{mig}}$ | +0.18 | -1.50–+1.64 | +0.11 | 1.35 | 0.77–2.34 | +0.34 |
| 51 | `k_APC_recruit0` | $k_{G,0}$ | +0.11 | -1.84–+1.91 | -0.15 | 1.43 | 0.81–2.32 | +0.45 |
| 52 | `k_APC_recruit_ID` | $k_{G,U}$ | -0.44 | -2.07–+0.95 | +0.06 | 1.39 | 0.80–2.49 | +0.36 |
| 53 | `k_apCAF_death` | $k_{d,A}$ | +0.06 | -1.36–+1.53 | +0.16 | 1.49 | 0.92–2.46 | +0.52 |
| 54 | `k_apCAF_iTreg` | $k_{A,Treg}$ | -0.21 | -1.71–+1.67 | -0.02 | 1.37 | 0.84–2.43 | +0.32 |
| 55 | `k_apCAF_prolif` | $k_{\text{pro},A}$ | -0.27 | -1.87–+1.12 | +0.07 | 1.53 | 0.85–2.33 | +0.37 |
| 56 | `k_ArgI_sec` | $k_A$ | +0.21 | -1.22–+1.54 | +0.03 | 1.46 | 0.82–2.21 | +0.48 |
| 57 | `k_C1_death` | $k_{C,d}$ | -0.42 | -2.06–+0.96 | +0.23 | 1.28 | 0.74–2.03 | +0.42 |
| 58 | `k_C1_growth` | – | +1.50 | +0.22–+2.60 | +0.46 | 1.01 | 0.62–1.77 | +0.52 |
| 59 | `K_C2_recruit` | $K_{C,\text{clr}}$<br>$K_{C2}$<br>$K_{C,\text{rec}}$ | -0.50 | -1.91–+1.06 | +0.10 | 1.33 | 0.87–2.47 | +0.41 |
| 60 | `k_C_CD8_exh` | $k_{C,8}$ | -0.09 | -1.55–+1.56 | +0.01 | 1.47 | 0.85–2.18 | +0.49 |
| 61 | `K_C_exh` | $K_{C,\text{exh}}$ | +0.38 | -1.20–+1.71 | +0.11 | 1.46 | 0.85–2.23 | +0.51 |
| 62 | `k_CAF_const` | $\rho_{Q,0}$ | +0.21 | -1.42–+1.75 | -0.02 | 1.32 | 0.76–2.40 | +0.43 |
| 63 | `k_CAF_encounter` | $k_{\text{enc}}$ | -0.26 | -1.96–+1.09 | +0.08 | 1.37 | 0.88–2.57 | +0.38 |
| 64 | `k_CCL2_deg` | $k_{Q,d}$ | +0.52 | -0.59–+1.84 | +0.33 | 1.47 | 0.80–2.28 | +0.42 |
| 65 | `k_CCL2_sec` | $k_{Q,C}$ | -0.21 | -1.40–+1.20 | +0.37 | 1.41 | 0.75–2.24 | +0.29 |
| 66 | `k_CD4_death` | $k_{4,d}$ | -0.23 | -1.86–+1.13 | +0.07 | 1.33 | 0.74–1.87 | +0.60 |

Continued on next page

Table S4 (continued)

| # | Parameter | Equation symbol | Population center | | | Between-patient width | | |
|---|---|---|---|---|---|---|---|---|
| | | | Shift | 90% interval | Var. contr. | Factor | 90% interval | Var. contr. |
| 67 | `k_CD4_pro` | $k_{4,\text{pro}}$ | -0.57 | -1.98–+0.95 | +0.27 | 1.37 | 0.76–2.78 | +0.23 |
| 68 | `k_CD8_basal_exh` | $k_{8,\text{Ag}}$ | -0.27 | -1.56–+1.02 | +0.22 | 1.55 | 0.87–2.65 | +0.39 |
| 69 | `k_CD8_death` | $k_{8,d}$ | -0.18 | -1.66–+1.61 | +0.21 | 1.25 | 0.73–1.92 | +0.47 |
| 70 | `k_CD8_exh_death` | $k_{X,d}$ | -1.87 | -2.66–-0.96 | +0.72 | 1.39 | 0.89–2.15 | +0.51 |
| 71 | `k_CD8_pro` | $k_{8,\text{pro}}$ | +0.09 | -1.60–+1.82 | -0.08 | 1.39 | 0.90–1.97 | +0.60 |
| 72 | `k_CD8_T_pro` | $k_{8,T}$ | -1.05 | -2.12–+0.08 | +0.48 | 1.14 | 0.80–2.08 | +0.55 |
| 73 | `k_CD8_T_vac_pro` | $k_{8,T}^{G}$ | -0.68 | -2.18–+0.55 | +0.30 | 1.47 | 0.92–2.53 | +0.55 |
| 74 | `k_cDC1_Ag_transfer` | $k_{G,1\leftarrow 2}$ | +0.30 | -1.30–+1.78 | +0.02 | 1.50 | 0.85–2.46 | +0.34 |
| 75 | `k_cell_clear` | $k_{\text{clr}}$ | -1.02 | -1.84–-0.25 | +0.79 | 1.37 | 0.80–2.37 | +0.39 |
| | | $k_{\text{clear}}$ | | | | | | |
| 76 | `k_col_deg` | $k_{L,0}$ | +0.52 | -1.08–+1.82 | +0.20 | 1.33 | 0.86–2.24 | +0.46 |
| 77 | `k_col_myCAF_sec` | $k_{L,M}$ | -0.39 | -1.58–+0.72 | +0.42 | 1.23 | 0.79–2.13 | +0.40 |
| 78 | `k_CXCL12_deg` | $k_{d,S}$ | -0.22 | -1.84–+1.41 | +0.07 | 1.30 | 0.84–2.12 | +0.53 |
| 79 | `k_CXCL12_sec_cancer` | $k_{S,C}$ | -0.38 | -2.01–+1.23 | -0.06 | 1.33 | 0.84–2.32 | +0.52 |
| 80 | `k_CXCL12_sec_iCAF` | $k_{S,I}$ | -0.13 | -1.55–+1.43 | +0.12 | 1.31 | 0.86–2.34 | +0.36 |
| 81 | `k_Cy_clear` | $k_{Y,\text{cl}}$ | -0.02 | -1.62–+1.74 | -0.09 | 1.42 | 0.82–2.20 | +0.42 |
| 82 | `k_Cy_eff_decay` | $k_{Y,E}$ | +0.18 | -1.44–+1.71 | +0.06 | 1.39 | 0.88–2.44 | +0.43 |
| 83 | `k_Cy_Treg_deplete` | $k_{Y,R}$ | -0.16 | -1.69–+1.22 | +0.24 | 1.38 | 0.88–2.34 | +0.42 |
| 84 | `k_GMCSF_deg` | $k_{U,d}$ | -0.04 | -1.68–+1.73 | -0.18 | 1.39 | 0.86–2.45 | +0.41 |
| 85 | `k_GMCSF_prod` | $k_{U,G}$ | -0.25 | -1.75–+1.22 | +0.16 | 1.49 | 0.81–2.45 | +0.44 |
| 86 | `k_GVAX_clearance` | $k_{G,d}$ | +0.04 | -1.29–+1.75 | +0.01 | 1.37 | 0.86–2.24 | +0.47 |
| 87 | `k_GVAX_present` | $k_{G,\text{pres}}$ | +0.27 | -1.20–+1.62 | +0.18 | 1.48 | 0.87–2.15 | +0.44 |
| 88 | `k_iCAF_death` | $k_{d,I}$ | +0.08 | -1.31–+1.52 | -0.00 | 1.28 | 0.84–2.26 | +0.49 |
| 89 | `k_iCAF_prolif` | $k_{\text{pro},I}$ | +0.12 | -1.40–+1.93 | -0.04 | 1.34 | 0.91–2.18 | +0.57 |
| 90 | `k_iCAF_to_myCAF` | $k_{IM}$ | -0.24 | -2.18–+1.64 | -0.17 | 1.38 | 0.81–2.35 | +0.49 |
| 91 | `k_IFNg_deg` | $k_{\gamma,d}$ | +0.35 | -1.05–+2.06 | +0.01 | 1.43 | 0.85–2.27 | +0.37 |
| 92 | `k_IFNg_response` | $k_{\gamma}$ | -0.95 | -2.45–+0.43 | +0.28 | 1.46 | 0.81–2.42 | +0.40 |
| 93 | `k_IFNg_Tsec` | $k_{\gamma,8}$ | -0.23 | -1.81–+1.51 | +0.04 | 1.47 | 0.87–2.46 | +0.46 |
| | | $k_{\gamma,4}$ | | | | | | |
| 94 | `k_IL10_deg` | $k_{10,d}$ | +0.35 | -0.97–+1.79 | +0.11 | 1.41 | 0.93–2.24 | +0.58 |
| 95 | `k_IL10_sec` | $k_{10,M}$ | -0.18 | -1.62–+1.68 | +0.09 | 1.30 | 0.87–2.34 | +0.47 |
| 96 | `k_IL10_sec_MDSC` | $k_{10,B}$ | -0.04 | -1.52–+2.02 | -0.09 | 1.46 | 0.92–2.22 | +0.56 |
| 97 | `k_IL10_sec_Treg` | $k_{10,R}$ | -0.27 | -1.52–+1.37 | +0.11 | 1.32 | 0.86–2.33 | +0.50 |
| 98 | `k_IL12_Msec` | $k_{12,M}$ | -0.45 | -1.71–+0.84 | +0.36 | 1.40 | 0.75–2.13 | +0.42 |
| 99 | `k_IL12_sec` | $k_{12,D}$ | -0.11 | -1.44–+1.21 | +0.21 | 1.36 | 0.80–2.06 | +0.51 |
| 100 | `k_IL1_deg` | $k_{d,1}$ | +0.11 | -1.22–+1.57 | +0.28 | 1.42 | 0.92–2.26 | +0.49 |
| 101 | `k_IL1_sec` | $k_{1,C}$ | +0.21 | -1.14–+1.43 | +0.27 | 1.44 | 0.91–2.37 | +0.56 |

Continued on next page

Table S4 (continued)

| # | Parameter | Equation symbol | Population center | | | Between-patient width | | |
|---|---|---|---|---|---|---|---|---|
| | | | Shift | 90% interval | Var. contr. | Factor | 90% interval | Var. contr. |
| 102 | `k_IL2_cons` | $k_{2,\mathrm{cons}}$ | +0.03 | -1.74–+1.69 | -0.17 | 1.49 | 0.96–2.44 | +0.51 |
| 103 | `k_IL2_deg` | $k_{2,\mathrm{deg}}$ | +0.05 | -1.76–+1.88 | -0.31 | 1.39 | 0.91–2.41 | +0.49 |
| 104 | `k_IL2_sec` | $k_{2,\mathrm{sec}}$ | +0.01 | -1.54–+1.59 | +0.03 | 1.32 | 0.82–2.18 | +0.42 |
| 105 | `k_IL6_deg` | $k_{d,6}$ | +0.67 | -0.82–+2.06 | +0.23 | 1.38 | 0.80–2.04 | +0.46 |
| 106 | `k_IL6_sec_iCAF` | $k_{6,I}$ | -1.01 | -2.20–+0.19 | +0.42 | 1.26 | 0.82–1.94 | +0.59 |
| 107 | `K_initial` | – | +0.18 | -1.34–+1.77 | +0.13 | 1.43 | 0.74–2.19 | +0.39 |
| 108 | `k_M1_phago` | $k_{M1,\mathrm{ph}}$ | -0.07 | -1.90–+1.72 | -0.20 | 1.48 | 0.88–2.54 | +0.43 |
| 109 | `K_M1_phago` | $K_{M1}$ | +0.19 | -1.35–+1.67 | +0.15 | 1.39 | 0.87–2.45 | +0.43 |
| 110 | `k_M1_pol` | $k_{M1,\mathrm{pol}}$ | -0.61 | -1.69–+0.50 | +0.59 | 1.84 | 1.09–2.93 | +0.47 |
| 111 | `k_M2_pol` | $k_{M2,\mathrm{pol}}$ | +0.50 | -1.03–+1.62 | +0.15 | 1.95 | 1.25–3.00 | +0.62 |
| 112 | `k_Mac_death` | $k_{M,d}$ | -0.39 | -1.78–+0.87 | +0.25 | 1.49 | 0.86–2.56 | +0.35 |
| 113 | `k_Mac_rec` | $k_{M,\mathrm{in}}$ | -0.84 | -2.38–+0.50 | +0.21 | 2.45 | 1.77–3.36 | +0.72 |
| 114 | `k_mAPC_death` | $k_{D^*}$ | -0.50 | -2.01–+0.99 | +0.10 | 1.32 | 0.68–2.35 | +0.37 |
| 115 | `k_MDSC_death` | $k_{B,d}$ | -0.57 | -2.32–+0.88 | +0.01 | 1.34 | 0.77–2.09 | +0.49 |
| 116 | `k_MDSC_rec` | $k_{B,\mathrm{in}}$ | +0.76 | -0.64–+2.19 | +0.05 | 1.44 | 0.96–2.70 | +0.35 |
| 117 | `k_MMP_M2` | $k_{L,M2}$ | -0.25 | -1.74–+1.33 | +0.14 | 1.40 | 0.73–2.25 | +0.36 |
| 118 | `k_myCAF_death` | $k_{d,M}$ | +0.05 | -1.32–+1.77 | -0.04 | 1.36 | 0.87–2.29 | +0.45 |
| 119 | `k_myCAF_prolif` | $k_{\mathrm{pro},M}$ | -0.12 | -1.64–+1.45 | +0.05 | 1.33 | 0.76–2.03 | +0.50 |
| 120 | `k_myCAF_to_iCAF` | $k_{MI}$ | -0.21 | -1.80–+1.08 | +0.09 | 1.29 | 0.81–2.50 | +0.35 |
| 121 | `k_nCD8_death` | – | +0.69 | -0.54–+2.00 | +0.34 | 1.42 | 0.99–2.35 | +0.62 |
| 122 | `k_NO_sec` | $k_{N,B}$ | +0.03 | -1.48–+1.95 | -0.03 | 1.36 | 0.86–2.19 | +0.52 |
| 123 | `k_nTreg_death` | – | +0.50 | -0.89–+1.96 | +0.24 | 1.35 | 0.87–2.41 | +0.35 |
| 124 | `k_P1_deg` | $k_{P,d}$ | -0.09 | -1.68–+1.82 | -0.18 | 1.42 | 0.82–2.23 | +0.43 |
| 125 | `k_P1_deg_ID` | $k_{P,G}$ | -0.06 | -1.59–+1.43 | +0.03 | 1.38 | 0.86–2.51 | +0.29 |
| 126 | `k_pex_death` | $k_{P,d}$ | +0.27 | -1.68–+2.17 | -0.33 | 1.40 | 0.85–2.11 | +0.53 |
| 127 | `k_pex_diff` | $k_{P,X}$ | +2.00 | +0.79–+3.50 | +0.21 | 1.68 | 1.01–2.61 | +0.50 |
| 128 | `k_pex_reflux` | $k_{P,E}$ | -0.23 | -2.03–+1.44 | -0.12 | 1.41 | 0.81–2.30 | +0.36 |
| 129 | `k_PSC_to_apCAF` | $k_{QA}$ | -0.18 | -1.81–+1.51 | -0.00 | 1.27 | 0.84–2.22 | +0.50 |
| 130 | `k_PSC_to_iCAF` | $k_{QI}$ | -0.19 | -1.80–+1.48 | -0.00 | 1.38 | 0.84–1.99 | +0.60 |
| 131 | `k_PSC_to_myCAF` | $k_{QM}$ | -0.14 | -2.08–+1.41 | -0.06 | 1.38 | 0.84–2.26 | +0.44 |
| 132 | `k_qpsc_death` | $k_{d,Q}$ | -0.01 | -1.94–+1.61 | -0.15 | 1.37 | 0.92–2.35 | +0.38 |
| 133 | `k_reinvig` | $k_{\mathrm{reinv}}$ | +0.26 | -1.29–+2.08 | -0.17 | 1.47 | 0.96–2.44 | +0.49 |
| 134 | `k_stiff_CD8_exh` | $k_{S,8}$ | -0.02 | -1.53–+1.63 | +0.04 | 1.51 | 0.83–2.51 | +0.46 |
| 135 | `K_stiff_niche` | $K_{E,F}$ | +0.10 | -1.79–+1.73 | -0.14 | 1.39 | 0.83–2.13 | +0.54 |
| 136 | `k_stroma_apCAF` | $w_A$ | +0.08 | -1.21–+1.65 | +0.09 | 1.45 | 0.91–2.45 | +0.39 |
| 137 | `k_stroma_iCAF` | $w_I$ | -0.21 | -1.69–+1.25 | +0.05 | 1.40 | 0.89–2.41 | +0.45 |
| 138 | `k_stroma_myCAF` | $w_M$ | +0.01 | -1.35–+1.42 | +0.18 | 1.43 | 0.91–2.29 | +0.55 |

Continued on next page

Table S4 (continued)

| # | Parameter | Equation symbol | Population center | | | Between-patient width | | |
|---|---|---|---|---|---|---|---|---|
| | | | Shift | 90% interval | Var. contr. | Factor | 90% interval | Var. contr. |
| 139 | `k_stroma_support` | $k_S$ | -0.25 | -1.60–+1.00 | +0.26 | 1.29 | 0.80–2.09 | +0.43 |
| 140 | `k_T_activation_per_APC` | $k_{T,D}$ | +0.82 | -0.73–+2.50 | +0.18 | 1.45 | 0.85–2.57 | +0.35 |
| 141 | `k_TGFb_Msec` | $k_{T,M2}$ | -0.01 | -1.41–+1.60 | +0.17 | 1.48 | 0.79–2.20 | +0.38 |
| 142 | `k_TGFb_sec_myCAF` | $k_{T,F}$ | -0.42 | -1.69–+0.85 | +0.42 | 1.37 | 0.84–2.29 | +0.40 |
| 143 | `k_TGFb_Th_exh` | $k_{T,4}$ | -0.51 | -2.17–+1.07 | +0.06 | 1.41 | 0.86–2.28 | +0.50 |
| 144 | `k_TGFb_Tsec` | $k_{T,R}$ | +0.00 | -1.46–+1.52 | +0.07 | 1.38 | 0.91–2.21 | +0.44 |
| 145 | `k_Th_basal_exh` | $k_{4,\mathrm{Ag}}$ | -0.17 | -1.86–+1.11 | +0.09 | 1.40 | 0.81–2.16 | +0.42 |
| 146 | `k_Th_pro_tumor` | $k_{4,T}$ | +0.79 | -0.72–+2.62 | +0.06 | 1.44 | 0.88–2.35 | +0.44 |
| 147 | `k_Th_reflux` | $k_{Z,H}$ | -0.05 | -1.66–+1.35 | +0.22 | 1.39 | 0.79–2.30 | +0.36 |
| 148 | `k_Th_seed` | $k_{H,\mathrm{seed}}$ | +0.36 | -0.92–+1.91 | +0.22 | 1.40 | 0.83–2.23 | +0.53 |
| 149 | `k_Th_to_Treg` | $k_{Th,Treg}$ | +0.00 | -1.12–+1.01 | +0.55 | 1.27 | 0.81–1.90 | +0.62 |
| 150 | `k_Treg_act` | $k_{Treg}$ | -0.14 | -1.74–+1.32 | +0.15 | 1.41 | 0.81–2.59 | +0.36 |
| 151 | `k_Treg_CD8_exh` | $k_{R,8}$ | -0.69 | -2.18–+0.96 | +0.14 | 1.46 | 0.86–2.33 | +0.50 |
| 152 | `k_Treg_death` | $k_{R,d}$ | +0.19 | -1.49–+1.89 | +0.01 | 1.20 | 0.69–1.81 | +0.53 |
| 153 | `k_Treg_pro` | – | +0.05 | -1.39–+1.72 | -0.01 | 1.30 | 0.79–2.43 | +0.44 |
| 154 | `k_Treg_pro_tumor` | $k_{R,T}$ | -0.81 | -1.96–+0.36 | +0.36 | 1.14 | 0.71–2.03 | +0.44 |
| 155 | `k_vas_Csec` | – | +0.37 | -1.11–+2.12 | +0.04 | 1.36 | 0.77–2.41 | +0.41 |
| 156 | `k_vas_decay` | – | -0.13 | -1.50–+1.12 | +0.17 | 1.34 | 0.76–2.23 | +0.43 |
| 157 | `k_vas_deg` | – | +0.17 | -0.95–+1.29 | +0.47 | 1.53 | 1.03–2.49 | +0.55 |
| 158 | `k_vas_growth` | – | +0.07 | -1.23–+1.51 | +0.24 | 1.31 | 0.81–2.27 | +0.43 |
| 159 | `k_vas_Msec` | $k_{\mathrm{vas},M2}$ | -1.02 | -2.69–+0.62 | -0.24 | 1.29 | 0.81–2.72 | +0.28 |
| 160 | `k_vas_myCAF_sec` | $k_{\mathrm{vas},F}$ | -0.36 | -2.04–+1.25 | -0.10 | 1.45 | 0.80–2.22 | +0.41 |
| 161 | `kappa_IL2_Treg` | $\kappa_{2,R}$ | -0.01 | -1.35–+1.75 | -0.11 | 1.40 | 0.81–2.23 | +0.43 |
| 162 | `n_CD4_clones` | $n_4$ | +0.38 | -0.92–+1.76 | +0.25 | 1.41 | 0.81–2.18 | +0.45 |
| 163 | `n_CD8_clones` | $n_8$ | +0.06 | -1.26–+1.57 | +0.24 | 1.38 | 0.85–2.33 | +0.46 |
| 164 | `N_div_base` | $N_{\mathrm{base}}$ | +0.78 | -0.57–+2.32 | +0.18 | 1.40 | 0.84–2.20 | +0.53 |
| 165 | `N_div_costim` | $N_{\mathrm{costim}}$ | +0.79 | -0.49–+2.32 | +0.14 | 1.24 | 0.90–1.92 | +0.65 |
| 166 | `n_fib` | $n_{E,F}$ | +0.08 | -1.54–+1.98 | -0.00 | 1.36 | 0.74–2.20 | +0.47 |
| 167 | `n_IL1` | $n_1$ | +0.26 | -1.41–+2.01 | -0.23 | 1.36 | 0.76–2.22 | +0.30 |
| 168 | `N_IL2_CD4` | $N_{IL2,4}$ | -1.98 | -3.08–-0.97 | +0.58 | 1.26 | 0.80–1.91 | +0.62 |
| 169 | `N_IL2_CD8` | $N_{IL2,8}$ | +0.52 | -0.94–+2.01 | +0.14 | 1.01 | 0.65–1.47 | +0.63 |
| 170 | `n_PD1` | – | -0.01 | -1.59–+1.60 | +0.04 | 1.33 | 0.81–2.12 | +0.47 |
| 171 | `n_pore` | $n_{\mathrm{pore}}$ | -0.09 | -1.79–+1.27 | +0.06 | 1.43 | 0.94–2.41 | +0.55 |
| 172 | `n_stiff` | $n_E$ | +0.37 | -1.47–+1.91 | +0.02 | 1.40 | 0.80–2.22 | +0.43 |
| 173 | `n_Texh` | $n_{E,T}$ | +0.31 | -1.24–+2.09 | -0.03 | 1.41 | 0.78–2.57 | +0.32 |
| 174 | `NO_50_Teff` | $K_{NO}$ | -0.06 | -1.56–+1.52 | +0.06 | 1.35 | 0.78–2.33 | +0.33 |
| 175 | `p1_50` | – | -0.54 | -2.13–+1.04 | -0.06 | 1.24 | 0.79–2.19 | +0.42 |

Continued on next page

Table S4 (continued)

| # | Parameter | Equation symbol | Population center | | | Between-patient width | | |
|---|---|---|---|---|---|---|---|---|
| | | | Shift | 90% interval | Var. contr. | Factor | 90% interval | Var. contr. |
| 176 | `p1_II_50` | $K_{P_1}^{II}$ | +0.21 | -1.16–+1.80 | +0.11 | 1.29 | 0.86–2.29 | +0.44 |
| 177 | `p_T_kill_per_contact` | $p_{\text{kill}}$ | +0.09 | -1.49–+2.00 | -0.13 | 1.28 | 0.78–2.12 | +0.49 |
| 178 | `PD1_50` | – | -0.18 | -1.64–+1.42 | -0.13 | 1.46 | 0.88–2.23 | +0.47 |
| 179 | `phi_col_50_Kmax` | $\phi_{L,50}^{C}$ | -0.04 | -1.71–+1.37 | +0.06 | 1.32 | 0.80–2.56 | +0.38 |
| 180 | `phi_col_max` | $\phi_{L,\text{max}}$ | -0.77 | -2.26–+0.91 | -0.02 | 1.29 | 0.84–2.16 | +0.45 |
| 181 | `phi_col_ref` | $\phi_{\text{ref}}$ | +0.48 | -1.08–+1.85 | +0.18 | 1.28 | 0.73–2.04 | +0.49 |
| 182 | `phi_cross_50` | $\phi_{\text{cross},50}$ | +0.20 | -1.22–+1.54 | +0.23 | 1.31 | 0.80–2.19 | +0.42 |
| 183 | `q_CD8_P_in` | – | -0.20 | -1.69–+1.42 | -0.10 | 1.37 | 0.91–2.03 | +0.62 |
| 184 | `q_nCD8_LN_in` | – | +1.33 | -0.18–+2.78 | +0.04 | 1.42 | 0.91–2.26 | +0.51 |
| 185 | `q_nCD8_P_out` | – | -1.14 | -2.30–+0.16 | +0.43 | 1.85 | 1.09–2.74 | +0.61 |
| 186 | `Q_nCD8_thym` | – | -0.02 | -1.95–+1.59 | -0.06 | 1.32 | 0.74–2.11 | +0.46 |
| 187 | `q_Treg_P_in` | – | +0.05 | -1.44–+1.55 | +0.18 | 1.48 | 0.87–2.28 | +0.50 |
| 188 | `q_Treg_T_in` | $q_{4,T}$<br>$q_{R,T}$ | -0.05 | -1.76–+1.52 | -0.17 | 1.39 | 0.87–2.30 | +0.51 |
| 189 | `R50_Treg` | $K_{R,8}$ | -0.10 | -1.47–+1.51 | +0.11 | 1.35 | 0.74–2.27 | +0.38 |
| 190 | `r_PDL1_IFNg` | $r_{\gamma}$ | -0.01 | -1.59–+1.58 | +0.02 | 1.37 | 0.86–2.34 | +0.45 |
| 191 | `rho_CD8_max` | $\rho_{8,50}$ | +0.94 | -0.51–+2.43 | +0.14 | 1.40 | 0.83–2.49 | +0.36 |
| 192 | `rho_collagen` | $\rho_{L}$ | -0.68 | -2.12–+0.60 | +0.09 | 1.39 | 0.76–2.38 | +0.37 |
| 193 | `rho_Mac_max` | $\rho_{M,\text{max}}$ | -0.28 | -1.12–+0.52 | +0.71 | 1.43 | 0.67–2.28 | +0.31 |
| 194 | `rho_pex_max` | $\rho_{P,\text{max}}$ | -2.90 | -3.86–-1.42 | +0.36 | 1.44 | 0.85–2.29 | +0.39 |
| 195 | `rho_Th_max` | $\rho_{4,50}$ | -0.13 | -1.73–+1.44 | +0.05 | 1.35 | 0.80–2.15 | +0.45 |
| 196 | `rho_Thexh_max` | $\rho_{Z,\text{max}}$ | -0.21 | -1.91–+1.60 | -0.17 | 1.35 | 0.82–2.35 | +0.42 |
| 197 | `rho_Treg_max` | $\rho_{R,50}$ | -1.16 | -2.22–-0.28 | +0.60 | 1.34 | 0.91–1.88 | +0.64 |
| 198 | `TGFb_50_APC` | $K_{T}^{DC}$ | +0.16 | -1.24–+1.62 | +0.25 | 1.38 | 0.88–2.22 | +0.53 |
| 199 | `TGFb_50_CAF_act` | $K_{T,\text{CAF}}$ | -0.06 | -1.61–+1.54 | +0.02 | 1.37 | 0.78–2.27 | +0.36 |
| 200 | `TGFb_50_col_sec` | $K_{T,L}$ | +0.06 | -1.28–+1.58 | +0.20 | 1.37 | 0.84–2.50 | +0.40 |
| 201 | `TGFb_50_IL1R1` | $K_{T,1R}$ | -0.35 | -2.23–+1.43 | -0.01 | 1.34 | 0.84–2.20 | +0.37 |
| 202 | `TGFb_50_M2pol` | $K_{T,M2}$ | +0.02 | -1.28–+1.29 | +0.06 | 1.37 | 0.80–2.47 | +0.26 |
| 203 | `TGFb_50_Teff` | $K_{T,8}$ | -0.01 | -1.58–+1.40 | +0.10 | 1.34 | 0.87–2.45 | +0.39 |
| 204 | `TGFb_50_Th2Treg` | – | +0.04 | -1.64–+1.86 | -0.21 | 1.39 | 0.91–2.29 | +0.51 |
| 205 | `TGFb_50_Th_exh` | $K_{T,4}$ | -0.05 | -1.49–+1.39 | +0.08 | 1.34 | 0.89–2.64 | +0.43 |
| 206 | `TGFb_baseline` | $T_0$ | -0.15 | -1.75–+1.30 | +0.08 | 1.37 | 0.87–2.19 | +0.56 |
| 207 | `Th_50_div` | $K_{Th,\text{div}}$ | -0.29 | -1.87–+1.40 | +0.08 | 1.36 | 0.90–2.21 | +0.56 |
| 208 | `Th_50_help` | $K_{Th,\text{help}}$ | +0.33 | -1.54–+1.88 | -0.03 | 1.33 | 0.84–2.36 | +0.43 |
| 209 | `V_niche` | $V_2$ | +0.21 | -1.32–+1.79 | +0.08 | 1.37 | 0.96–2.04 | +0.62 |
| 210 | `v_T_search_volume` | $v_{\text{search}}$ | -0.28 | -2.15–+1.42 | -0.22 | 1.33 | 0.91–2.23 | +0.54 |
| 211 | `Ve_T` | $f_{\text{cell}}$ | -1.69 | -2.78–-0.68 | +0.60 | 1.12 | 0.87–1.55 | +0.83 |

Continued on next page

Table S4 (continued)

| # | Parameter | Equation symbol | Population center | | | Between-patient width | | |
|---|---|---|---|---|---|---|---|---|
| | | | Shift | 90% interval | Var. contr. | Factor | 90% interval | Var. contr. |
| 212 | `VEGF_50` | – | +0.18 | -1.74–+1.77 | -0.12 | 1.30 | 0.78–2.36 | +0.31 |
| 213 | `vol_apCAFcell` | $v_A$ | +0.04 | -1.54–+1.77 | -0.20 | 1.34 | 0.84–2.43 | +0.36 |
| 214 | `vol_iCAFcell` | $v_I$ | +0.07 | -1.59–+1.53 | +0.02 | 1.50 | 0.81–2.39 | +0.43 |
| 215 | `vol_myCAFcell` | $v_{M,F}$ | +0.66 | -1.07–+2.21 | -0.06 | 1.32 | 0.89–2.19 | +0.55 |
| 216 | `vol_qPSCcell` | $v_Q$ | +0.06 | -1.51–+1.63 | -0.08 | 1.43 | 0.83–2.37 | +0.37 |
| 217 | `w_IL2_help` | $w_{2,4}$ | +0.13 | -1.57–+1.62 | +0.07 | 1.41 | 0.88–2.31 | +0.54 |
| 218 | `y_Ag_per_cell` | $p_{1,C}$<br>$y_G$ | +0.06 | -1.45–+1.80 | +0.02 | 1.44 | 0.90–2.26 | +0.58 |

Table S5: Role-based prior widths for between-patient variability. Role counts cover 218 parameters; the 219th, initial tumor diameter, is separately asserted at $\omega_0 = 0.40$.

| Role | Count | $\omega_0$ | Interpretation |
| --- | ---: | ---: | --- |
| Patient trait | 15 | 0.70 | Clinically or histologically heterogeneous features expected to differ substantially among patients. |
| Lumped mechanism | 37 | 0.50 | Effective parameters that absorb unresolved spatial, cellular, or biochemical structure. |
| Default biological | 138 | 0.35 | Biological parameters for which no stronger claim about patient variability was supported. |
| Packing limit | 12 | 0.15 | Cell-size or geometric capacity constraints. |
| Material constant | 4 | 0.10 | Physical or product properties expected to vary little between patients. |
| Structural parameter | 12 | 0.05 | Numerical gates or response-shape parameters that do not represent an independently varying patient property. |

Table S6: Independent assessment against the digitized Sivakumar et al. Figure 6a cohort. Predictive entries are posterior medians with 90% posterior-predictive intervals. Total TAM is a sensitivity mapping for the three CD163 rows.

| Statistic | Observed | Model CD8/M2 | Total-TAM sensitivity |
|:---|---:|---:|---:|
| CD8 mean (cells/$mm^2$) | 258.6 | 270.8 (97.4–730.7) | – |
| CD8 SD (cells/$mm^2$) | 228.6 | 768.6 (226.8–2500.3) | – |
| CD8 median (cells/$mm^2$) | 188.3 | 52.1 (9.4–160.6) | – |
| CD163 Q1 (cells/$mm^2$) | 255.8 | 16.9 (9.4–28.8) | 34.6 (22.9–54.2) |
| CD163 median (cells/$mm^2$) | 399.0 | 40.6 (26.3–61.0) | 78.2 (54.0–108.8) |
| CD163 Q3 (cells/$mm^2$) | 588.7 | 88.7 (56.6–125.6) | 156.6 (110.5–218.0) |
| Log-density correlation | 0.496 | -0.031 (-0.150–0.161) | – |

Table S7: Sensitivity of paired CD8/Treg response categories to the practical-change threshold. Entries are posterior-median patient percentages with 90% posterior intervals.

| Contrast | Threshold | Unfavorable | Neutral | Favorable |
|:---|:---|---:|---:|---:|
| GVAX vs untreated | 10% | 8.1 (1.5–22.0) | 5.3 (1.6–12.9) | 86.0 (67.4–95.8) |
| GVAX vs untreated | 20% | 5.7 (1.2–18.8) | 11.4 (5.1–25.6) | 82.5 (56.5–93.2) |
| GVAX vs untreated | 50% | 2.4 (0.0–9.8) | 31.9 (14.7–58.9) | 64.7 (34.5–80.9) |
| Nivolumab vs GVAX | 10% | 0.7 (0.0–8.4) | 97.9 (82.8–100.0) | 0.9 (0.0–10.9) |
| Nivolumab vs GVAX | 20% | 0.0 (0.0–2.5) | 99.6 (93.6–100.0) | 0.0 (0.0–3.1) |
| Nivolumab vs GVAX | 50% | 0.0 (0.0–0.3) | 100.0 (98.7–100.0) | 0.0 (0.0–1.2) |

Table S8: Full-QSP day-21 treatment endpoint inventory. Entries are posterior medians (90% intervals) of the within-population patient median.

| Endpoint | Untreated | GVAX + Cy | + nivolumab |
| --- | --- | --- | --- |
| Tumor volume (mL) | 22.7 (16.9–32.1) | 23.7 (17.2–32.1) | 23.1 (17–31.6) |
| Tumor CD8 fraction (%) | 2.1 (0.3–8.0) | 4.1 (1.0–11.9) | 4.1 (1.0–12.0) |
| Tumor Treg fraction (%) | 1.1 (0.5–6.4) | 1.2 (0.5–5.8) | 1.2 (0.5–5.8) |
| Exhausted CD8 fraction (%) | 0.2 (0.1–1.0) | 0.2 (0.1–1.1) | 0.2 (0.1–0.9) |
| CD8/Treg balance | 1.3 (0.157–6.31) | 2.49 (0.43–10.1) | 2.47 (0.424–9.69) |
| Progenitor-exhausted fraction of CD8 (%) | 2.2 (0.4–4.7) | 1.5 (0.3–4.5) | 1.4 (0.3–3.7) |
| Terminally exhausted fraction of CD8 (%) | 20.4 (3.4–35.2) | 8.9 (1.8–17.2) | 8.6 (1.8–15.6) |
| M1/M2 ratio | 0.496 (0.294–0.957) | 0.595 (0.375–1.1) | 0.6 (0.375–1.12) |
| cDC density (cells/mL) | $5.84\,(2.85--11.2) \times 10^5$ | $5.86\,(2.82--11.1) \times 10^5$ | $5.85\,(2.77--11) \times 10^5$ |
| Mature cDC fraction (%) | 1.7 (0.7–3.0) | 1.9 (0.8–3.1) | 1.9 (0.8–3.3) |
| Collagen volume fraction (%) | 7.3 (3.2–19.5) | 6.9 (3.1–18.8) | 7.3 (3.2–18.7) |
| iCAF fraction of CAFs (%) | 29.0 (17.9–38.2) | 28.8 (18.0–38.1) | 28.7 (18.1–38.1) |

Table S9: Virtual-patient sample-size check for the full-QSP paired treatment analysis. Treatment contrasts and response-category fractions were recalculated using nested subsets of 125, 250, and 500 sampled patients per posterior population. Complete is the minimum number of common successful patients across reported endpoints and posterior populations. Contrast and response entries are posterior medians.

| Patients | Complete | $\Delta_G$ | $U_G$ | $N_G$ | $F_G$ | $\Delta_N$ | $U_N$ | $N_N$ | $F_N$ |
|---:|---:|---:|---:|---:|---:|---:|---:|---:|---:|
| 125 | 16 | 0.825 | 6.5% | 11.7% | 82.5% | 0.002 | 0.0% | 100.0% | 0.0% |
| 250 | 32 | 0.872 | 6.5% | 11.5% | 81.4% | 0.001 | 0.0% | 100.0% | 0.0% |
| 500 | 61 | 0.857 | 5.7% | 11.4% | 82.5% | 0.002 | 0.0% | 99.6% | 0.0% |

$U$, $N$, and $F$: unfavorable, neutral, and favorable patient fractions under the 20% threshold; subscripts identify the paired contrast.

Table S10: Paired live-cancer effects at days 21 and 90. Cy, low-dose cyclophosphamide. Positive values indicate fewer live cancer cells than in the matched control arm. Each entry summarizes patient-median percentage effects across 100 fitted posterior populations. The interval is the central 90% range of population medians, not a patient-response interval. The target was 250 selected patient slots per population, with numerically flagged patients excluded. Day-90 projections retain the single-course schedules and leave tumors in place without resection.

| Day | Paired comparison | Median reduction (%) | 90% range (%) |
|:---|:---|---:|---:|
| 21 | GVAX added to Cy | 0.38 | 0.040–2.25 |
| 21 | Nivolumab added to Cy+GVAX | 0.46 | 0.004–4.69 |
| 90 | GVAX added to Cy | 4.84 | 0.793–26.70 |
| 90 | Nivolumab added to Cy+GVAX | 4.82 | 0.054–30.62 |

Table S11: Nivolumab mechanism comparisons. Changes compare added nivolumab with Cy+GVAX in the same model setting. Negative values denote decreases. Entries summarize paired patient effects across 100 fitted populations at the 250-slot target. Average quantities use days 0–90, while cell counts are day-90 endpoints. The mechanism cohort requires complete, numerically passing results across its requested branches, so its reference cancer effect differs slightly from the treatment-only comparison. Holding killing inhibition uses the matched Cy+GVAX PD-1 inhibition in CD8-mediated killing. Holding space-dependent entry uses the matched Cy+GVAX available-space effect on entry into the progenitor-exhausted pool. Other processes remain dynamic.

| Quantity | Setting | Typical change (%) | Middle 90% (%) |
| --- | --- | ---: | ---: |
| Average functional CD8 count | Original | -0.17 | -6.67 to +4.60 |
| Average CD8 killing rate per live cancer cell | Original | +37.77 | +1.25 to +122.77 |
| Live cancer cells | Original | -4.75 | -30.68 to -0.05 |
| Live cancer cells | Killing inhibition held | -0.42 | -2.48 to -0.02 |
| Live cancer cells | Space-dependent entry held | -4.84 | -30.60 to -0.14 |
| Exhausted CD8 count | Original | -4.03 | -15.10 to -0.45 |
| Exhausted CD8 count | Space-dependent entry held | -9.67 | -30.06 to -0.36 |

Table S12: Stromal interventions at day 90. Entries summarize paired patient percentage changes across 100 fitted populations at the 250-slot target. Negative values denote decreases. Comparisons use Cy+GVAX and unchanged production unless the setting names another control. The added-GVAX rows compare Cy+GVAX with Cy alone within the same collagen setting. Holding growth restraint retains the collagen-dependent cancer-growth-capacity factor from the same patient's original trajectory in the same treatment arm. Other processes remain dynamic. The CD8 cancer-access factor describes access after entry into the tumor, not CD8 entry itself. Questions 2 and 3 each use their common passing patient cohort, so effects from separate questions should not be subtracted to calculate an interaction.

| Setting | Quantity | Typical change (%) | Middle 90% (%) |
| --- | --- | ---: | ---: |
| Collagen production halved | Tumor volume | -6.33 | -12.99 to -2.42 |
| Collagen production halved | Live cancer cells | -1.62 | -15.75 to +0.56 |
| Collagen production halved | CD8 cancer-access factor | +41.58 | +13.85 to +96.27 |
| Collagen halved, growth restraint held | Live cancer cells | -2.79 | -16.80 to -0.08 |
| Growth restraint held versus collagen halved | Live cancer cells | -0.71 | -2.08 to -0.22 |
| Added GVAX, original collagen | Live cancer cells | -4.87 | -27.61 to -0.79 |
| Added GVAX, collagen halved | Live cancer cells | -7.10 | -31.62 to -0.96 |
| CXCL12 production reduced 90% | Live cancer cells | -0.09 | -0.98 to -0.002 |
| Collagen and CXCL12 reduced | Live cancer cells | -2.64 | -19.05 to +0.42 |
| Combination versus collagen halved | Live cancer cells | -0.10 | -1.21 to -0.002 |

Table S13: Fibroblast-state and growth-support comparisons at day 90. All settings use Cy+GVAX. Entries summarize paired patient percentage effects across 100 fitted populations at the 250-slot target. Negative values denote decreases. The control is the original model unless another comparison is named. Shifting toward iCAFs doubles the myCAF-to-iCAF transition rate and halves the reverse rate; the myCAF-directed shift reverses those changes. Holding growth support uses the original trajectory of the additive CAF contribution to cancer-growth capacity, with other processes dynamic. The reported CAF growth-support component describes this contributor to capacity, not total capacity or the instantaneous cancer growth rate. The death-rate intervention is a separate perturbation, not a matched intervention strength.

| Setting | Quantity | Typical change (%) | Middle 90% (%) |
|---|---|---:|---:|
| Toward iCAFs | Live cancer cells | -2.26 | -11.34 to -0.12 |
| Toward iCAFs | CAF growth-support component | -16.78 | -49.79 to -1.42 |
| Toward iCAFs | Collagen mass | -16.35 | -43.20 to -4.45 |
| Toward iCAFs | CXCL12 concentration | +13.17 | +3.72 to +31.34 |
| Toward myCAFs | Live cancer cells | +0.89 | -0.30 to +4.90 |
| Toward myCAFs | CAF growth-support component | +7.00 | -3.29 to +26.04 |
| Toward myCAFs | Collagen mass | +8.16 | -0.17 to +24.07 |
| Toward myCAFs | CXCL12 concentration | -12.74 | -25.58 to -5.15 |
| Toward iCAFs, growth support held | Live cancer cells | -0.54 | -6.10 to +0.13 |
| Support held versus free iCAF shift | Live cancer cells | +0.59 | +0.02 to +3.88 |
| Activated-CAF death rates quadrupled | Live cancer cells | -1.84 | -16.71 to -0.14 |

Table S14: Macrophage recruitment and state interventions at day 90. Entries summarize paired patient percentage changes across 100 fitted populations at the 250-slot target. Negative values denote decreases. Each intervention is compared with the same patients under the same drug arm without that intervention. Reduced recruitment multiplies the macrophage recruitment coefficient by 0.1. The M1-directed shift multiplies the M2-to-M1 transition coefficient by four. These are separate mechanism perturbations, not equivalent intervention strengths. Both use the original diagnosis states and drug schedules. All cell counts are absolute model counts, not fractions. The measurements describe joint changes and do not separately isolate the contributions of direct macrophage killing, immune suppression and matrix turnover.

| Intervention and drug arm | Quantity | Typical change (%) | Middle 90% (%) |
|---|---|---:|---:|
| Reduced recruitment, Cy+GVAX | Live cancer cells | +2.43 | +0.29 to +8.24 |
| Reduced recruitment, Cy+GVAX | M1-like macrophages | -81.92 | -87.94 to -70.58 |
| Reduced recruitment, Cy+GVAX | M2-like macrophages | -79.73 | -86.25 to -65.31 |
| Reduced recruitment, Cy+GVAX | Collagen mass | +8.91 | +0.85 to +49.50 |
| Reduced recruitment, Cy alone | Live cancer cells | +1.44 | +0.03 to +5.57 |
| M1-directed shift, Cy+GVAX | Live cancer cells | -1.61 | -4.95 to -0.22 |
| M1-directed shift, Cy+GVAX | M1-like macrophages | +58.29 | +37.38 to +76.94 |
| M1-directed shift, Cy+GVAX | M2-like macrophages | -54.69 | -62.68 to -40.83 |
| M1-directed shift, Cy+GVAX | Collagen mass | +2.46 | -0.50 to +21.15 |
| M1-directed shift, Cy alone | Live cancer cells | -1.62 | -5.38 to -0.37 |

Table S15: Mechanism interventions and the added benefit of GVAX at day 90. Intervention effects compare the mechanism change with the original model under the same drug arm. Added-GVAX effects compare Cy+GVAX with Cy alone within the named mechanism setting. Negative values indicate fewer cancer cells. Each estimate summarizes paired patient percentage effects across 100 fitted populations at the 250-slot target. The interval describes the middle 90% of population-median added-GVAX effects. Each experiment uses its own common passing patient cohort, so original-model estimates can differ slightly. Cy alone includes cyclophosphamide and is not an untreated control. The columns show effects within each condition; subtracting their posterior medians does not give a median patient-level interaction.

| Setting | Intervention effect with Cy (%) | Intervention effect with Cy+GVAX (%) | Added-GVAX effect (%) | Middle 90% of added-GVAX effect (%) |
| --- | ---: | ---: | ---: | ---: |
| Collagen | | | | |
| No mechanism intervention | — | — | -4.87 | -27.61 to -0.79 |
| Collagen production halved | +0.12 | -1.62 | -7.10 | -31.62 to -0.96 |
| Collagen halved, growth restraint held | -0.57 | -2.79 | -7.02 | -31.17 to -0.95 |
| CXCL12 and collagen | | | | |
| No mechanism intervention | — | — | -4.87 | -27.61 to -0.79 |
| CXCL12 production reduced 90% | -0.01 | -0.09 | -4.96 | -28.31 to -0.82 |
| Collagen and CXCL12 reduced | -0.14 | -2.64 | -7.20 | -32.43 to -1.06 |
| Fibroblast state | | | | |
| No mechanism intervention | — | — | -4.87 | -27.61 to -0.79 |
| Toward iCAFs | -1.37 | -2.26 | -5.84 | -29.34 to -1.09 |
| Toward myCAFs | +0.49 | +0.89 | -4.30 | -27.16 to -0.76 |
| Activated-CAF death rates quadrupled | -1.34 | -1.84 | -5.58 | -29.25 to -0.92 |
| Macrophages | | | | |
| No mechanism intervention | — | — | -4.84 | -27.61 to -0.79 |
| Reduced recruitment | +1.44 | +2.43 | -4.35 | -24.67 to -0.59 |
| M1-directed shift | -1.62 | -1.61 | -4.79 | -28.37 to -0.83 |

### Data availability

No new primary human-participant data were generated in this study. The quantitative evidence used for parameterization and whole-model calibration was obtained from published studies. Machine-readable evidence records—including source identifiers and locations, extracted values, analysis cohorts, transformations, model mappings, and review annotations—are available in the `corpus/` directory of the `pdac-paper` repository. The complete evidence, submodel-prior, and posterior-learning inventories are reproduced here as Supplementary Tables S2–S4. Generated posterior summaries, full-QSP treatment numerical records, the record of full-QSP simulation inputs and settings, and the external-assessment statistics are distributed with the versioned manuscript source.

### Code availability

The PDAC QSP model and simulation code are available in `qspio-pdac`. The calibration dataset, prior construction, simulation preparation and output processing, manuscript sources, and figure and table generation code are available in `pdac-paper`. The submodel-fitting software is available in `qsp-submodel`, and the Bayes-VPop inference software is maintained in `bayes-vpop`, with methods-paper analyses in `bayes-vpop-paper`. The generated analysis record stores the source revisions and file checksums identifying the exact analysis inputs used for every reported posterior result.

Andressa Dias Costa, Sara A. Vayrynen, Akhil Chawla, Jinming Zhang, Juha P. Vayrynen, Mai Chan Lau, Hannah L. Williams, Chen Yuan, Vicente Morales-Oyarvide, Dalia Elganainy, Harshabad Singh, James M. Cleary, Kimberly Perez, Kimmie Ng, William Freed-Pastor, Joseph D. Mancias, Stephanie K. Dougan, Jiping Wang, Douglas A. Rubinson, Richard F. Dunne, Margaret M. Kozak, Lauren Brais, Emma Reilly, Thomas Clancy, David C. Linehan, Daniel T. Chang, Aram F. Hezel, Albert C. Koong, Andrew J. Aguirre, Brian M. Wolpin, and Jonathan A. Nowak. Neoadjuvant Chemotherapy Is Associated with Altered Immune Cell Infiltration and an Anti-Tumorigenic Microenvironment in Resected Pancreatic Cancer. *Clinical Cancer Research*, 28(23):5167–5179, 2022. doi: 10.1158/1078-0432.ccr-22-1125.

Joel Eliason. qsp-submodel: Submodel MCMC/NPE calibration for QSP models. Version 0.1.0, GitHub repository, 2026. URL https://github.com/popellab/qsp-submodel. Commit 7870dca9bdd97323a6ae60c94fc42b34b5d8a472.

Joel Eliason and Aleksander S. Popel. Bayes-VPop: Bayesian inference over virtual-patient populations from finite-cohort summary data. Manuscript in preparation, 2026a.

Joel Eliason and Aleksander S. Popel. Structured schemas for provenance-rich, LLM-assisted QSP model calibration. *CPT: Pharmacometrics & Systems Pharmacology*, 15(8):e70306, 2026b. doi: 10.1002/psp4.70306.

Ela Elyada, Mohan Bolisetty, Pasquale Laise, William F. Flynn, Elise T. Courtois, Richard A. Burkhart, Jonathan A. Teinor, Pascal Belleau, Giulia Biffi, Matthew S. Lucito, Santhosh Sivajothi, Todd D. Armstrong, Dannielle D. Engle, Kenneth H. Yu, Yuan Hao, Christopher L. Wolfgang, Youngkyu Park, Jonathan Preall, Elizabeth M. Jaffee, Andrea Califano, Paul Robson, and David A. Tuveson. Cross-species single-cell analysis of pancreatic ductal adenocarcinoma reveals antigen-presenting cancer-associated fibroblasts. *Cancer Discovery*, 9(8):1102–1123, 2019. doi: 10.1158/2159-8290.CD-19-0094.

Christine Feig, James O. Jones, Matthew Kraman, Richard J. B. Wells, Andrew Deonarine, Derek S. Chan, Claire M. Connell, Edward W. Roberts, Qi Zhao, Otavia L. Caballero, Sarah A. Teichmann, Tobias Janowitz, Duncan I. Jodrell, David A. Tuveson, and Douglas T. Fearon. Targeting CXCL12 from FAP-expressing carcinoma-associated fibroblasts synergizes with anti-PD-L1 immunotherapy in pancreatic cancer. *Proceedings of the National Academy of Sciences*, 110(50):20212–20217, 2013. doi: 10.1073/pnas.1320318110.

Stephen T. Ferris, Ray A. Ohara, Feiya Ou, Renee Wu, Xiao Huang, Sunkyung Kim, Jing Chen, Tian-Tian Liu, Robert D. Schreiber, Theresa L. Murphy, and Kenneth M. Murphy. cDC1 vaccines drive tumor rejection by direct presentation independently of host cDC1. *Cancer Immunology Research*, 10(8):920–931, 2022. doi: 10.1158/2326-6066.CIR-21-0865.

William A. Freed-Pastor, Laurens J. Lambert, Zackery A. Ely, Nimisha B. Pattada, Arjun Bhutkar, George Eng, Kim L. Mercer, Ana P. Garcia, Lin Lin, William M. Rideout, William L. Hwang, Jason M. Schenkel, Alex M. Jaeger, Roderick T. Bronson, Peter M.K. Westcott, Tyler D. Hether, Prajan Divakar, Jason W. Reeves, Vikram Deshpande, Toni Delorey, Devan Phillips, Omer H. Yilmaz, Aviv Regev, and Tyler Jacks. The CD155/TIGIT axis promotes and maintains immune evasion in neoantigen-expressing pancreatic cancer. *Cancer Cell*, 39(10):1342–1360.e14, 2021. doi: 10.1016/j.ccell.2021.07.007.

Sahar Ghassem-Zadeh, Matthias M. Gaida, Szilard Szanyi, Hans Acha-Orbea, Jean-Louis Frossard, Ulf Hinz, Thilo Hackert, Oliver Strobel, and Klaus Felix. Distinct pathophysiological cytokine profiles for discrimination between autoimmune pancreatitis, chronic pancreatitis, and pancreatic ductal adenocarcinoma. *Journal of Translational Medicine*, 15(1):126, 2017. doi: 10.1186/s12967-017-1227-3.

Bryn Golesworthy, Yifan Wang, Amanda Tanti, Alain Pacis, Joan Miguel Romero, Adeline Cuggia, Celine Domecq, Guillaume Bourdel, Robert E. Denroche, Gun Ho Jang, Robert C. Grant, Ayelet Borgida, Barbara T. Grunwald, Anna Dodd, Julie M. Wilson, Guillaume Bourque, Grainne M. OKane, Sandra E. Fischer, Chelsea Maedler Kron, Pierre-Olivier Fiset, Atilla Omeroglu, William D. Foulkes, Steven Gallinger, Marie-Christine Guiot, Zu-Hua Gao, and George Zogopoulos. Intra-Tumoral CD8+ T-Cell Infiltration and

PD-L1 Positivity in Homologous Recombination Deficient Pancreatic Ductal Adenocarcinoma. *Frontiers in Oncology*, 12:860767, 2022. doi: 10.3389/fonc.2022.860767.

Haitao Gu et al. CCL2 produced by pancreatic ductal adenocarcinoma is essential for the accumulation and activation of monocytic myeloid-derived suppressor cells. *Immunity, Inflammation and Disease*, 9(4): 1686–1695, 2021. doi: 10.1002/iid3.523.

Thatcher Heumann et al. A platform trial of neoadjuvant and adjuvant antitumor vaccination alone or in combination with PD-1 antagonist and CD137 agonist antibodies in patients with resectable pancreatic adenocarcinoma. *Nature Communications*, 14(1):3650, 2023. doi: 10.1038/s41467-023-39196-9.

Bo Huang, Zhang Lei, Jie Zhao, Wei Gong, Jinwen Liu, Zhenyong Chen, Yi Liu, Dong Li, Ye Yuan, Gui-Mei Zhang, and Zuo-Hua Feng. CCL2/CCR2 pathway mediates recruitment of myeloid suppressor cells to cancers. *Cancer Letters*, 252(1):86–92, 2007. doi: 10.1016/j.canlet.2006.12.012.

Cindy S. Jansen et al. An intra-tumoral niche maintains and differentiates stem-like CD8 T cells. *Nature*, 576(7787):465–470, 2019. doi: 10.1038/s41586-019-1836-5.

Kristina Jansen, Franziska Buscheck, Katharina Moeller, Martina Kluth, Claudia Hube-Magg, Niclas Christian Blessin, Daniel Perez, Jakob Izbicki, Michael Neipp, Hamid Mofid, Thies Daniels, Ulf Nahrstedt, Christoph Fraune, Frank Jacobsen, Christian Bernreuther, Patrick Lebok, Guido Sauter, Ria Uhlig, Waldemar Wilczak, Ronald Simon, Stefan Steurer, Eike Burandt, Andreas Marx, Till Krech, and Till Clauditz. DOG1 is commonly expressed in pancreatic adenocarcinoma but unrelated to cancer aggressiveness. *PeerJ*, 9: e11905, 2021. doi: 10.7717/peerj.11905.

Dorota E. Kuczek, Anne Mette H. Larsen, Marie-Louise Thorseth, Marco Carretta, Adrija Kalvisa, Majken S. Siersbæk, Ana M. C. Simões, Anne Roslind, Lars H. Engelholm, Elfriede Noessner, Marco Donia, Inge Marie Svane, Per Thor Straten, Lars Grøntved, and Daniel H. Madsen. Collagen density regulates the activity of tumor-infiltrating t cells. *Journal for ImmunoTherapy of Cancer*, 7(1):68, 2019. doi: 10.1186/s40425-019-0556-6.

Madeleine M. LaRue, Seth Parker, Joseph Puccini, Michael Cammer, Alec C. Kimmelman, and Dafna Bar-Sagi. Metabolic reprogramming of tumor-associated macrophages by collagen turnover promotes fibrosis in pancreatic cancer. *Proceedings of the National Academy of Sciences*, 119(16):e2119168119, 2022. doi: 10.1073/pnas.2119168119.

Keyu Li et al. Multi-omic analyses of changes in the tumor microenvironment of pancreatic adenocarcinoma following neoadjuvant treatment with anti-PD-1 therapy. *Cancer Cell*, 40(11):1374–1391.e7, 2022. doi: 10.1016/j.ccell.2022.10.001.

Shannon M. Liudahl, Courtney B. Betts, Shamilene Sivagnanam, Vicente Morales-Oyarvide, Annacarolina da Silva, Chen Yuan, Samuel Hwang, Alison Grossblatt-Wait, Kenna R. Leis, William Larson, Meghan B. Lavoie, Padraic Robinson, Andressa Dias Costa, Sara A. Vayrynen, Thomas E. Clancy, Douglas A. Rubinson, Jason Link, Dove Keith, Wesley Horton, Margaret A. Tempero, Robert H. Vonderheide, Elizabeth M. Jaffee, Brett Sheppard, Jeremy Goecks, Rosalie C. Sears, Byung S. Park, Motomi Mori, Jonathan A. Nowak, Brian M. Wolpin, and Lisa M. Coussens. Leukocyte Heterogeneity in Pancreatic Ductal Adenocarcinoma: Phenotypic and Spatial Features Associated with Clinical Outcome. *Cancer Discovery*, 11(8):2014–2031, 2021. doi: 10.1158/2159-8290.cd-20-0841.

Eric R. Lutz, Annie A. Wu, Elaine Bigelow, Rajni Sharma, Guanglan Mo, Kevin Soares, Sara Solt, Alvin Dorman, Anthony Wamwea, Allison Yager, Daniel Laheru, Christopher L. Wolfgang, Jiang Wang, Ralph H. Hruban, Robert A. Anders, Elizabeth M. Jaffee, and Lei Zheng. Immunotherapy converts nonimmunogenic pancreatic tumors into immunogenic foci of immune regulation. *Cancer Immunology Research*, 2(7):616–631, 2014. doi: 10.1158/2326-6066.CIR-14-0027.

Daniel H. Madsen, Daniel Leonard, Andrius Masedunskas, Amanda Moyer, Henrik J. Jürgensen, Diane E. Peters, Panomwat Amornphimoltham, Arul Selvaraj, Susan S. Yamada, David A. Brenner, Stefan Burgdorf,

Lars H. Engelholm, Niels Behrendt, Kenn Holmbeck, Roberto Weigert, and Thomas H. Bugge. M2-like macrophages are responsible for collagen degradation through a mannose receptor-mediated pathway. *Journal of Cell Biology*, 202(6):951–966, 2013. doi: 10.1083/jcb.201301081.

Julia M. Marchingo, Angus Kan, Rose M. Sutherland, Kevin R. Duffy, Cameron J. Wellard, Gabrielle T. Belz, Andrew M. Lew, Matthew R. Dowling, Susanne Heinzel, and Philip D. Hodgkin. T cell signaling: Antigen affinity, costimulation, and cytokine inputs sum linearly to amplify T cell expansion. *Science*, 346(6213):1123–1127, 2014. doi: 10.1126/science.1260044.

Brian C. Miller et al. Subsets of exhausted CD8+ T cells differentially mediate tumor control and respond to checkpoint blockade. *Nature Immunology*, 20(3):326–336, 2019. doi: 10.1038/s41590-019-0312-6.

Yurina Ogawa, Yohei Masugi, Tokiya Abe, Ken Yamazaki, Akihisa Ueno, Yoko Fujii-Nishimura, Shutaro Hori, Hiroshi Yagi, Yuta Abe, Minoru Kitago, and Michiie Sakamoto. Three Distinct Stroma Types in Human Pancreatic Cancer Identified by Image Analysis of Fibroblast Subpopulations and Collagen. *Clinical Cancer Research*, 27(1):107–119, 2021. doi: 10.1158/1078-0432.ccr-20-2298.

Daniel Öhlund, Abram Handly-Santana, Giulia Biffi, Ela Elyada, Ana S. Almeida, Mariano Ponz-Sarvise, Vincenzo Corbo, Tobiloba E. Oni, Stephen A. Hearn, Eun Jung Lee, Iok In Christine Chio, Chang-Il Hwang, Hervé Tiriac, Lindsey A. Baker, Dannielle D. Engle, Christine Feig, Anne Kultti, Mikala Egeblad, Douglas T. Fearon, Jonathan M. Crawford, Hans Clevers, Youngkyu Park, and David A. Tuveson. Distinct populations of inflammatory fibroblasts and myofibroblasts in pancreatic cancer. *Journal of Experimental Medicine*, 214(3):579–596, 2017. doi: 10.1084/jem.20162024.

Alon Oyler-Yaniv, Jasmine Oyler-Yaniv, Brendon M. Whitlock, Zizhen Liu, Ronald N. Germain, Morgan Huse, Grégoire Altan-Bonnet, and Oleg Krichevsky. A tunable diffusion-consumption mechanism of cytokine propagation enables plasticity in cell-to-cell communication in the immune system. *Immunity*, 46(4):609–620, 2017. doi: 10.1016/j.immuni.2017.03.011.

Da Pan, Xinyue Li, Xiao Qiao, and Qiqi Wang. Immunosuppressive tumor microenvironment in pancreatic cancer: mechanisms and therapeutic targets. *Frontiers in Immunology*, 16:1582305, 2025. doi: 10.3389/fimmu.2025.1582305.

Hayden Pearce, Wayne Croft, Samantha M. Nicol, Sandra Margielewska-Davies, Richard Powell, Richard Cornall, Simon J. Davis, Francesca Marcon, Matthew R. Pugh, Eanna Fennell, Sarah Powell-Brett, Brinder S. Mahon, Rachel M. Brown, Gary Middleton, Keith Roberts, and Paul Moss. Tissue-Resident Memory T Cells in Pancreatic Ductal Adenocarcinoma Coexpress PD-1 and TIGIT and Functional Inhibition Is Reversible by Dual Antibody Blockade. *Cancer Immunology Research*, 11(4):435–449, 2023. doi: 10.1158/2326-6066.cir-22-0121.

Ioana Plesca, Iva Benešová, Carolin Beer, Ulrich Sommer, Luise Müller, Rebekka Wehner, Max Heiduk, Daniela Aust, Gustavo Baretton, Michael P. Bachmann, Anja Feldmann, Jürgen Weitz, Lena Seifert, Adrian M. Seifert, and Marc Schmitz. Clinical significance of tumor-infiltrating conventional and plasmacytoid dendritic cells in pancreatic ductal adenocarcinoma. *Cancers*, 14(5):1216, 2022. doi: 10.3390/cancers14051216.

Paulo C. Rodriguez, Marc S. Ernstoff, Claudia Hernandez, Michael Atkins, Jovanny Zabaleta, Rosa Sierra, and Augusto C. Ochoa. Arginase I-producing myeloid-derived suppressor cells in renal cell carcinoma are a subpopulation of activated granulocytes. *Cancer Research*, 69(4):1553–1560, 2009. doi: 10.1158/0008-5472.CAN-08-1921.

Stephen P. Schoenberger, Rene E. M. Toes, Ellen I. H. van der Voort, Rienk Offringa, and Cornelis J. M. Melief. T-cell help for cytotoxic T lymphocytes is mediated by CD40–CD40L interactions. *Nature*, 393(6684):480–483, 1998. doi: 10.1038/31002.

Vinit Sharma, Naresh Sachdeva, Vikas Gupta, Ritambhra Nada, Justin Jacob, Daisy Sahni, and Anjali Aggarwal. IL-6 is associated with expansion of myeloid-derived suppressor cells and enhanced immunosuppression in pancreatic adenocarcinoma patients. *Scandinavian Journal of Immunology*, 94(6):e13107, 2021. doi: 10.1111/sji.13107.

Tao Shen, Liangjing Zhou, Hua Shen, Chengfei Shi, Shengnan Jia, Guo Ping Ding, and Liping Cao. Prognostic value of programmed cell death protein 1 expression on CD8+ T lymphocytes in pancreatic cancer. *Scientific Reports*, 7(1):7848, 2017. doi: 10.1038/s41598-017-08479-9.

Kendall C. Shibuya, Vikas K. Goel, Wei Xiong, Jonathan G. Sham, Seth M. Pollack, Allison M. Leahy, Samuel H. Whiting, Matthew M. Yeh, Cassian Yee, Stanley R. Riddell, and Venu G. Pillarisetty. Pancreatic Ductal Adenocarcinoma Contains an Effector and Regulatory Immune Cell Infiltrate that Is Altered by Multimodal Neoadjuvant Treatment. *PLoS ONE*, 9(5):e96565, 2014. doi: 10.1371/journal.pone.0096565.

Imran Siddiqui, Karin Schaeuble, Venkataswaraiah Chennupati, Silvia A. Fuertes Marraco, Sandra Calderon-Copete, Daniela Pais Ferreira, Santiago J. Carmona, Laura Scarpellino, David Gfeller, Sylvain Pradervand, Sanjiv A. Luther, Daniel E. Speiser, and Walter Held. Intratumoral Tcf1+PD-1+CD8+ T cells with stem-like properties promote tumor control in response to vaccination and checkpoint blockade immunotherapy. *Immunity*, 50(1):195–211.e10, 2019. doi: 10.1016/j.immuni.2018.12.021.

Marek Sierzega, Marzena Lenart, Magdalena Rutkowska, Marta Surman, Bozenna Mytar, Andrzej Matyja, Maciej Siedlar, and Jan Kulig. Preoperative Neutrophil-Lymphocyte and Lymphocyte-Monocyte Ratios Reflect Immune Cell Population Rearrangement in Resectable Pancreatic Cancer. *Annals of Surgical Oncology*, 24(3):808–815, 2016. doi: 10.1245/s10434-016-5634-0.

Amy Morck Thomas, Lynn M. Santarsiero, Eric R. Lutz, Todd D. Armstrong, Yi-Cheng Chen, Lan-Qing Huang, Daniel A. Laheru, Michael Goggins, Ralph H. Hruban, and Elizabeth M. Jaffee. Mesothelin-specific CD8+ T cell responses provide evidence of in vivo cross-priming by antigen-presenting cells in vaccinated pancreatic cancer patients. *Journal of Experimental Medicine*, 200(3):297–306, 2004. doi: 10.1084/jem.20031435.

Hanwen Wang, Chen Zhao, Cesar A. Santa-Maria, Leisha A. Emens, and Aleksander S. Popel. Dynamics of tumor-associated macrophages in a quantitative systems pharmacology model of immunotherapy in triple-negative breast cancer. *iScience*, 25(8):104702, 2022. doi: 10.1016/j.isci.2022.104702.

Stefanie K. Wculek, Francisco J. Cueto, Adriana M. Mujal, Ignacio Melero, Matthew F. Krummel, and David Sancho. Dendritic cells in cancer immunology and immunotherapy. *Nature Reviews Immunology*, 20(1):7–24, 2020. doi: 10.1038/s41577-019-0210-z.

Katarina Wolf, Mariska te Lindert, Marina Krause, Stephanie Alexander, Joost te Riet, Amanda L. Willis, Robert M. Hoffman, Carl G. Figdor, Stephen J. Weiss, and Peter Friedl. Physical limits of cell migration: Control by ECM space and nuclear deformation and tuning by proteolysis and traction force. *Journal of Cell Biology*, 201(7):1069–1084, 2013. doi: 10.1083/jcb.201210152.

Jian Xu, Youting Chen, Hong Chen, Zhipeng Hong, Zheng Shi, Shuangmu Zhuo, Xiaoqin Zhu, and Jianxin Chen. Identifying the neck margin status of ductal adenocarcinoma in the pancreatic head by multiphoton microscopy. *Scientific Reports*, 7(1):4586, 2017. doi: 10.1038/s41598-017-04771-w.

Shuming Zhang, Atul Deshpande, Babita K Verma, Hanwen Wang, Haoyang Mi, Long Yuan, Won Jin Ho, Elizabeth M Jaffee, Qingfeng Zhu, Robert A Anders, Mark Yarchoan, Luciane T Kagohara, Elana J Fertig, and Aleksander S Popel. Integration of Clinical Trial Spatial Multiomics Analysis and Virtual Clinical Trials Enables Immunotherapy Response Prediction and Biomarker Discovery. *Cancer Research*, 84(16):2734–2748, 2024. doi: 10.1158/0008-5472.can-24-0943.

Shuming Zhang, Hanwen Wang, Yeonju Cho, Heber L. Rocha, Wendy Wong, Mark Yarchoan, Elizabeth M. Jaffee, Won Jin Ho, Luciane T. Kagohara, Elana J. Fertig, Aleksander S. Popel, and Atul Deshpande. Quantitative calibration of a spatial QSP model identifies fibroblast impact on HCC immunotherapy. *Proceedings of the National Academy of Sciences*, 123(29):e2525799123, 2026. doi: 10.1073/pnas.2525799123.
